# PickyMate: Interactive & Iterative Curation of Cryo-Electron Tomography Template Matching Annotations Using Pretrained Model Embeddings

**DOI:** 10.64898/2026.12.01.770453

**Authors:** Ali Abosinnee, Gergely Bencsik, Jean-Yves Tinevez, Mohamad Harastani

## Abstract

Curating template-matching results in *in situ* cryo-electron tomography is slow and challenging because true particles are hidden among many false positives requiring expert review. PickyMate accelerates this process by iteratively re-ranking candidates from user labels. Ranking relies on pretrained-model embeddings and insights gained on one tomogram can be used on several. On EMPIAR-10988, PickyMate reduced human effort by 40%, found thousands more ribosomes, and twice more fatty-acid-synthase particles.

**Highlights:**

- PickyMate facilitates cryo-ET manual curation of template-matching picks
- User decisions re-rank candidates based on pretrained model embeddings
- Picks curated in one tomogram rank the candidates of every other tomogram
- Re-ranking saved about 40% of the simulated curation effort on EMPIAR-10988
- Curation found 4,695 ribosomes and 390 fatty acid synthases not annotated before

**Graphical abstract:** 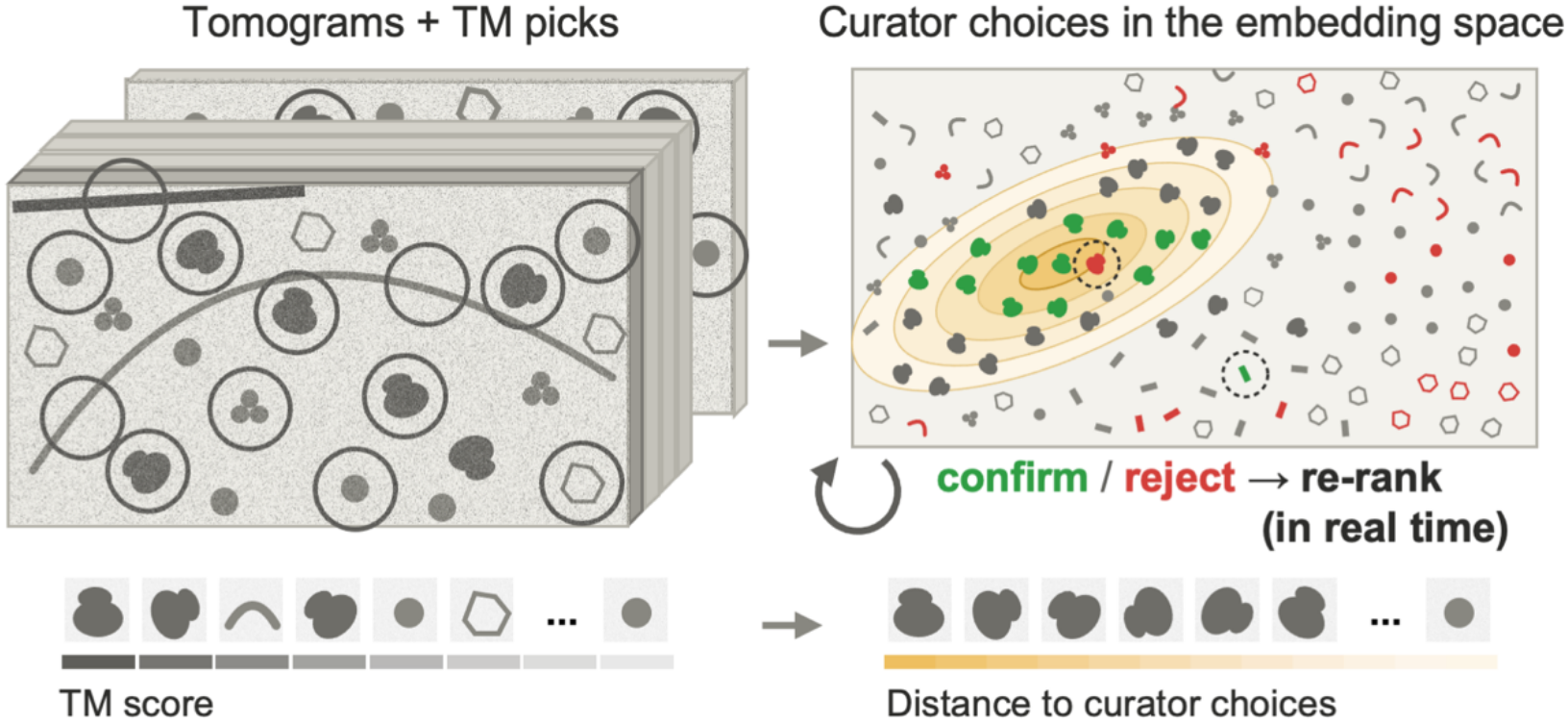

## Main

Cryo-electron tomography (cryo-ET) bridges cell biology and structural biology in a single experiment: tomograms image the crowded interior of cells at nanometer resolution [1], and subtomogram averaging (STA) resolves macromolecular complexes in situ, across their conformational and compositional heterogeneity [2–5]. Picking macromolecular particles within tomograms is the bottleneck of STA: it must be exhaustive, because more particles give better averages and finer classification, and accurate, because conclusions about structure, abundance, interactions and spatial organization are only as reliable as the picks [4,5].

Three-dimensional template matching (3D-TM) remains the entry point of most STA projects, served by mature engines [6–10], and requires only a template [11]. It is, however, unselective: at a permissive threshold, most true particles are present in the score-ranked candidate list [5,11], interspersed with many more false positives that downstream classification does not always separate [5,11,12]. The common remedy, a restrictive threshold, discards true particles with a low score and, because the matching scores favor some views and conformations [8], biases the retained set toward them [13,14]. Supervised models trained on these picks reproduce these biases [12– 14]. Recovering low-scoring particles therefore requires expert curation, a step so tedious that in practice it stops well before the 3D-TM candidate list is exhausted, leaving detected but low-scoring true particles behind.

Learned pickers [15,16] can be more accurate than 3D-TM once trained, but need annotated data, in practice curated 3D-TM picks [12]. Pretrained [17] and simulation-trained [14] pickers need less annotation but are limited to recurring particle species or require experience in simulating data. Self-supervised models [18–20] embed subvolumes into a metric space where copies of the same complex lie close together, but picking with them requires embedding entire tomograms, then isolating the target by reference distances or clustering [19,20]. None was proposed to assist the curation of 3D-TM picks that experts perform. Interactive machine-learning approaches are emerging that amplify sparse human input with rich features (embeddings) [21–23].

Here we introduce PickyMate, an interactive tool for curating picks from 3D-TM or any other detector (Fig. 1). Embeddings from a pretrained model are computed once, only at the positions of a deliberately permissive candidate list (Fig. 1a–c), at a fraction of the cost of embedding whole tomograms. The curator confirms and rejects candidates in a gallery, initially in 3D-TM score order, splitting the list into confirmed, rejected and unvisited (Fig. 1d). On demand, PickyMate re-ranks the three lists by the point-to-set distance (Mahalanobis, see Methods) from each candidate embedding to the confirmed set, optionally minus its distance to the rejected set (Extended Data Fig. 1). Upon re-ranking, similar candidates come together, allowing bulk acceptance or rejection in the unvisited list and the correction of mistakes in the other two. We show that TomoTwin [20] embeddings of 3D-TM candidates are coherent across tomograms (Supplementary Note 2) and exploit this so that decisions taken on one can inform the ranking in every other and the dataset can be curated collectively rather than *de novo* for each tomogram.

**Figure 1.**
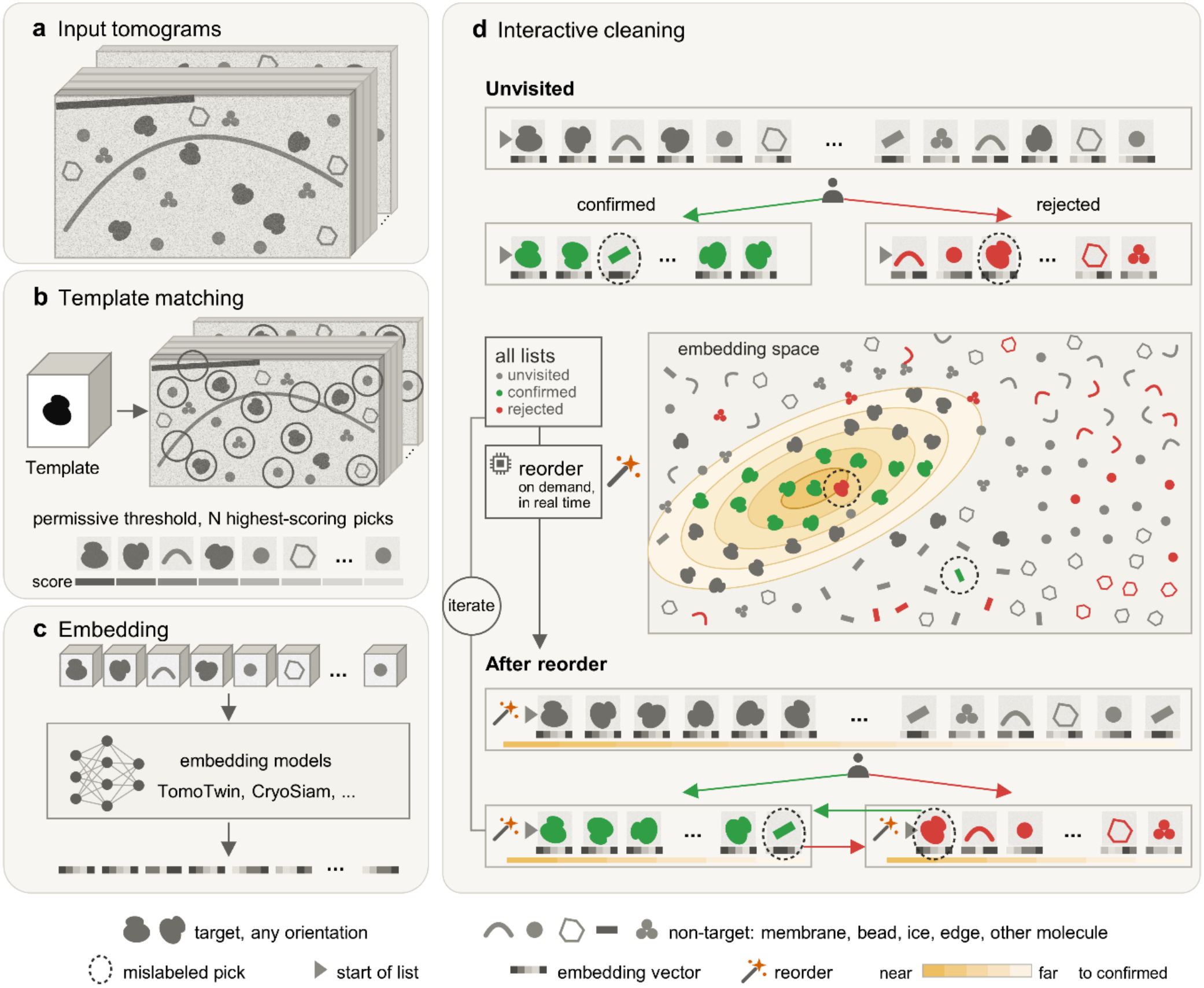
Curating template-matching picks with PickyMate. **a.** Schematic cryo-electron tomograms containing the target among non-target objects. **b**. 3D template matching with a permissive threshold returns the N highest-scoring candidates; true particles are interspersed with false positives. **c**. Each candidate subvolume is embedded once with a pretrained model (*e.g*., TomoTwin or CryoSiam). **d**. PickyMate iteration: The user confirms or rejects candidates. On demand, PickyMate reorders the unvisited list in real time by distance in embedding space to the confirmed list (inset: 2D projection). A large batch of true particles is then likely to be ranked first and can be confirmed in bulk. Conversely for true negatives being ranked last. The position of the true positive particles in the embedding space is refined at each iteration, and can be used later to rank other tomograms.

We benchmarked PickyMate on the ten defocus tomograms of EMPIAR-10988 [16], with the 25,901 deposited ribosome annotations as ground truth. A permissive 3D-TM run with GapStop [8] returned 104,650 ribosome candidates that contained 76% of these annotations, a high achievable recall, but at a low median average precision (AP) of 0.45 (Fig. 2a,b; Supplementary Note 1). TomoTwin served as embedding engine (Fig. 2c), and curation was simulated by an ideal curator who knows the deposited annotations (Extended Data Fig. 2; Supplementary Note 5). We first curated each tomogram on its own, as a curator must with the first tomogram of a dataset. One re-ranking after only fifty confirmed picks, of the ∼2,600 ribosomes a tomogram holds, raised the mean AP of the unvisited candidates by 22 points, from 0.56 to 0.78 (Fig. 2d), and repeated re-ranking that also used the rejected picks (relative distance) saved 39% of the simulated human effort needed to confirm 90% of the true picks (Fig. 2e). With a region-of-interest mask, when available, rejecting all candidates outside it in one action first raised these to 0.79 and 47%. After a single tomogram had been curated, the picks confirmed and rejected in it were enough to re-rank the candidates of the next tomogram. This single action raised the AP of the next tomogram by 22 points, from 0.55 to 0.78, and saved 42% of the effort of curating it; the gain held, and even grew slightly, as more curated tomograms were pooled (Fig. 2f-h). PickyMate also works with CryoSiam [24], a model under development whose embeddings are 32 times larger than TomoTwin’s: the ranking remained in real time, but the current model brought no advantage over TomoTwin on this dataset (Supplementary Notes 3 and 5). We then ran the full PickyMate pipeline (GapStop, TomoTwin and a human curator) on ribosomes and on fatty acid synthase (FAS), without consulting the deposited annotations. FAS is a scarce, low-contrast complex: the dataset holds only 366 deposited FAS annotations, 69% of which a permissive GapStop list recovered (Supplementary Note 1). We averaged the PickyMate picks and the deposited annotations under identical conditions (Fig. 2i; Supplementary Note 4). For both targets, the PickyMate picks reached a better resolution than the deposited annotations: 10.1 Å from 21,843 ribosome picks against 10.3 Å from the 25,901 annotations, and 23.2 Å from 617 FAS picks against 26.4 Å. The PickyMate picks absent from the deposited annotations, 4,695 ribosomes (18% of the number annotated) and 390 FAS particles (more than the number annotated), averaged to clear structures on their own (17.6 and 26.5 Å). Conversely, the deposited annotations that the pipeline missed averaged markedly worse than random subsets of the deposited annotations of the same size, which suggests that they are enriched in false positives and damaged particles. For FAS, the gain is owed mainly to GapStop, which retrieved most FAS particles where the engine of the original study had failed [16]. PickyMate made the curation of this list practicable and found a few more particles buried deep in it.

**Figure 2.**
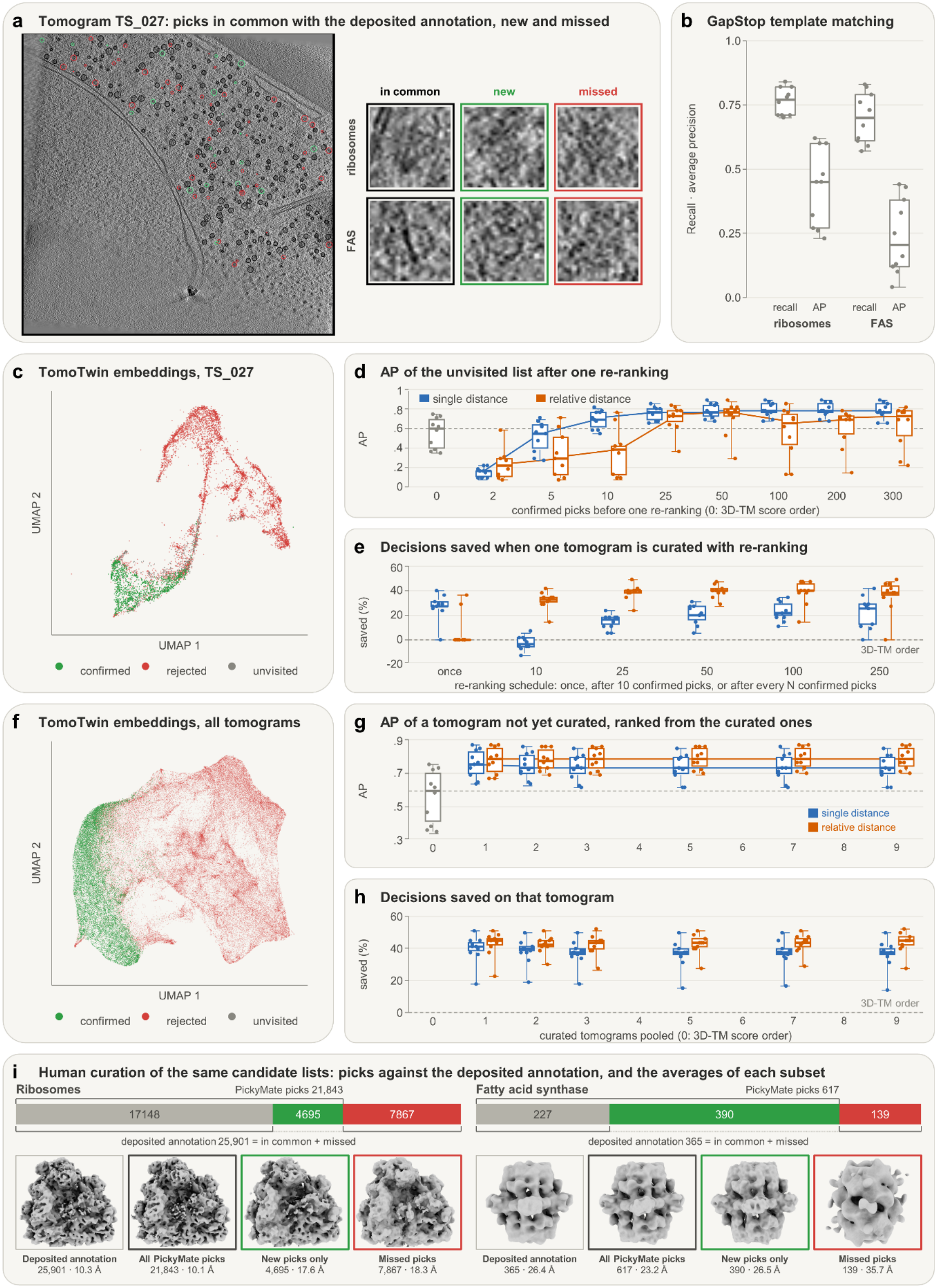
PickyMate accelerates the curation of template-matching candidates in single tomograms and across the whole dataset. **a.** Slice of tomogram TS_027 (EMPIAR-10988) with the GapStop ribosome and FAS candidates curated in PickyMate: in common with the deposited annotations (black), new (green, confirmed but not annotated) and missed (red, annotated but not confirmed); insets, one example of each for ribosomes and FAS. **b**. GapStop candidate lists of the ten tomograms: maximum achievable recall and average precision (AP) against the deposited annotations. **c**. TomoTwin embeddings of the TS_027 candidates (2D projection, UMAP), colored by the curator’s decisions in PickyMate. **d**. AP of the unvisited candidates after one re-ranking from N confirmed picks, by the distance to the confirmed picks (single) or the same minus the distance to the rejected picks (relative); 0, 3D-TM score order. **e**. Decisions saved when a tomogram is curated with re-ranking, once after 10 confirmed picks or after every N confirmed picks, counted until 90% of its true picks are confirmed (1,729 decisions in 3D-TM order). **f**. TomoTwin embeddings of the candidates of all ten tomograms in one projection, colored as in c. **g, h**. A tomogram not yet curated, ranked from the pooled picks of the tomograms already curated: AP of its list (g; 0, 3D-TM score order) and decisions saved on it (h). **i**. Picks of the ten tomograms against the deposited annotation, and the averages of each subset (particles, resolution at FSC 0.143). Boxes, quartiles; whiskers, range; points, tomograms; d–h, ribosomes; d, g, medians joined.

PickyMate thus makes curation practical with considerably less expert effort. Its limits are those of its components. First, the adequacy of the Mahalanobis distance relies on true particles being grouped in a single convex cluster in the embedding space. When this is not the case, other sorting strategies could be investigated, such as relying on a probability landscape learned from the confirmed and rejected lists. Second, PickyMate cannot recover particles that template matching missed, so it relies on sensitive 3D-TM. We showed that the current choice of components makes PickyMate both performant and broadly usable. Because it is agnostic, it will benefit from improvements in template matching and from emerging foundation models for cryo-ET [24,25].

## Methods

### Dataset

All experiments use the ten defocus (DEF) tomograms of EMPIAR-10988 [16] (TS_026, TS_027, TS_028, TS_029, TS_030, TS_034, TS_037, TS_041, TS_043 and TS_045), as deposited, reconstructed at bin 4 (13.48 Å per voxel), with the deposited annotations of 25,901 ribosomes and 366 FAS particles, which serve as ground truth, and the deposited cytosol masks. TS_026, deposited as 960 × 928 × 1000 voxels, was cropped to the 960 × 928 × 500 voxels around the lamella, like the other tomograms, and the Z coordinates of its annotations were shifted accordingly. The deposited cytosol masks are segmentations of the cytoplasm. They were not used for template matching. They were used for three purposes: to restrict candidate lists to the cytoplasm where stated, as in the DeePiCt study [16]; to restrict the embedding of whole tomograms with TomoTwin to the cytoplasm, in Supplementary Note 2; and, in the benchmark experiments, to simulate a curator who rejects all the candidates outside the cytoplasm in one action with the region tools of PickyMate.

### Template matching

3D-TM scores every position of a tomogram by its cross-correlation with the template, for every orientation of the template within a given angular sampling; the candidates are the local maxima of the resulting score map above a threshold, separated by at least a particle diameter. Template matching was run with GapStop v0.3 [8] through its wrapper in Scipion [26,27], with an angular sampling of 10° and the remaining parameters kept default. The ribosome template was EMD-43976, a single-particle reconstruction of the S. pombe 80S ribosome [28]; the FAS template was EMD-1623, the S. cerevisiae fatty acid synthase [29] used in the DeePiCt study [16]. Templates were resampled to 13.48 Å per voxel, and template masks were generated in RELION-5.0 [30] by low-pass filtering the template to 50 Å, binarizing at 0.02, extending by 3 voxels and adding a soft edge of 3 voxels. Peaks were extracted with a minimum separation equal to the particle diameter of 20 voxels (269.6 Å) and a percentile threshold of 99.5% for ribosomes (104,650 candidates, 3,081 to 16,737 per tomogram) and 99.9% for FAS, additionally restricted to the 10,000 highest-scoring peaks per tomogram (100,000 candidates). The raw lists contain 76.1% of the deposited ribosome annotations and 69.1% of the deposited FAS annotations. These fractions are the maximum achievable recall: no curation of a list can recover the particles that are absent from it. The benchmark of the raw lists and the differences from the template matching of the DeePiCt study are given in Supplementary Note 1.

### Embedding of the candidates

For PickyMate, embeddings were computed once, only at the candidate positions, from one subvolume centered on each candidate. For comparison, whole tomograms and their cytosol regions were also embedded with TomoTwin (Supplementary Note 2). TomoTwin [20] (GitHub commit fda41cf, pretrained model 09.2023) has no option to embed a list of positions. We therefore wrote tomotwin_embed_picks.py, distributed with PickyMate. The script uses the TomoTwin software as it is and only adds an option to read the positions to embed from a text file of coordinates. TomoTwin then embeds the subvolume centered on each candidate as it embeds any subvolume, into one 32-dimensional embedding. CryoSiam [24] (commit ece3d22, models cryosiam_v1.0) embeds coordinates directly, on the tomogram denoised with its own pretrained model. Its embedding function loads all the subvolumes at once and runs out of memory when tens of thousands of picks are submitted. The script cryosiam_embed_picks.py, also distributed with PickyMate, uses the CryoSiam software as it is and only presents the picks to it in batches (subvolumes of 32 × 32 × 32 voxels, 1,024-dimensional embeddings). On a workstation with two NVIDIA RTX 4090 GPUs, embedding the candidates of one tomogram took about 1 min per target with either model, plus 3 min of denoising for CryoSiam. Embedding a whole tomogram with TomoTwin at the recommended stride of 2 voxels took about 3 h (Supplementary Notes 2 and 3). For display, the embeddings of each tomogram were projected to two dimensions with the UMAP tools of TomoTwin and CryoSiam. The embeddings of all ten tomograms together were projected with a single UMAP fitted on the whole dataset using umap-learn [31] (Supplementary Notes 2 and 3).

### PickyMate

PickyMate is a standalone, open-source Python application, similar in design to e2spt_boxer.py in EMAN2 [32]. For each tomogram it loads the candidate list with its 3D-TM scores and the embeddings of the candidates from one or several models, between which the curator can switch during a session. Candidates are presented in a gallery in which the curator confirms or rejects them, singly or as a block of consecutive candidates, and region tools (Eraser and Select) act on all the candidates of an area of the tomogram in one action, for example to reject those outside the cytoplasm. Every decision moves a candidate between the unvisited, confirmed and rejected lists. On request, the three lists are re-ranked as described below, in the full embedding space or in its UMAP projection, which PickyMate also displays and in which clusters can be delineated by hand. The lists of curated tomograms can serve as references for a tomogram in which no decision has been taken yet.

### Ranking by point-to-set Mahalanobis distance

The input to PickyMate is a permissive, score-ranked candidate list produced by 3D-TM or any other detector, with one embedding *z*_*i*_ per candidate *i* computed once at the candidate position by a pretrained model (TomoTwin in this work; CryoSiam as a second model). Curation divides the list into a confirmed list *C*, a rejected list *R* and the unvisited remainder. On request, PickyMate ranks the candidates by their point-to-set Mahalanobis distance to the confirmed list,

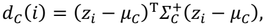

where *μ*_*C*_ and *Σ*_*C*_ are the mean and the sample covariance of the embeddings of the confirmed picks and 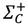 is the Moore–Penrose pseudoinverse, which allows *C* to be small relative to the embedding dimension. We call *d*_C_ the “single” distance. The “relative” distance additionally subtracts the same distance to the rejected list, *d*_rel_*(i) = d*_*C*_*(i)* – *d*_*R*_*(i)*, with *d*_*R*_ computed from *μ*_*R*_ and *Σ*_*R*_, so that a candidate ranks early when it resembles the confirmed picks and differs from the rejected ones. Both are squared distances; each needs at least two picks in every list it uses. All three lists are sorted by increasing distance, most particle-like candidates first: buried true particles and wrongly rejected ones rise toward the head of the unvisited and the rejected lists, and wrongly confirmed objects sink toward the end of the confirmed list. The ranking is recomputed at every request from the current lists; with hundreds of thousands of candidates and embeddings of 32 (TomoTwin) to 1,024 (CryoSiam) dimensions, it takes a fraction of a second on an ordinary computer. Because the embeddings are comparable across tomograms, the lists of already curated tomograms can serve as references for a tomogram in which no decision has been taken yet. The ranking can also be computed in the two-dimensional UMAP projection of the embeddings, which PickyMate displays. With TomoTwin, the UMAP projection is the more reliable space while fewer than about ten picks are confirmed and the full embeddings give the better order from then on; with CryoSiam, the two spaces do not separate (Supplementary Note 5).

### Matching criterion and evaluation metrics

A candidate is counted as a true pick when a deposited annotation lies within 10 voxels of it (135 Å, about the radius of a ribosome or of a FAS particle at this voxel size). Each deposited annotation can be matched to at most one candidate. This is the matching criterion of the DeePiCt study [16]. For a list read in rank order, from the highest-ranked candidate, let *T*_*k*_ be the number of true picks among the first *k* candidates and *N* the number of particles to be found, defined below. Precision and recall at depth *k* are *p*_*k*_ *= T*_*k*_*/k* and *r*_*k*_ *= T*_*k*_*/N*, and the average precision is

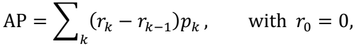

that is, the mean precision at the depths at which a true pick is found. The denominator *N* depends on the question asked. In Fig. 2b, the raw 3D-TM lists are benchmarked against the deposited annotations, and *N* is the number of deposited annotations in the tomogram. The recall of the full list is then the maximum achievable recall: the fraction of the deposited annotations that template matching retrieves at all, which no curation of the list can exceed. In the re-ranking experiments (Fig. 2d–h), the question is how well a list is ordered, and *N* is the number of true picks present in the list being ranked, so that the full list always reaches a recall of 1 and AP measures the order of the list alone. The 3D-TM score order of the same list is then the reference, and improvement is the percentage change of AP relative to it.

### Curation effort

Effort is counted in decisions of the curator. Walking through a list in rank order, every maximal run of consecutive candidates sharing the same label (true picks or false candidates) costs one decision, since such a run is confirmed or rejected in a single action, and a request for a new order costs one decision. A proposed order is kept when its first run contains at least two true picks. Otherwise, it is discarded, which costs one more decision, and the remaining candidates return to the 3D-TM order, as a curator can do in PickyMate. The decisions are counted to the first completed run that reaches 90% of the true picks of the list, and the saving of a strategy is the percentage reduction of this count relative to the walk over the 3D-TM order, averaged over tomograms. Supplementary Note 5 also reports the saving when the walk stops at 10, 25, 50, 75 or 100% of the true picks; over the complete lists, the saving at 90% lies at the conservative end of this range.

### Benchmark experiments

The curation was simulated with the tools distributed with PickyMate. The simulated curator knows the deposited annotations, confirms every true pick and rejects every false candidate, in the order in which the list presents them. The results therefore describe an ideal curator and are bounded by the accuracy of the deposited annotations, which Supplementary Note 4 shows to be imperfect: a particle absent from the deposited annotations counts as a false candidate, and an annotation that is not a particle counts as a true pick. All experiments use the ribosome lists and were run in the TomoTwin and in the CryoSiam embeddings, with the single and the relative distances defined above (Ranking by point-to-set Mahalanobis distance), on the complete lists (Fig. 2d–h) and on the lists restricted to the cytosol masks (Supplementary Note 5). In Experiment 1 (Extended Data Fig. 2a), the list of a tomogram, in 3D-TM order, is dealt alternately into a labeling half and an evaluation half, so that both cover the same range of scores. The labeling half is curated in 3D-TM score order, from the highest score, until *N* picks are confirmed (*N* = 2, 5, 10, 25, 50, 100, 200 and 300), the evaluation half is re-ranked once from these confirmed and rejected picks, and its AP is compared with its AP in 3D-TM order. In a third condition, the candidates of the labeling half that lie outside the cytosol mask are rejected in one action before the curation starts. This simulates a curator who first clears the region outside the cytoplasm with the region tools of PickyMate (Eraser and Select), which confirm or reject all the candidates of an area of the tomogram in one action. The candidates rejected in this way (668 to 4,908 per tomogram) form a large rejected list that the relative distance can exploit from the first re-ranking on, instead of only the few candidates rejected while examining the top of the list. In Experiment 2 (Extended Data Fig. 2b), the complete list is walked in rank order, from the highest-ranked to the lowest-ranked candidate, and the decisions are counted as above. Seven schedules are compared: no re-ranking, which is the baseline; a single re-ranking after ten confirmed picks; and repeated re-ranking after every 10, 25, 50, 100 or 250 confirmed picks. Each request is answered only from the picks decided earlier in the walk, and a proposed order is kept or discarded as described above. In Experiment 3 (Extended Data Fig. 2c), the complete list of a tomogram is ranked from the pooled confirmed and rejected picks of the one to nine tomograms curated before it, before and without any decision being taken on its own list, and scored by its AP and by the decisions of the walk of Experiment 2 without re-ranking. The accumulation order is arbitrary, so the experiment was repeated over five folds, each with a different random order, and the results were averaged over the folds within each target tomogram before averaging over the ten targets.

### Curation of the dataset in PickyMate

One of us curated the ribosome and FAS candidate lists in PickyMate, without consulting the deposited annotations. Both the TomoTwin and the CryoSiam embeddings were loaded, and the curator switched between them during the session. The curation was done in two passes. In the first pass, each tomogram was curated on its own, with re-ranking from its own decisions. In the second pass, the whole dataset was refined collectively, with the confirmed and rejected lists of all ten tomograms as references. Each pass took about 30 min per tomogram and per target, that is, about 2 h per tomogram for the two targets and the two passes. About 97% of the candidates were visited; the remaining 2–3%, the most ambiguous to confirm or reject, were left unvisited. The curation retained 21,843 ribosome picks and 617 FAS picks. Of the ribosome picks, 17,148 are in common with the deposited annotations and 4,695 are new; 7,867 of the 25,901 deposited ribosome annotations were missed. Of the FAS picks, 227 are in common with the deposited annotations and 390 are new; 139 of the 366 deposited FAS annotations were missed. A PickyMate pick is in common with a deposited annotation when it falls within 10 voxels of it, each annotation being matched at most once, as above; because a pick can fall within this radius of more than one annotation, the counts of common, new and missed particles are not exactly additive. All these subsets were validated by subtomogram averaging (Supplementary Note 4).

### Subtomogram averaging

Averaging followed the processing scheme of the DeePiCt study that published this dataset [16] with current tools, within Scipion [26], through the wrappers for RELION-5.0 [30] provided by its tomography extension ScipionTomo [27], with default parameters unless stated otherwise. Tilt series, tilt-series alignments and annotations were fetched from the deposition; the tomograms were used only for picking. The CTF was estimated on the tilt series with CTFFIND4 [33]. In a first step, the 25,901 deposited ribosome annotations were extracted from the tilt series without binning (3.37 Å per pixel; box of 256 pixels for CTF correction, cropped to 140 pixels; maximum dose 50 e^−^/Å^2^), averaged into a single class (3D classification with one class, 25 iterations) from EMD-43976 low-pass filtered to 60 Å, with a mask generated as for template matching and a circular particle mask of 350 Å, and auto-refined with the class average filtered to 30 Å as reference. Two rounds of Bayesian polishing then refined the global tilt-series alignments, and a final auto-refinement with the exported alignments reached 10.3 Å. The 365 deposited FAS annotations (one too close to the tomogram edge was discarded) were averaged with these alignments (box of 256 pixels cropped to 160; maximum dose 100 e^−^/Å^2^; EMD-1623 filtered to 60 Å as starting reference; D3 symmetry; particle mask of 400 Å; reference filtered to 40 Å), reaching 26.4 Å. In a second step, every subset of picks (all PickyMate picks; the new PickyMate picks absent from the deposited annotations; the deposited annotations missed by PickyMate; random subsets of the deposited annotations of the same sizes as the new and the missed sets) was extracted with the same alignments, CTF estimates, box sizes, dose limits, masks and symmetry, and refined with a single RELION auto-refinement job from the same step-1 reference, so that all subsets, including the deposited annotations themselves, are compared under identical conditions. Reported resolutions are gold-standard FSC values at the 0.143 criterion, computed without masking to maintain comparability with the published results [16] (Supplementary Note 4).

## Data availability

The tomograms, tilt series, deposited annotations and cytosol masks are available from EMPIAR-10988. The subtomogram averages have been deposited in the EMDB: for ribosomes, EMD-100263 (25,901 deposited annotations, 10.3 Å), EMD-100262 (21,843 PickyMate picks, 10.1 Å), EMD-100261 (4,695 new PickyMate picks, 17.6 Å), EMD-100260 (random subset of 4,695 deposited annotations, 15.5 Å), EMD-100259 (7,867 deposited annotations missed by PickyMate, 18.3 Å) and EMD-100258 (random subset of 7,867 deposited annotations, 14.0 Å); for FAS, EMD-100273 (365 deposited annotations, 26.4 Å), EMD-100272 (617 PickyMate picks, 23.2 Å), EMD-100271 (390 new PickyMate picks, 26.5 Å), EMD-100270 (139 deposited annotations missed by PickyMate, 35.7 Å) and EMD-100269 (random subset of 139 deposited annotations, 29.1 Å).

## Code availability

PickyMate, the embedding scripts *tomotwin_embed_picks.py* and *cryosiam_embed_picks.py* and documentation are available at https://github.com/Image-Analysis-Hub/PickyMate under the BSD 3-Clause License.

## Declaration of generative AI and AI-assisted technologies

During the preparation of this work, the authors used Claude to assist with programming tasks, writing assistance, and the layout of Figure 1 and the two extended figures. The authors reviewed and edited the content as needed and take full responsibility for the content of the publication.

## Acknowledgements

We thank Youssef Ghorbal of the HPC platform at Institut Pasteur for supporting the software work on the cluster; Frosina Stojanovska (Zuse Institute Berlin) for discussions on the use of CryoSiam; Eduard Baquero Salazar of the NanoImaging Core Facility (NCF) at Institut Pasteur for discussions on particle picking; and all members of the Image Analysis Hub (IAH) at Institut Pasteur for their support. This work was supported by Pasteur Institute and the Agence Nationale de la Recherche (ANR-24-INBS-0005 FBI BIOGEN).

## Author contributions

AA and MH proposed the collaborative project. AA, JYT and MH designed the method. AA and MH implemented the method. MH performed 3D-TM, computed the TomoTwin and CryoSiam embeddings and curated the annotations in PickyMate. AA, JYT and MH designed the benchmarking experiments. AA performed the benchmarking experiments under the supervision of MH. AA, JYT and MH interpreted the results. MH performed STA. JYT and GB handled project administration. JYT acquired funding. AA and MH wrote the first draft of the manuscript. All authors reviewed and approved the final version of the manuscript.

## Extended Data figures

**Extended Data Figure 1.**
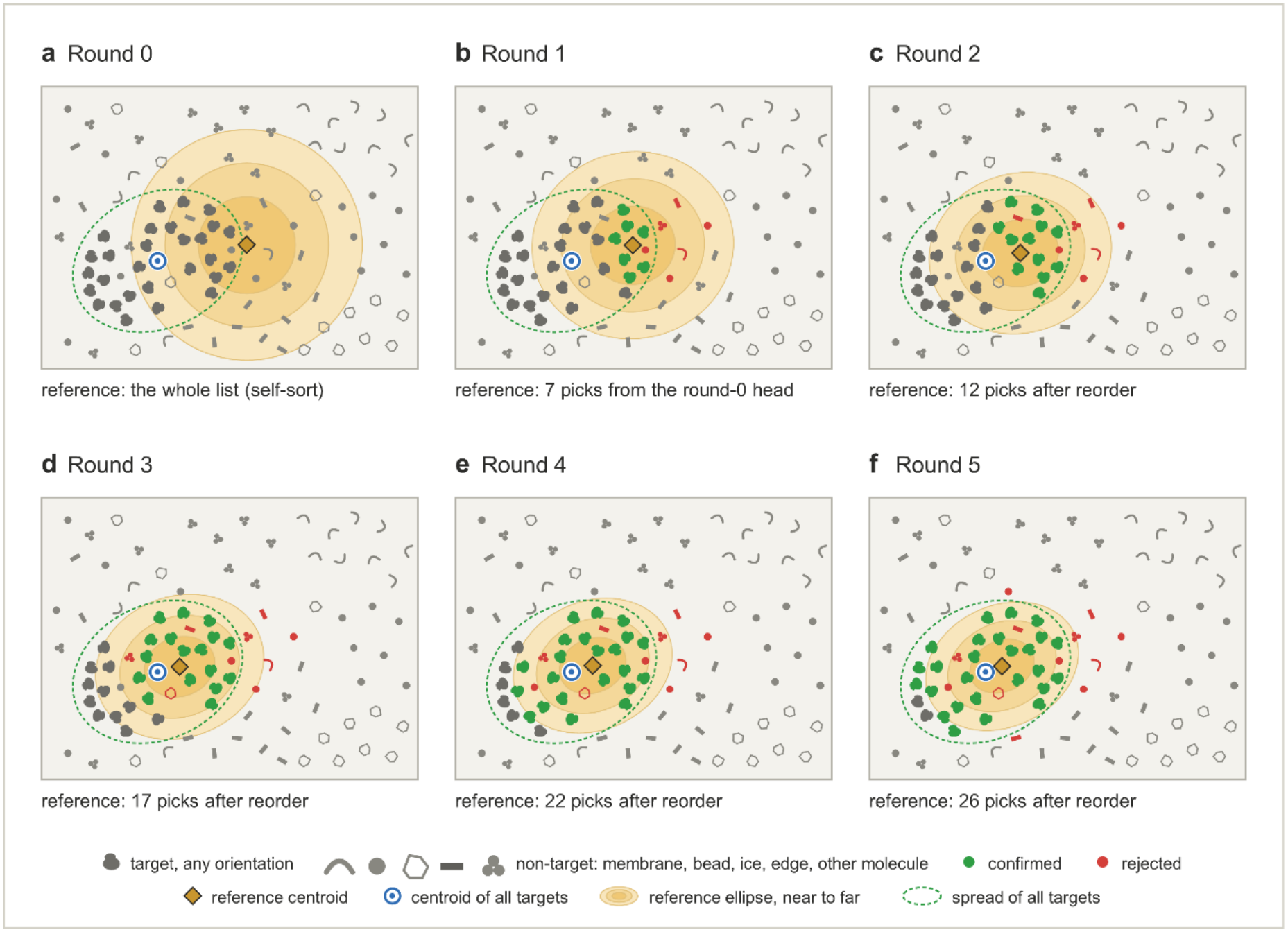
Embedding-guided reordering converges on the true particles over successive rounds of curation. Expanded view of the inset in Fig. 1d: schematic 2D projection of the embedding space of one candidate list. The candidates are the N highest-scoring picks of 3D template matching at a permissive threshold (Fig. 1b), so the target (ribosomes) and non-target objects overlap. The dotted green ellipse encloses all targets and the blue marker is their centroid; both are unknown to the method and drawn for reference only. In each round, the reference ellipse marks, from near to far, the distance used to rank the candidates and the diamond its centroid; candidates inside the near ring form the head of the reordered list. **a**, Round 0: before any decision, the whole list serves as the reference, so the head of the list mixes targets and non-targets. **b**, Round 1: the user confirms (green) or rejects (red) the candidates at the head of the round-0 list; the 7 confirmed picks become the reference. **c–f**, Rounds 2–5: in each round the user curates the head of the reordered list; the confirmed set grows to 12, 17, 22 and 26 picks, and the ellipse, estimated from their embeddings, shifts and narrows onto the target cluster, so that the remaining targets rise to the head of the unvisited list. Rejected picks can optionally be used to push away the candidates that resemble them.

**Extended Data Figure 2.**
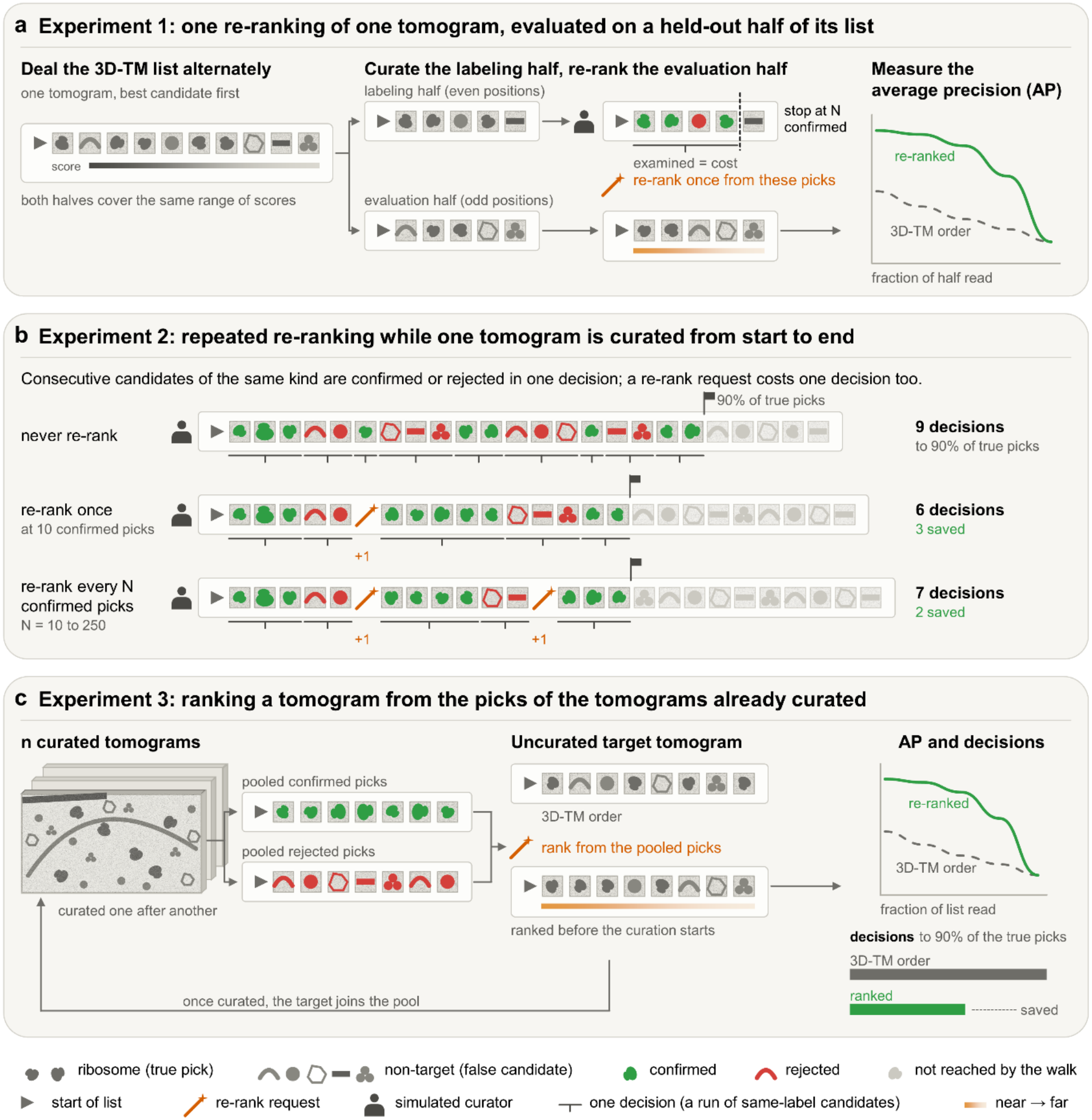
The three experiments that benchmark the embedding-guided ranking. All panels are schematic. Candidates are drawn as in Fig. 1: ribosomes are true picks, the other structures are false candidates. In all experiments the curator is simulated: it knows the deposited annotations, confirms every true pick and rejects every false candidate, in the order in which the list presents them. a, Experiment 1. The candidate list of one tomogram is split into two halves by alternating positions, so that both halves cover the same range of 3D-TM scores. The labeling half is curated in 3D-TM score order, from the highest score, until N picks are confirmed (N = 2 to 300). These confirmed and rejected picks re-rank the evaluation half once, and the average precision (AP) of the re-ranked half is compared with its AP in 3D-TM order. The picks used for re-ranking and the candidates used for scoring therefore never overlap. b, Experiment 2. The complete list of one tomogram is curated from start to end. Consecutive candidates of the same kind are confirmed or rejected together, in one decision. Asking for a re-ranking costs one decision. Decisions are counted until 90% of the true picks are confirmed. Several schedules are compared: no re-ranking, one early re-ranking, or repeated re-ranking after a fixed number of confirmed picks. The saving is measured against the curation without re-ranking. c, Experiment 3. The list of a tomogram that has not been curated yet is ranked from the pooled confirmed and rejected picks of the n tomograms curated before it (n = 1 to 9), before and without any decision being taken on that list. Its complete list is scored by AP and by the number of decisions needed to curate it, as in b. After its curation, the tomogram joins the pool.

## References

1. Nogales, E. & Mahamid, J. Bridging structural and cell biology with cryo-electron microscopy. Nature 628, 47–56 (2024). 10.1038/s41586-024-07198-2

2. Wan, W. & Briggs, J. A. G. Cryo-electron tomography and subtomogram averaging. Methods Enzymol. 579, 329–367 (2016). 10.1016/bs.mie.2016.04.014

3. Beck, M. & Baumeister, W. Cryo-electron tomography: can it reveal the molecular sociology of cells in atomic detail? Trends Cell Biol. 26, 825–837 (2016). 10.1016/j.tcb.2016.08.006

4. Kelley, R. et al. Toward community-driven visual proteomics with large-scale cryo-electron tomography of Chlamydomonas reinhardtii. Mol. Cell 86, 213–230.e7 (2026). 10.1016/j.molcel.2025.11.029

5. Dobbs, J. M. & Mahamid, J. Optimizing data quality and completeness in visual proteomics experiments. Preprint at bioRxiv (2026). 10.64898/2026.04.12.717927

6. Hrabe, T. et al. PyTom: a python-based toolbox for localization of macromolecules in cryo-electron tomograms and subtomogram analysis. J. Struct. Biol. 178, 177–188 (2012). 10.1016/j.jsb.2011.12.003

7. Chaillet, M. L. et al. pytom-match-pick: a tophat-transform constraint for automated classification in template matching. J. Struct. Biol. X 11, 100125 (2025). 10.1016/j.yjsbx.2025.100125

8. Cruz-León, S. et al. High-confidence 3D template matching for cryo-electron tomography. Nat. Commun. 15, 3992 (2024). 10.1038/s41467-024-47839-8

9. Wan, W., Khavnekar, S. & Wagner, J. STOPGAP: an open-source package for template matching, subtomogram alignment and classification. Acta Crystallogr. D 80, 336–349 (2024). 10.1107/S205979832400295X

10. Maurer, V. J., Siggel, M. & Kosinski, J. PyTME (Python Template Matching Engine): a fast, flexible, and multi-purpose template matching library for cryogenic electron microscopy data. SoftwareX 25, 101636 (2024). 10.1016/j.softx.2024.101636

11. Maurer, V. J., Siggel, M. & Kosinski, J. What shapes template-matching performance in cryogenic electron tomography in situ? Acta Crystallogr. D 80, 410–420 (2024). 10.1107/S2059798324004303

12. Peck, A. et al. Lessons learned from a Kaggle challenge for particle picking in cryo-electron tomography. Nat. Methods 23, 1908–1916 (2026). 10.1038/s41592-026-03198-4

13. Toader, B., Jamali, K., Bharat, T. A. M. & Scheres, S. H. W. The microscope is the mask: privileged views and labels from a cryo-ET forward model. Preprint at arXiv (2026). 10.48550/arXiv.2609.04325

14. Harastani, M., Patra, G., Kervrann, C. & Eltsov, M. Template Learning: deep learning with domain randomization for particle picking in cryo-electron tomography. Nat. Commun. 16, 8833 (2025). 10.1038/s41467-025-63895-0

15. Moebel, E. et al. Deep learning improves macromolecule identification in 3D cellular cryo-electron tomograms. Nat. Methods 18, 1386–1394 (2021). 10.1038/s41592-021-01275-4

16. de Teresa-Trueba, I. et al. Convolutional networks for supervised mining of molecular patterns within cellular context. Nat. Methods 20, 284–294 (2023). 10.1038/s41592-022-01746-2

17. So-Last, M. G. F., Burt, A., Hale, T. & Allegretti, M. Easymode: general pretrained networks for cellular cryo-ET enable flexible approaches to subtomogram averaging. Preprint at bioRxiv (2026). 10.64898/2026.05.19.726344

18. Zeng, X. et al. High-throughput cryo-ET structural pattern mining by unsupervised deep iterative subtomogram clustering. Proc. Natl Acad. Sci. USA 120, e2213149120 (2023). 10.1073/pnas.2213149120

19. Huang, Q., Zhou, Y. & Bartesaghi, A. MiLoPYP: self-supervised molecular pattern mining and particle localization in situ. Nat. Methods 21, 1863–1872 (2024). 10.1038/s41592-024-02403-6

20. Rice, G. et al. TomoTwin: generalized 3D localization of macromolecules in cryo-electron tomograms with structural data mining. Nat. Methods 20, 871–880 (2023). 10.1038/s41592-023-01878-z

21. Hinderling, L. et al. Convpaint — interactive pixel classification using pretrained neural networks. Cell Rep. Methods 6, 101335 (2026). 10.1016/j.crmeth.2026.101335

22. Isensee, F. et al. nnInteractive: redefining 3D promptable segmentation. Preprint at arXiv (2025). 10.48550/arXiv.2503.08373

23. Wiedemann, S., Fabian, Z., Soltanolkotabi, M. & Heckel, R. ProPicker: promptable segmentation for particle picking in cryogenic electron tomography. J. Struct. Biol. 218, 108298 (2026). 10.1016/j.jsb.2026.108298

24. Stojanovska, F. et al. CryoSiam: self-supervised representation learning for automated analysis of cryo-electron tomograms. Preprint at bioRxiv (2025). 10.1101/2025.11.11.687379

25. Jiang, R. et al. Towards foundation models for cryo-ET subtomogram analysis. Preprint at arXiv (2025). 10.48550/arXiv.2509.24311

## Methods-only references

26. de la Rosa-Trevín, J. M. et al. Scipion: a software framework toward integration, reproducibility and validation in 3D electron microscopy. J. Struct. Biol. 195, 93–99 (2016). 10.1016/j.jsb.2016.04.010

27. Jiménez de la Morena, J. et al. ScipionTomo: towards cryo-electron tomography software integration, reproducibility, and validation. J. Struct. Biol. 214, 107872 (2022). 10.1016/j.jsb.2022.107872

28. Gluc, M., Gemin, O., Purdy, M., Mattei, S. & Jomaa, A. Ribosomes hibernate on mitochondria during cellular stress. Nat. Commun. 15, 8751 (2024). 10.1038/s41467-024-52911-4

29. Gipson, P. et al. Direct structural insight into the substrate-shuttling mechanism of yeast fatty acid synthase by electron cryomicroscopy. Proc. Natl Acad. Sci. USA 107, 9164–9169 (2010). 10.1073/pnas.0913547107

30. Burt, A. et al. An image processing pipeline for electron cryo-tomography in RELION-5. FEBS Open Bio 14, 1788–1804 (2024). 10.1002/2211-5463.13873

31. McInnes, L., Healy, J. & Melville, J. UMAP: Uniform Manifold Approximation and Projection for dimension reduction. Preprint at arXiv (2018). 10.48550/arXiv.1802.03426

32. Tang, G. et al. EMAN2: an extensible image processing suite for electron microscopy. J. Struct. Biol. 157, 38–46 (2007). 10.1016/j.jsb.2006.05.009

33. Rohou, A. & Grigorieff, N. CTFFIND4: fast and accurate defocus estimation from electron micrographs. J. Struct. Biol. 192, 216–221 (2015). 10.1016/j.jsb.2015.08.008

