## Supplemental Information for "PickyMate: Interactive & Iterative Curation of Cryo-Electron Tomography Template Matching Annotations Using Pretrained Model Embeddings"

#### Overview of the Supplementary Notes

These Supplementary Notes document the experiments on the EMPIAR-10988 defocus (DEF) dataset that support the main text. The first four notes follow the order of the PickyMate workflow: generation of candidates by template matching, embedding of the candidates with a pretrained model and validation of the curated picks by subtomogram averaging; the fifth benchmarks PickyMate itself. Supplementary Note 1 describes how the template-matching candidates used in PickyMate were generated with GapStop for the two targets, ribosomes and fatty acid synthase (FAS), and benchmarks the raw template-matching output against the deposited ground truth. Supplementary Note 2 first shows how TomoTwin, the main pretrained model used by PickyMate, was adapted to embed only the template-matching candidates, and then compares how TomoTwin was originally proposed to be used, on whole tomograms, with how PickyMate uses it. The note reports the two observations on which PickyMate is built: restricted to the template-matching candidates, the embeddings form much better-defined regions for both targets, at a fraction of the cost of embedding whole tomograms, and they are largely coherent across tomograms, which is what allows a dataset to be curated collectively. Supplementary Note 3 repeats the candidate-embedding analysis with a second, independently developed model, CryoSiam, whose embeddings have 1,024 dimensions instead of 32, compares what the two models reveal about the same candidates, and discusses the use of PickyMate with embedding models other than TomoTwin, including the much larger embeddings expected from emerging foundation models. Supplementary Note 4 describes the subtomogram averaging used to evaluate the picks curated in PickyMate against the ground truth. Supplementary Note 5 benchmarks the embedding-guided ranking of PickyMate by simulating the curation, on the ribosome candidate lists and in both the TomoTwin and the CryoSiam embeddings. It quantifies two things: the gain in average precision that the re-ranking brings to the candidate lists and the curation effort it saves, counted in decisions of the curator. By the same two measures, it also shows the benefit of curating a dataset collectively, when the picks of the tomograms already curated rank the candidates of the next one.

All notes use the same data, which are described here once and only referred to below. The ten tomograms of the EMPIAR-10988 DEF dataset (TS_026, TS_027, TS_028, TS_029, TS_030, TS_034, TS_037, TS_041, TS_043 and TS_045), reconstructed at bin 4 (13.48 Å per voxel, for an original pixel size of 3.37 Å), the ground-truth annotations of ribosomes and FAS and the cytosol masks were fetched from the EMPIAR-10988 deposition (de Teresa-Trueba et al., 2023). The tomograms have a size of 960 × 928 × 500 voxels, except TS_026, which is deposited as 960 × 928 × 1000 voxels and contains a large empty volume; this tomogram and its cytosol mask were cropped to 960 × 928 × 500 voxels around the lamella, and the Z coordinates of its picks were shifted accordingly (by −250 voxels), so that all ten tomograms are treated identically. The ground truth comprises 25,901 ribosomes and 366 FAS particles, i.e. on average 2,590 ribosomes (838 to 5,305 per tomogram) and only 37 FAS particles (16 to 76 per tomogram) per tomogram. The cytosol masks are segmentations of the cytoplasm deposited with the dataset; they were not used for template matching or embedding, but, as in the original study, they serve to restrict the candidates to the cytoplasm when benchmarking against the ground truth.

Figures (Supplementary Figures 1–24) and tables (Supplementary Tables 1–11) are numbered continuously across the notes. A single reference list is given at the end.

#### Contents

- Overview of the Supplementary Notes ... 1
- Supplementary Note 1: 3D template matching with GapStop on the EMPIAR-10988 defocus dataset ... 5
  - 1.1 Overview ... 5
  - 1.2 Data and software ... 5
  - 1.3 Template matching of ribosomes ... 6
    - 1.3.1 Template, mask and search parameters ... 6
    - 1.3.2 Peak extraction ... 6
    - 1.3.3 Differences from the template matching of the DeePiCt study ... 7
    - 1.3.4 Agreement with the ground truth before curation ... 7
  - 1.4 Template matching of FAS ... 8
    - 1.4.1 Template, mask and search parameters ... 8
    - 1.4.2 Peak extraction ... 8
    - 1.4.3 Differences from the template matching of the original study ... 8
    - 1.4.4 Agreement with the ground truth before curation ... 9
  - 1.5 Benchmark of the raw GapStop output against the ground truth ... 10
    - 1.5.1 Benchmark design ... 10
    - 1.5.2 Ribosomes ... 10
    - 1.5.3 FAS ... 14
    - 1.5.4 Summary across tomograms ... 17
  - 1.6 Conclusion ... 18
- Supplementary Note 2: TomoTwin embeddings of whole tomograms and of template-matching candidates on the EMPIAR-10988 defocus dataset ... 20
  - 2.1 Overview ... 20
  - 2.2 Data and software ... 20
  - 2.3 Embedding whole tomograms ... 21
    - 2.3.1 Procedure ... 21
    - 2.3.2 Whole tomograms without the cytosol mask ... 21
    - 2.3.3 Whole tomograms with the cytosol mask ... 22

- 2.4 Embedding the template-matching candidates ... 25
  - 2.4.1 Procedure ... 25
  - 2.4.2 Projections per tomogram ... 25
  - 2.4.3 One projection for the whole dataset ... 29
- 2.5 Computational cost of the three approaches ... 31
- 2.6 Conclusion ... 32

Supplementary Note 3: CryoSiam embeddings of template-matching candidates on the EMPIAR-10988 defocus dataset ... 34

- 3.1 Overview ... 34
- 3.2 Data and software ... 34
- 3.3 Embedding the template-matching candidates ... 35
  - 3.3.1 Procedure ... 35
  - 3.3.2 Projections per tomogram ... 35
  - 3.3.3 One projection for the whole dataset ... 39
- 3.4 Conclusion ... 41

Supplementary Note 4: Subtomogram averaging of ribosomes and FAS from EMPIAR-10988 ... 42

- 4.1 Overview ... 42
- 4.2 Data and software ... 42
- 4.3 Step 1: Reproducing the deposited averages and refining the tilt-series alignments ... 42
  - 4.3.1 Ribosomes ... 44
  - 4.3.2 Fatty acid synthase (FAS) ... 44
- 4.4 Step 2: Subtomogram averaging the PickyMate picks against the ground truth ... 45
  - 4.4.1 Ribosomes ... 48
  - 4.4.2 Fatty acid synthase (FAS) ... 48
- 4.5 Summary ... 51

Supplementary Note 5: Benchmark of the embedding-guided ranking in PickyMate and of the curation effort it saves on the EMPIAR-10988 defocus dataset ... 52

- 5.1 Overview ... 52
- 5.2 Data and software ... 53
- 5.3 Experiment 1: how many confirmed picks one re-ranking needs to improve the list ... 55
  - 5.3.1 Design ... 55
  - 5.3.2 Ribosomes, TomoTwin embeddings ... 56
  - 5.3.3 Ribosomes, CryoSiam embeddings ... 64
- 5.4 Experiment 2: how often the list should be re-ranked during the curation ... 64
  - 5.4.1 Design ... 64

### Supplementary Note 1: 3D template matching with GapStop on the EMPIAR-10988 defocus dataset

#### 1.1 Overview

This note describes how the template-matching candidates that serve as the input of PickyMate were generated for the two targets of the EMPIAR-10988 defocus (DEF) dataset (de Teresa-Trueba et al., 2023), ribosomes and fatty acid synthase (FAS), and how the raw template-matching output compares with the deposited ground-truth annotations before any curation. Three-dimensional template matching was run with GapStop (Cruz-León et al., 2024) within Scipion. The candidate lists produced here (104,650 ribosome candidates and 100,000 FAS candidates) are those used in PickyMate; their curation and the subtomogram averaging of the resulting picks are described in the main text and in Supplementary Note 4. Section 1.2 lists the data and software, Sections 1.3 and 1.4 describe the template-matching parameters for ribosomes and FAS and compare them with the template matching performed in the original study, and Section 1.5 benchmarks the raw template-matching output against the ground truth (Supplementary Figures 1–5, Supplementary Tables 3–5).

#### 1.2 Data and software

The tomograms, the ground-truth annotations of ribosomes and FAS and the cytosol masks of the ten DEF tomograms of EMPIAR-10988 (de Teresa-Trueba et al., 2023) are described in the Overview of the Supplementary Notes. The cytosol masks were not used for template matching itself, but they serve to restrict the candidates to the cytoplasm when benchmarking against the ground truth (Section 1.5), and the number of candidates falling inside them is reported alongside the raw counts (Supplementary Tables 1 and 2). The ground truth comprises 25,901 ribosomes and 366 FAS particles, i.e. on average 2,590 ribosomes and only 37 FAS particles per tomogram.

The two targets pose opposite challenges. Ribosomes are, in general, easy to pick: they are large, dense and well contrasted, and template matching retrieves most of them. The difficulty lies in being exhaustive. They are extremely abundant and the cytoplasm of *S. pombe* is crowded. Thousands of ribosomes per tomogram, many of them touching each other, close to membranes or at the edges of the lamella, have to be picked, and the last fraction of particles is only recovered by descending far down a candidate list dominated by false positives. FAS, in contrast, is scarce, with only a few dozen particles per tomogram, and is a hollow, shell-like barrel of low density, whose contrast in the tomograms is much weaker than that of a ribosome; its template-matching scores are therefore not as well separated from those of the background, and picking it is difficult even for a trained eye. The difficulty of FAS is illustrated by the ground truth of the original study itself: in the ten Volta-phase-plate (VPP) tomograms of the same study, which have a higher contrast, 731 FAS particles were picked, twice the 366 of the DEF dataset, whereas the number of ribosomes is essentially the same in the two datasets (25,311 in VPP and 25,901 in DEF, i.e. even slightly more in DEF). The authors report that template matching failed to pick any FAS particle in the DEF tomograms, so that its initial picking had to be done manually (and was then followed by supervised deep learning), and that recovering more FAS particles was hampered by these difficulties (de Teresa-Trueba et al., 2023). The difference between the two parts of the same dataset (VPP and DEF) is thus unlikely to reflect a difference in the number of FAS present in the cells and more likely reflects how many could be found: if the DEF cells contain as many FAS as the VPP cells, roughly as many FAS particles were missed in the DEF ground truth as were picked. Anticipating Supplementary Note 4, the curation in PickyMate of the candidate lists generated here recovered 390 additional FAS particles, more than doubling the 366 of the ground truth and closing this gap.

Template matching was performed with GapStop v0.3 (Cruz-León et al., 2024) through its wrapper in Scipion (de la Rosa-Trevín et al., 2016) and its tomography extension ScipionTomo (Jiménez de la Morena et al., 2022). Templates were resampled to the voxel size of the tomograms with Xmipp (de la Rosa-Trevín et al., 2013; Strelak et al., 2021), and the template masks were generated with RELION-5.0 (Burt et al., 2024; Kimanius et al., 2024). Cross-correlation peaks were extracted from the GapStop score maps with the peak-extraction step of the ScipionTomo wrapper. The same tools were used for the subtomogram averaging described in Supplementary Note 4.

Throughout the manuscript, a template-matching candidate is counted as in common with the ground truth when it falls within a radius of 10 voxels of a ground-truth annotation, measured at the sampling of the deposited tomograms (13.48 Å per voxel); each ground-truth annotation can be matched at most once. This is the criterion used in the DeePiCt study (de Teresa-Trueba et al., 2023) and in our previous work on Template Learning (Harastani et al., 2025). Recall is the fraction of ground-truth annotations recovered, and precision is the fraction of candidates that match a ground-truth annotation (see Methods in the main text). Because the assignment is based on distance alone and each ground-truth annotation can be matched only once, the exact number of matches depends slightly on which candidates are present in the list being compared: when a candidate is removed (for example by the cytosol mask, or because it is rejected during curation), a neighboring candidate that was previously counted as a false positive may take its place as the match, and conversely a candidate that is closer to an annotation is retained as the match even if a higher-ranked candidate also falls within the radius. The counts of candidates in common with the ground truth reported in this note, which compare the raw candidate lists, may therefore differ by a few particles from the counts reported elsewhere in the manuscript for curated subsets of the same lists. These marginal differences do not change the overall picture.

#### 1.3 Template matching of ribosomes

##### *1.3.1 Template, mask and search parameters*

As template we used the EMDB entry EMD-43976 (https://www.ebi.ac.uk/emdb/EMD-43976), a 2.4 Å single-particle reconstruction of the translating *S. pombe* 80S ribosome (Gluc et al., 2024), i.e. a template of the same species as the dataset. The map was resampled with Xmipp to the voxel size of the deposited tomograms (13.48 Å). A template mask was generated in RELION by low-pass filtering the resampled template to 50 Å, binarizing it at a gray-level threshold of 0.02, extending (dilating) the binary mask by 3 voxels and adding a soft edge of a further 3 voxels. Template matching was then run with GapStop v0.3 inside Scipion with an angular sampling of 10° and the default parameters of the wrapper.

##### *1.3.2 Peak extraction*

Once template matching was finished, cross-correlation peaks were extracted from the score maps using a percentile threshold of 99.5%, with a minimum separation between peaks equal to a particle diameter of 20 voxels (20 × 13.48 Å = 269.6 Å), the value used in the DeePiCt study for this dataset (de Teresa-Trueba et al., 2023). This threshold produced 104,650 ribosome candidates over the ten tomograms, i.e. 10,465 candidates per tomogram on average, about four times the average number of ground-truth ribosomes per tomogram (Supplementary Table 1). The percentile of 99.5% follows the recommendation of the GapStop developers, who advise values between 99.5% and 99.9%: the lower end is more permissive and the upper end more restrictive, and the choice is left to the user. We chose the permissive end for ribosomes because the tomograms are rich in ribosomes, and the restrictive end for FAS (Section 1.4) because FAS particles are scarce.

**Supplementary Table 1.** GapStop template-matching candidates for ribosomes per tomogram of the EMPIAR-10988 DEF dataset (percentile threshold 99.5%, particle diameter 20 voxels): number of candidates, number of candidates inside the deposited cytosol mask, number of deposited ground-truth ribosomes, number of ground-truth ribosomes found by at least one candidate, and the corresponding recall.

| Tomogram | GapStop candidates | Inside cytosol mask | Ground-truth ribosomes | Ground truth found | Recall |
|---|---|---|---|---|---|
| TS_026 | 3,081 | 1,715 | 838 | 634 | 0.757 |
| TS_027 | 8,185 | 3,046 | 1,673 | 1,319 | 0.788 |
| TS_028 | 16,737 | 10,427 | 5,305 | 3,749 | 0.707 |
| TS_029 | 10,011 | 5,777 | 2,897 | 2,369 | 0.818 |
| TS_030 | 7,964 | 5,996 | 2,783 | 2,341 | 0.841 |
| TS_034 | 10,864 | 7,120 | 3,783 | 3,100 | 0.819 |
| TS_037 | 9,513 | 2,869 | 1,646 | 1,169 | 0.710 |
| TS_041 | 15,156 | 6,364 | 2,813 | 1,959 | 0.696 |
| TS_043 | 7,764 | 3,781 | 1,815 | 1,411 | 0.777 |
| TS_045 | 15,375 | 5,907 | 2,348 | 1,664 | 0.709 |
| **Total** | **104,650** | **53,002** | **25,901** | **19,715** | **Overall: 0.761** |

##### *1.3.3 Differences from the template matching of the DeePiCt study*

Our template matching differs from that performed in the DeePiCt study, which generated and deposited this dataset (de Teresa-Trueba et al., 2023), in three respects. First, we used GapStop v0.3 (Cruz-León et al., 2024), a more recent template-matching engine, whereas the original study used an earlier version of PyTom (Hrabe et al., 2012). Unlike current engines, that version does not apply per-tilt exposure weighting or local CTF correction during the search. It is worth mentioning that the current version of PyTom, pytom-match-pick (Chaillet et al., 2025), does apply these corrections and is in this respect essentially an alternative to GapStop. Second, we used a template specific to *S. pombe* ribosomes (EMD-43976; Gluc et al., 2024), whereas the original study used the *Saccharomyces cerevisiae* 80S ribosome average EMD-3228 obtained by subtomogram averaging (Bharat & Scheres, 2016). Neither GapStop nor this *S. pombe* template was available when the DeePiCt study was performed. Third, the original study considered only the first 3,000 template-matching peaks per tomogram (de Teresa-Trueba et al., 2023, supplementary data tables), whereas we extracted all peaks above the 99.5th percentile of the score map, which yields between 3,081 and 16,737 candidates per tomogram (Supplementary Table 1). Since the number of ground-truth ribosomes per tomogram ranges from 838 to 5,305, a fixed number of peaks per tomogram would be too restrictive for some tomograms and permissive for others, whereas a percentile threshold adapts to each tomogram; we also deliberately chose to be more permissive than the original study, since PickyMate is designed to facilitate the curation of long candidate lists.

##### *1.3.4 Agreement with the ground truth before curation*

Of the 25,901 deposited ground-truth ribosomes, 19,715 are found by at least one of the 104,650 candidates (Supplementary Table 1). Before any curation, the raw template-matching output therefore has an overall recall of 0.761 (19,715/25,901) and an overall precision of 0.188 (19,715/104,650); per tomogram, the recall ranges from 0.696 (TS_041) to 0.841 (TS_030). The remaining 6,186 ground-truth ribosomes are not retrieved by template matching at this threshold, which sets the maximum achievable recall of the whole pipeline from this candidate list (Section 1.5). Restricting the candidates to the deposited cytosol mask roughly halves the list (53,002 candidates) while leaving the recall almost unchanged (Supplementary Table 3), which roughly doubles the overall precision (to about 0.37).

#### 1.4 Template matching of FAS

##### *1.4.1 Template, mask and search parameters*

As template we used the EMDB entry EMD-1623 (https://www.ebi.ac.uk/emdb/EMD-1623), a single-particle reconstruction of the *S. cerevisiae* fatty acid synthase (Gipson et al., 2010), which is also the template used in the DeePiCt study, so that the two template-matching runs differ only in the engine used. We could not find a template of *S. pombe* FAS, and we did not want to use a template generated from this dataset itself, since the comparison would then not have been fair; our aim was to simulate a normal use of template matching, with a template taken from a public database. The map was resampled with Xmipp to 13.48 Å per voxel, and a template mask was generated in RELION with the same parameters as for the ribosomes (low-pass filter to 50 Å, binarization at a gray-level threshold of 0.02, extension by 3 voxels and a soft edge of 3 voxels). Template matching was run with GapStop v0.3 inside Scipion with an angular sampling of 10° and the default parameters of the wrapper, as for the ribosomes.

##### *1.4.2 Peak extraction*

Cross-correlation peaks were extracted from the score maps with a percentile threshold of 99.9% (the restrictive end of the developers' recommended range) and a minimum separation between peaks equal to the particle diameter of 20 voxels (269.6 Å), as for the ribosomes and consistent with the DeePiCt study (de Teresa-Trueba et al., 2023). Because the contrast of FAS in these tomograms is not high enough to produce well-defined peaks, this threshold alone would have extracted 195,418 candidates (Supplementary Table 2). We therefore additionally restricted the extraction to the 10,000 highest-scoring candidates per tomogram, which gives 100,000 FAS candidates over the ten tomograms (Supplementary Table 2). With an average of 37 ground-truth FAS particles per tomogram, keeping 10,000 candidates per tomogram is an extreme choice (about 270 candidates per ground-truth particle), far beyond the list length that a user would normally curate, and not the use for which PickyMate is intended. We made it deliberately, as a test with two questions: whether the low-scoring candidates of template matching, far below any usable score threshold, still contain genuine particles that can be recovered and used (Sections 1.4.4 and 1.5.3, Supplementary Note 4), and whether such low-scoring particles still fall within the clusters that the TomoTwin and CryoSiam embeddings form for the target, so that an embedding-guided curation can surface them (Supplementary Notes 2 and 3). Extending the list to all 195,418 candidates would only have made the test more extreme without changing its point.

##### *1.4.3 Differences from the template matching of the original study*

For FAS, the template is the same as in the DeePiCt study (EMD-1623), and the only methodological difference is the template-matching engine: GapStop v0.3 here, versus an earlier version of PyTom (Hrabe et al., 2012) in the original study. Unlike current engines, that version does not apply per-tilt exposure weighting or local CTF correction during the search. The original study reported that template matching failed to pick FAS (de Teresa-Trueba et al., 2023). We show below that, with the permissive extraction described above, template matching recovers most of the deposited FAS annotations, together with a large number of additional candidates, among which there are enough true particles to double the number of ground-truth particles; Supplementary Note 4 shows that the additional particles accepted from this list by the curator, thanks to the PickyMate pipeline, improve the FAS average significantly. The recall of the raw candidate list (0.691, Section 1.4.4) may appear modest, but it should be read in the light of the quality of the ground truth itself: as shown in Supplementary Note 4, the ground-truth FAS particles that are absent from the candidate list average to a markedly worse resolution than a random subset of the ground truth of the same size, indicating that they are enriched in false positives and damaged particles. A substantial part of the ground truth that template matching does not retrieve is thus of little use for averaging, and the recall of the candidate list with respect to well-preserved particles is higher than the raw figure suggests.

**Supplementary Table 2.** GapStop template-matching candidates for FAS per tomogram of the EMPIAR-10988 DEF dataset: number of peaks above the 99.9th percentile alone (all peaks), number kept after restricting the extraction to the 10,000 highest-scoring candidates per tomogram, number of kept candidates inside the deposited cytosol mask, number of deposited ground-truth FAS particles, number of ground-truth particles found by at least one kept candidate, and the corresponding recall.

| Tomogram | All peaks (99.9th pct.) | Kept (top 10,000) | Kept, inside cytosol mask | Ground-truth FAS | Ground truth found | Recall |
| --- | --- | --- | --- | --- | --- | --- |
| TS_026 | 17,415 | 10,000 | 1,527 | 16 | 10 | 0.625 |
| TS_027 | 18,723 | 10,000 | 2,090 | 56 | 33 | 0.589 |
| TS_028 | 22,968 | 10,000 | 4,819 | 76 | 43 | 0.566 |
| TS_029 | 18,551 | 10,000 | 3,808 | 42 | 33 | 0.786 |
| TS_030 | 16,817 | 10,000 | 4,529 | 64 | 53 | 0.828 |
| TS_034 | 19,468 | 10,000 | 4,648 | 37 | 28 | 0.757 |
| TS_037 | 19,457 | 10,000 | 1,825 | 22 | 16 | 0.727 |
| TS_041 | 22,410 | 10,000 | 3,242 | 18 | 12 | 0.667 |
| TS_043 | 18,556 | 10,000 | 2,759 | 17 | 14 | 0.824 |
| TS_045 | 21,053 | 10,000 | 3,118 | 18 | 11 | 0.611 |
| **Total** | **195,418** | **100,000** | **32,365** | **366** | **253** | **Overall: 0.691** |

##### *1.4.4 Agreement with the ground truth before curation*

Of the 366 deposited ground-truth FAS particles, 253 are found by at least one of the 100,000 candidates (Supplementary Table 2). Before any curation, the raw template-matching output therefore has an overall recall of 0.691 (253/366) and an overall precision of 0.0025 (253/100,000); per tomogram, the recall ranges from 0.566 (TS_028) to 0.828 (TS_030). Only 32,365 of the kept candidates fall inside the deposited cytosol mask, which again lowers the number of candidates by about two thirds without materially changing the recall (Supplementary Table 4). The task of the curation is thus to recover a few hundred particles from a list of 100,000 candidates. This is a far harsher regime than the one for which PickyMate is designed and which the ribosomes illustrate (about four candidates per ground-truth particle, Section 1.3.4); it is the test described in Section 1.4.2, of whether particles with scores this low can still be recovered, and whether their embeddings still fall within the same clusters as those of the high-scoring particles.

#### 1.5 Benchmark of the raw GapStop output against the ground truth

##### *1.5.1 Benchmark design*

For each tomogram, the candidates were ranked by their template-matching score, best (highest-scoring) first, and precision and recall were computed as a function of the fraction of the ranked list that is kept, from the single best candidate to the full list. From these curves we report three quantities per tomogram: (i) the average precision (AP), i.e. the area under the precision–recall curve, which summarizes the quality of the ranking; (ii) the best F1 score, i.e. the maximum over all thresholds of the harmonic mean of precision and recall, which is the best operating point that a threshold on the score alone can reach; and (iii) the maximum achievable recall, i.e. the recall when the full list is kept, which is the fraction of the ground truth that template matching retrieves at all and therefore bounds the recall of any curation of this list.

Each benchmark was computed twice: once on all candidates and once after removing the candidates that fall outside the cytosol mask deposited with the dataset. The cytosol mask removes the false positives located outside the region of interest, the cytoplasm. Such a mask is usually not available when particle picking starts: in the general case users begin from their tomograms and pick directly, without first generating segmentation masks. Since the DeePiCt study (de Teresa-Trueba et al., 2023) benchmarked the methods using this mask, we nevertheless report both variants for template matching here. The mask is, however, not perfectly accurate at its boundaries and removes about 0.5% of the ground-truth annotations when applied. Together with the distance-based, one-to-one matching described in Section 1.2, this is why the maximum achievable recall with the mask is sometimes slightly lower and sometimes slightly higher than without it (Supplementary Tables 3–5 and Supplementary Figure 5): removing a ground-truth annotation at the boundary changes the denominator of the recall, and removing candidates can change which candidate is assigned to a given annotation. These differences are of the order of 0.01 and do not change the overall picture.

##### *1.5.2 Ribosomes*

The precision and recall curves of the ten tomograms are shown in Supplementary Figure 1 and the corresponding F1 curves in Supplementary Figure 2; the per-tomogram values are listed in Supplementary Table 3. The maximum achievable recall ranges from 0.70 (TS_041) to 0.84 (TS_030), with a median of 0.77. The cytosol mask leaves the maximum achievable recall essentially unchanged (median 0.76), since it removes false positives rather than ground-truth particles (apart from the roughly 0.5% of annotations at the mask boundaries, Section 1.5.1), while it raises the precision at every threshold: when the full list is kept, precision lies between 0.11 and 0.29 without the mask and between 0.28 and 0.43 with it. The average precision rises accordingly, from a median of 0.45 (range 0.23–0.62) without the mask to 0.54 (range 0.40–0.68) with it. The best F1 score lies between 0.34 (TS_037) and 0.66 (TS_034), median 0.53, without the mask, and between 0.49 (TS_045) and 0.70 (TS_034), median 0.59, with it; at this operating point, precision and recall are both close to 0.5–0.6 (Supplementary Table 5). Without the mask the best F1 is reached after keeping the first 15–34% of the ranked list (median 24%); with the mask, the optimum shifts to the first 40–58% of the list (median 47%), because the mask removes a large fraction of the false positives and a larger part of the list can be kept before precision collapses. In all tomograms the recall still increases beyond the best-F1 point (recall at best F1: median 0.51 without and 0.58 with the mask, versus a maximum achievable recall of 0.77), i.e. a sizeable fraction of the true ribosomes lies below the score threshold that maximizes F1 and can only be recovered by curating further down the list.

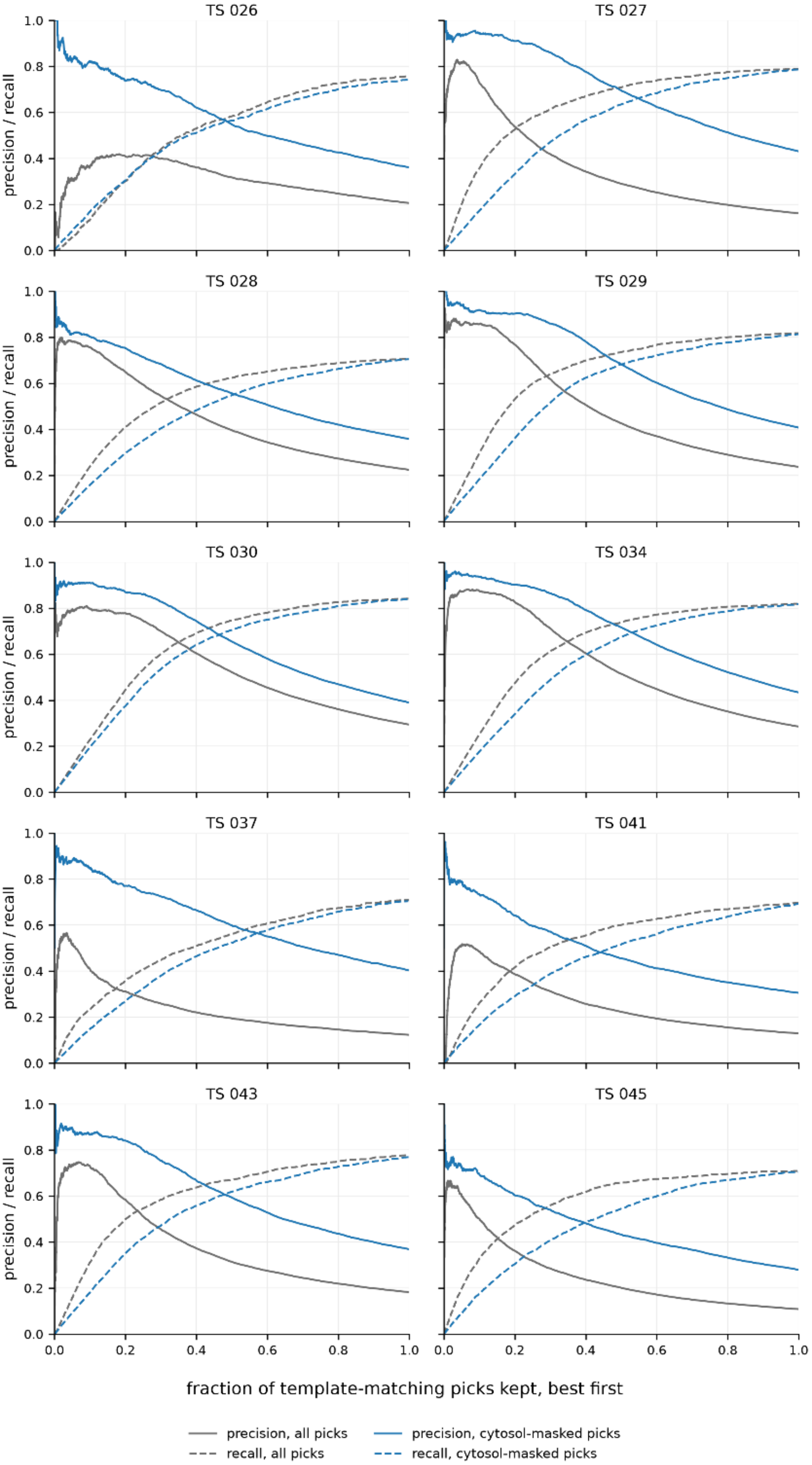

**Supplementary Figure 1.** Precision and recall of GapStop template matching for ribosomes in the ten DEF tomograms of EMPIAR-10988, as a function of the fraction of the score-ranked candidate list that is kept (best first). Solid lines: precision; dashed lines: recall. Gray: all candidates; blue: candidates inside the deposited cytosol mask. The recall reached at the right end of each curve, when the whole candidate list is kept, is the maximum achievable recall reported in Supplementary Table 3.

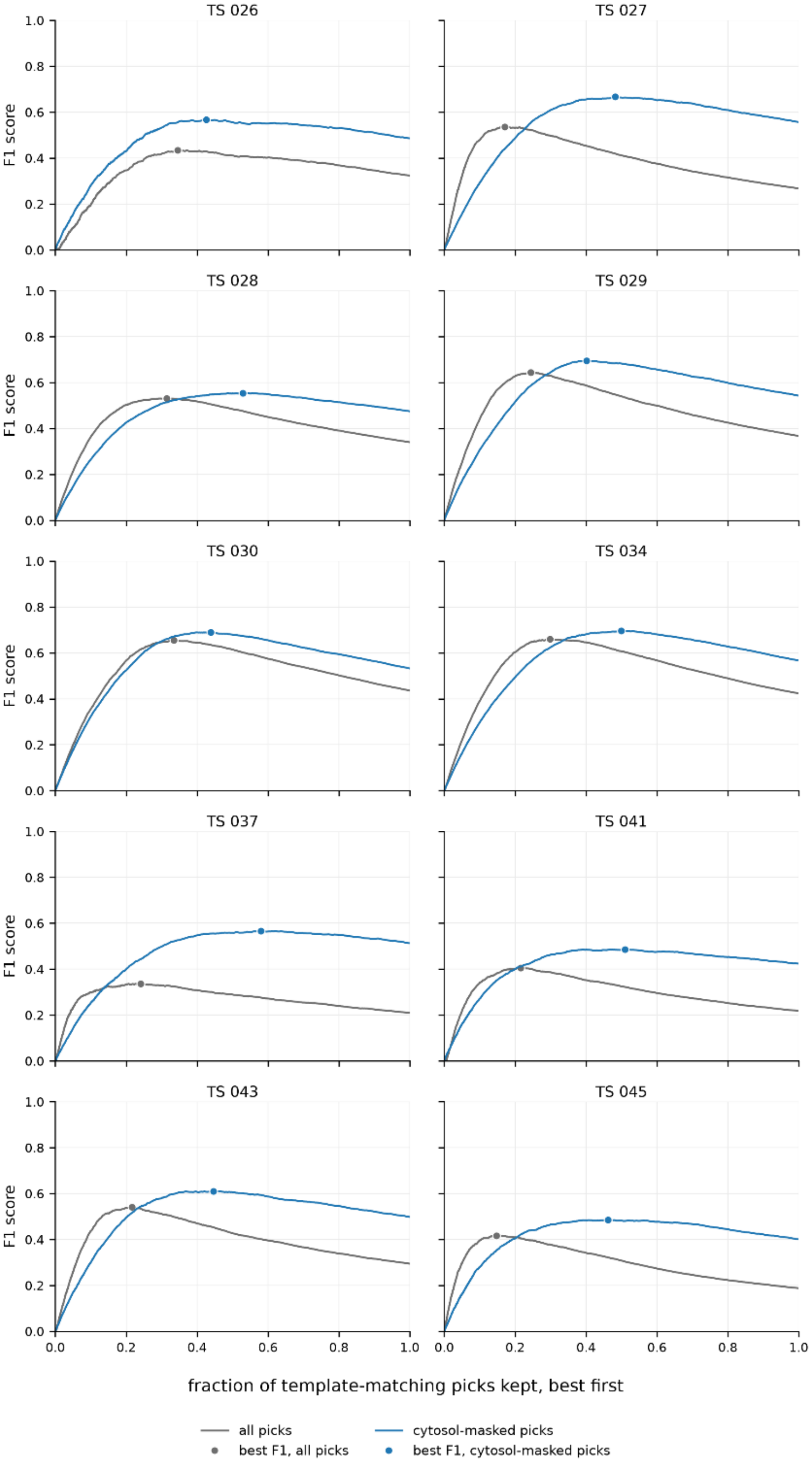

**Supplementary Figure 2.** F1 score of GapStop template matching for ribosomes in the ten DEF tomograms of EMPIAR-10988, as a function of the fraction of the score-ranked candidate list that is kept (best first). Gray: all candidates; blue: candidates inside the deposited cytosol mask. Dots mark the best F1 score of each curve (values in Supplementary Table 3).

**Supplementary Table 3.** Per-tomogram benchmark of the raw GapStop output for ribosomes, for all candidates (all) and for the candidates filtered with the help of the deposited cytosol mask (masked): average precision (AP, area under the precision–recall curve of Supplementary Figure 1), best F1 score (maximum of the F1 curve of Supplementary Figure 2) and maximum achievable recall (recall when the full candidate list is kept). The small differences in maximum achievable recall between the two columns arise because the cytosol mask removes about 0.5% of the ground-truth annotations at its boundaries and because the distance-based matching can assign a different candidate to an annotation once candidates are removed (Section 1.5.1).

| Tomogram | AP (all) | AP (masked) | Best F1 (all) | Best F1 (masked) | Max. achievable recall (all) | Max. achievable recall (masked) |
| --- | --- | --- | --- | --- | --- | --- |
| TS_026 | 0.27 | 0.51 | 0.43 | 0.57 | 0.76 | 0.74 |
| TS_027 | 0.48 | 0.65 | 0.54 | 0.67 | 0.79 | 0.79 |
| TS_028 | 0.45 | 0.48 | 0.53 | 0.55 | 0.71 | 0.71 |
| TS_029 | 0.60 | 0.67 | 0.64 | 0.69 | 0.82 | 0.81 |
| TS_030 | 0.60 | 0.67 | 0.65 | 0.69 | 0.84 | 0.84 |
| TS_034 | 0.62 | 0.68 | 0.66 | 0.70 | 0.82 | 0.82 |
| TS_037 | 0.23 | 0.50 | 0.34 | 0.57 | 0.71 | 0.71 |
| TS_041 | 0.26 | 0.41 | 0.41 | 0.49 | 0.70 | 0.69 |
| TS_043 | 0.45 | 0.58 | 0.54 | 0.61 | 0.78 | 0.77 |
| TS_045 | 0.32 | 0.40 | 0.42 | 0.49 | 0.71 | 0.71 |
| **Median** | **0.45** | **0.54** | **0.53** | **0.59** | **0.77** | **0.76** |

##### *1.5.3 FAS*

The precision and recall curves for FAS are shown in Supplementary Figure 3 and the F1 curves in Supplementary Figure 4; the per-tomogram values are listed in Supplementary Table 4. The picture is very different from that of the ribosomes. While the maximum achievable recall is comparable, ranging from 0.57 (TS_028) to 0.83 (TS_030) with a median of 0.70, consistent with the overall recall of 0.691 computed from all template-matching candidates (Section 1.4.4), i.e. template matching does retrieve most of the deposited FAS particles, each tomogram contains only 16–76 ground-truth FAS particles against 10,000 candidates, so that precision collapses within the first few percent of the ranked list and the recall curves are staircases in which each step corresponds to a single recovered particle. The average precision is low, with a median of 0.20 (range 0.04–0.44) without the mask and 0.23 (range 0.06–0.47) with it. The best F1 score ranges from 0.18 (TS_045) to 0.62 (TS_029), median 0.32, without the mask, and from 0.26 (TS_045) to 0.67 (TS_043), median 0.36, with it, and is reached within the first 0.1–0.7% of the ranked list without the mask (i.e. among the first 10–70 candidates) and within the first 0.3–1.5% with it. At this operating point the recall is only 0.28 (median, without mask) to 0.36 (with mask), against a maximum achievable recall of 0.70 (Supplementary Table 5). A typical threshold on the template-matching score therefore recovers at most about a third of the FAS particles at an acceptable precision, and most of the achievable recall is only reached by descending far down the list, where the true particles are outnumbered by false positives by two orders of magnitude. *This is the regime into which the FAS list was deliberately extended, to test whether these particles can still be recovered (Section 1.4.2).*

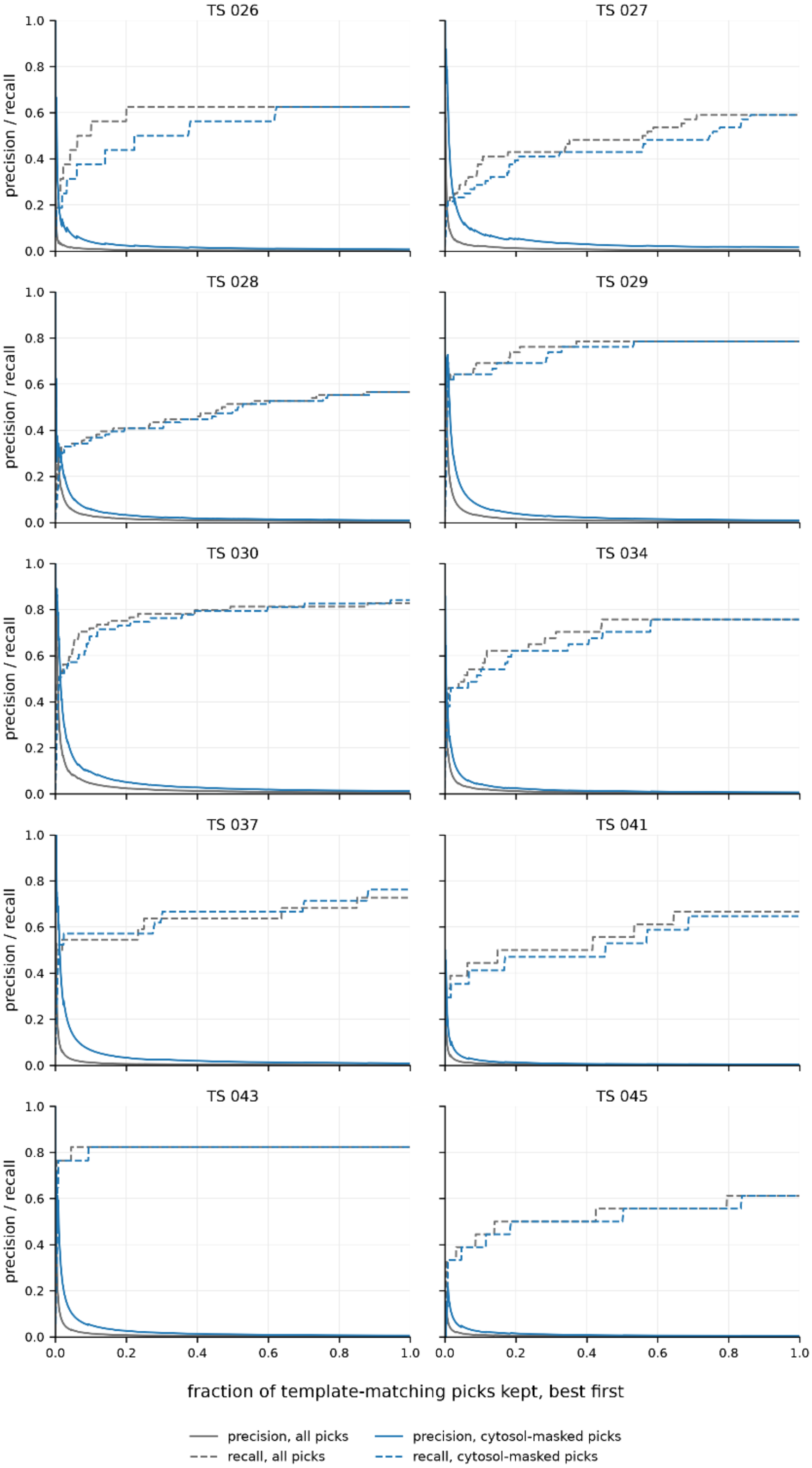

**Supplementary Figure 3.** Precision and recall of GapStop template matching for FAS in the ten DEF tomograms of EMPIAR-10988, as a function of the fraction of the score-ranked candidate list (10,000 candidates per tomogram) that is kept (best first). Solid lines: precision; dashed lines: recall. Gray: all candidates; blue: candidates inside the deposited cytosol mask. The recall reached at the right end of each curve, when the whole candidate list is kept, is the maximum achievable recall reported in Supplementary Table 4.

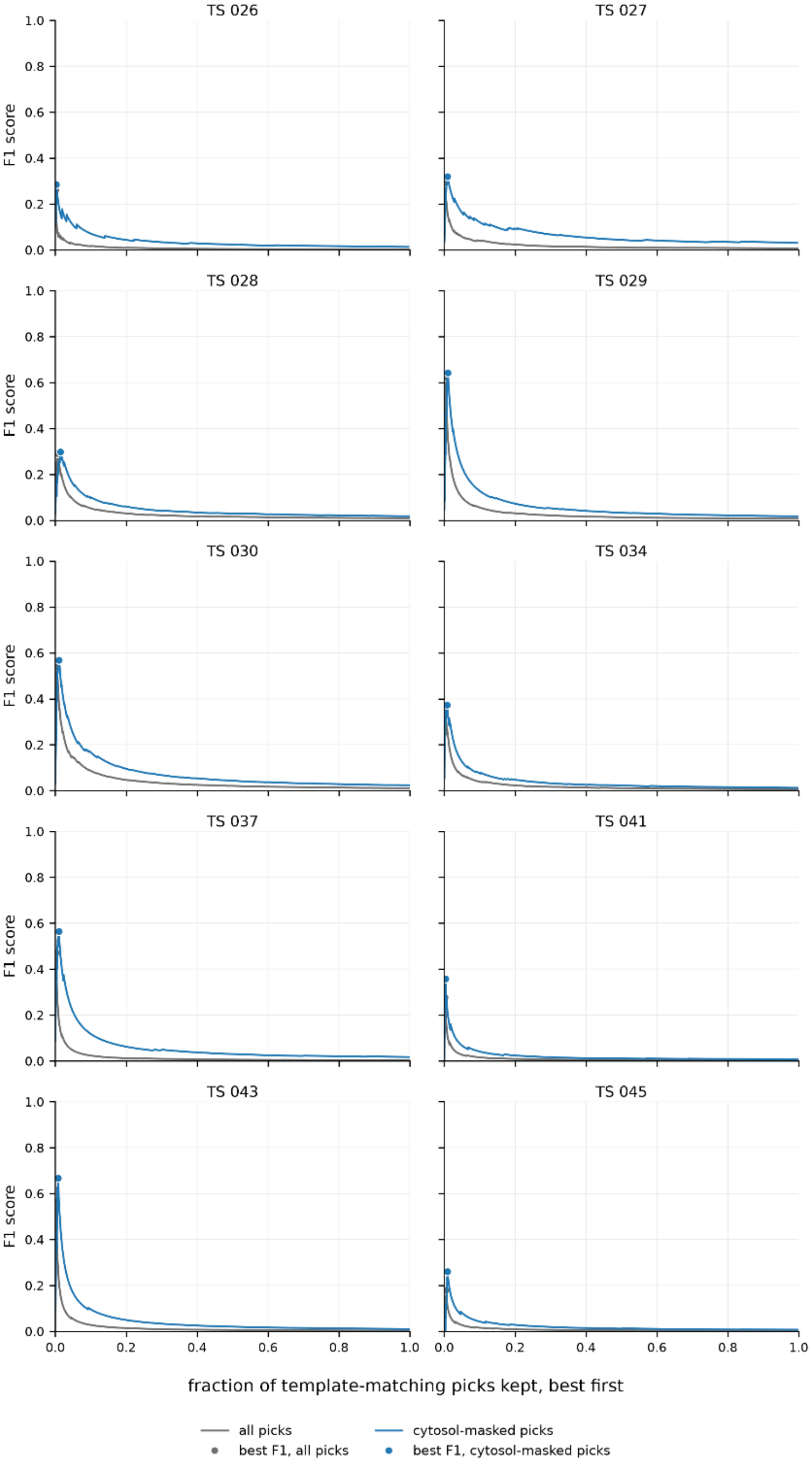

**Supplementary Figure 4.** F1 score of GapStop template matching for FAS in the ten DEF tomograms of EMPIAR-10988, as a function of the fraction of the score-ranked candidate list that is kept (best first). Gray: all candidates; blue: candidates inside the deposited cytosol mask. Dots mark the best F1 score of each curve (values in Supplementary Table 4); for FAS the optimum lies within the first few percent of the list.

**Supplementary Table 4.** Per-tomogram benchmark of the raw GapStop output for FAS, for all candidates (all) and for the candidates filtered with the help of the deposited cytosol mask (masked): average precision (AP, area under the precision–recall curve of Supplementary Figure 3), best F1 score (maximum of the F1 curve of Supplementary Figure 4) and maximum achievable recall (recall when the full list of 10,000 candidates per tomogram is kept). As in Supplementary Table 3, the small differences in maximum achievable recall between the two columns arise from the roughly 0.5% of ground-truth annotations removed by the mask and from the distance-based matching (Section 1.5.1).

| Tomogram | AP (all) | AP (masked) | Best F1 (all) | Best F1 (masked) | Max. achievable recall (all) | Max. achievable recall (masked) |
| --- | --- | --- | --- | --- | --- | --- |
| TS_026 | 0.12 | 0.17 | 0.26 | 0.29 | 0.62 | 0.62 |
| TS_027 | 0.16 | 0.20 | 0.29 | 0.32 | 0.59 | 0.59 |
| TS_028 | 0.13 | 0.14 | 0.29 | 0.30 | 0.57 | 0.57 |
| TS_029 | 0.43 | 0.45 | 0.62 | 0.64 | 0.79 | 0.79 |
| TS_030 | 0.44 | 0.46 | 0.54 | 0.57 | 0.83 | 0.84 |
| TS_034 | 0.25 | 0.26 | 0.35 | 0.37 | 0.76 | 0.76 |
| TS_037 | 0.38 | 0.45 | 0.47 | 0.56 | 0.73 | 0.76 |
| TS_041 | 0.10 | 0.14 | 0.28 | 0.36 | 0.67 | 0.65 |
| TS_043 | 0.33 | 0.47 | 0.56 | 0.67 | 0.82 | 0.82 |
| TS_045 | 0.04 | 0.06 | 0.18 | 0.26 | 0.61 | 0.61 |
| **Median** | **0.20** | **0.23** | **0.32** | **0.36** | **0.70** | **0.70** |

##### *1.5.4 Summary across tomograms*

Supplementary Figure 5 summarizes the three main quantities over the ten tomograms as box plots, and Supplementary Table 5 lists the medians and ranges of all benchmark quantities. For ribosomes, the median average precision rises from 0.45 without the mask to 0.54 with it, and the median best F1 from 0.53 to 0.59, while the maximum achievable recall is essentially unaffected (median 0.77 without and 0.76 with the mask, range 0.69–0.84). For FAS, the average precision is low in both cases (median 0.20 without the mask and 0.23 with it, with a large spread from 0.04 to 0.47), the median best F1 is 0.32 without and 0.36 with the mask, and the maximum achievable recall is 0.70 in both cases (range 0.57–0.84). The cytosol mask therefore mainly improves the ranking-dependent quantities (average precision and best F1), as expected from a filter that removes false positives, but does not change how many true particles template matching can retrieve. For comparison, the DeePiCt study reported that template matching with PyTom reached a lower performance than DeePiCt for ribosomes and failed entirely for FAS (de Teresa-Trueba et al., 2023); the candidate lists generated here with GapStop contain about three quarters of the ground truth for ribosomes and about 70% for FAS.

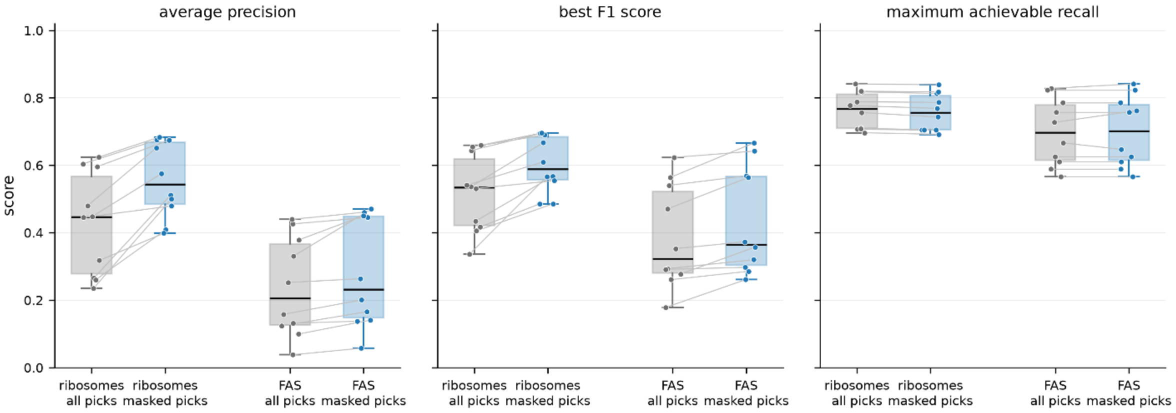

**Supplementary Figure 5.** Benchmark of the raw GapStop output over the ten DEF tomograms of EMPIAR-10988: average precision (left), best F1 score (center) and maximum achievable recall (right) for ribosomes and FAS, for all picks (gray) and for the picks filtered with the help of the deposited cytosol mask (blue, masked picks). Each dot is one tomogram, and gray lines connect the two values of the same tomogram; boxes show the median and interquartile range, and whiskers the full range. Medians and ranges are listed in Supplementary Table 5. The maximum achievable recall with the mask is sometimes slightly lower and sometimes slightly higher than without it, because the mask removes about 0.5% of the ground-truth annotations at its boundaries and because the distance-based, one-to-one matching can assign a different candidate to an annotation once candidates are removed (Section 1.5.1); these differences are of the order of 0.01.

**Supplementary Table 5.** Median (minimum–maximum) over the ten DEF tomograms of the benchmark quantities of the raw GapStop output for ribosomes and FAS, for all candidates (all) and for the candidates filtered with the help of the deposited cytosol mask (masked): average precision, best F1 score, precision and recall at the best-F1 operating point, fraction of the score-ranked list that is kept at that point, and maximum achievable recall (Supplementary Figure 5). The maximum achievable recall differs marginally between the all and masked columns because the mask removes about 0.5% of the ground-truth annotations and because of the distance-based matching (Section 1.5.1).

| Quantity | Ribosomes (all) | Ribosomes (masked) | FAS (all) | FAS (masked) |
|---|---|---|---|---|
| Average precision | 0.45 (0.23–0.62) | 0.54 (0.40–0.68) | 0.20 (0.04–0.44) | 0.23 (0.06–0.47) |
| Best F1 score | 0.53 (0.34–0.66) | 0.59 (0.49–0.70) | 0.32 (0.18–0.62) | 0.36 (0.26–0.67) |
| Precision at best F1 | 0.55 (0.29–0.71) | 0.62 (0.45–0.78) | 0.54 (0.13–0.69) | 0.59 (0.21–0.67) |
| Recall at best F1 | 0.51 (0.40–0.64) | 0.58 (0.52–0.68) | 0.28 (0.19–0.65) | 0.36 (0.19–0.77) |
| Fraction of list kept at best F1 | 0.24 (0.15–0.34) | 0.47 (0.40–0.58) | 0.002 (0.001–0.007) | 0.009 (0.003–0.015) |
| Maximum achievable recall | 0.77 (0.70–0.84) | 0.76 (0.69–0.84) | 0.70 (0.57–0.83) | 0.70 (0.57–0.84) |

#### 1.6 Conclusion

Template matching with GapStop, run with a permissive extraction threshold, retrieves about three quarters of the deposited ground-truth particles for ribosomes (recall 0.761; 19,715 of 25,901) and about 70% for FAS (recall 0.691; 253 of 366), the latter being a target for which template matching had been reported to fail in the original study. The price of this recall is a low precision of the raw output (0.188 for ribosomes and 0.0025 for FAS), and a threshold on the score alone cannot recover it: the best F1 score is reached early in the ranked list, and most of the achievable recall lies below that threshold, among a large majority of false positives. For ribosomes, with about four candidates per ground-truth particle, this is precisely the situation that PickyMate is designed to address, by assisting the curation of a long, permissive candidate list. For FAS, with about 270 candidates per ground-truth particle, the list is deliberately more extreme than what PickyMate is meant for, and it serves as a test of whether the low-scoring candidates of template matching can still be exploited (Section 1.4.2): whether they contain genuine particles, and whether the embeddings still group them with the high-scoring ones (Supplementary Notes 2 and 3). As shown in Supplementary Note 4, the ground truth itself is not perfect, and the independent curation of these candidate lists adds genuine particles that were absent from it; for FAS, the 390 new particles more than double the number of ground-truth particles (366) and significantly improve the resolution of the average, which answers the first question of the FAS test in the affirmative; Supplementary Notes 2 and 3 answer the second for TomoTwin, whose embeddings concentrate the genuine FAS candidates in a limited part of the projection, but not for the current CryoSiam model, which scatters them. The candidate lists described here are therefore not only a sufficient starting point to reproduce the ground truth but also a means of extending it.

### Supplementary Note 2: TomoTwin embeddings of whole tomograms and of template-matching candidates on the EMPIAR-10988 defocus dataset

#### 2.1 Overview

TomoTwin (Rice et al., 2023) is the main pretrained embedding model used by PickyMate at the time of writing; the embedding model is a replaceable component, and future versions will accept newer models, including the foundation models emerging for cryo-ET (Supplementary Note 3). This note describes what its embeddings reveal about the two targets of the EMPIAR-10988 defocus (DEF) dataset (de Teresa-Trueba et al., 2023), ribosomes and fatty acid synthase (FAS), when TomoTwin is applied in three different ways. In a first attempt (Section 2.3.2), TomoTwin is used as recommended by its developers. Embeddings are computed for the whole tomogram exhaustively: one subvolume is extracted and embedded at every second voxel along each axis (a stride of 2 voxels). The embeddings are then reduced to two dimensions with UMAP, and the user is expected to isolate the clusters that correspond to the particles of interest. In a second attempt (Section 2.3.3), the same procedure is restricted to the cytosol masks deposited with the dataset. This is the option the developers recommend when such a mask can be produced. In a third attempt (Section 2.4), embeddings are computed for only the positions of the template-matching candidates generated with GapStop (Cruz-León et al., 2024), which are described in Supplementary Note 1. This is how PickyMate uses it. In all three cases the embeddings are reduced to two dimensions with UMAP and colored with the deposited ground-truth annotations. The question asked is therefore the same: how easily could a user isolate the ribosomes and the FAS particles from the embedding space? Section 2.5 compares the computational cost of the three approaches, and Section 2.6 summarizes the observations on which the design of PickyMate relies.

#### 2.2 Data and software

The tomograms, ground-truth annotations and cytosol masks of the ten DEF tomograms are those described in the Overview of the Supplementary Notes. The template-matching candidates used in Section 2.4 are the 104,650 ribosome candidates and the 100,000 FAS candidates (10,000 per tomogram) generated with GapStop v0.3 (Cruz-León et al., 2024) within Scipion (de la Rosa-Trevín et al., 2016), as described in Supplementary Note 1. Of these, 19,715 and 253 respectively fall within 10 voxels of a ground-truth annotation (roughly the radius of a ribosome or of a FAS particle). This is the matching criterion of the DeePiCt study (de Teresa-Trueba et al., 2023), and it is applied throughout the manuscript.

TomoTwin (Rice et al., 2023) was installed as a standalone package from the GitHub repository of the developers (https://github.com/MPI-Dortmund/tomotwin-cryoet) at the latest commit available at the time of these experiments (commit fda41cf, 26 August 2025). It was used together with the latest pretrained model released by the developers (version 09.2023). In order to run the latest version of the package and keep full control over its inputs and outputs, as required for the modification described in Section 2.4.1, we used TomoTwin without the Scipion wrapper. The 32-dimensional embeddings were reduced to two dimensions with UMAP (McInnes et al., 2018). This is the representation in which the clustering workflow of TomoTwin is performed (Rice et al., 2023). In the remainder of this note we call the result the UMAP projection of the embeddings. For the projections of single tomograms (Sections 2.3 and 2.4.2), UMAP was run through the umap sub-command of tomotwin_tools.py, with its default parameters; the single projection of the whole dataset (Section 2.4.3) was fitted with the umap-learn package (McInnes et al., 2018). In particular, for the whole tomograms the model is fitted on a random sample of 400,000 embeddings and then applied to all of them (Section 2.3.1). The projections were plotted and colored with in-house Python scripts. The deposited ground-truth annotations were used to color the embeddings that match a ground-truth ribosome or FAS particle, i.e. the grid position closest to the annotation (Section 2.3) or the candidate within 10 voxels of it (Section 2.4), so that they can be distinguished from the others. This lets the question of Section 2.1 be asked directly: how easy is it for a user to identify and isolate these clusters?

#### 2.3 Embedding whole tomograms

##### *2.3.1 Procedure*

Each tomogram was embedded with the command recommended in the TomoTwin documentation (https://tomotwin-cryoet.readthedocs.io/),

```
tomotwin_embed.py tomogram -m <model> -v <tomogram>.rec -b 256 -s 2 -o <output_directory>
```

i.e. with a stride of 2 voxels in each direction (-s 2), so that one subvolume is extracted and embedded at every second voxel along each axis, and with a batch size of 256 subvolumes per GPU (-b 256; the embedding was run on a workstation with two GPUs, Section 2.5). All other parameters were left at their defaults. This produces one 32-dimensional embedding per grid position, i.e. 55,680,000 embeddings per tomogram. The number is the same for all ten tomograms since they have identical sizes (Supplementary Table 6). The embeddings were then projected with

```
tomotwin_tools.py umap -i <embeddings> -o <umap>
```

which does not fit UMAP on all the embeddings. Because of the size of the embedding set, the UMAP model is fitted on a random sample of 400,000 embeddings (the default fit_sample_size of tomotwin_tools.py umap). The fitted model is then used to transform all the embeddings of the tomogram. This is the procedure followed in the TomoTwin publication, where the clustering analysis of whole tomograms was performed in the same way (Rice et al., 2023). The masked run (Section 2.3.3) used the same commands, with the deposited cytosol mask passed through the --mask argument of tomotwin_embed.py,

```
tomotwin_embed.py tomogram -m <model> -v <tomogram>.rec -b 256 -s 2 --mask <cytosol_mask>.mrc -o <output_directory>
```

which restricts the embedding to the grid positions inside the mask. This reduces the number of embeddings to between 2,993,796 (TS_026) and 18,339,474 (TS_028) per tomogram, 9.2 million on average (Supplementary Table 6). In all projections (Supplementary Figures 6 and 7, detailed in the following subsections), the embeddings are drawn in gray. Those located at the positions of the deposited ground-truth ribosomes and FAS particles are overlaid in blue and red respectively.

##### *2.3.2 Whole tomograms without the cytosol mask*

Supplementary Figure 6 shows the UMAP projections of the ten tomograms embedded without any mask. In the UMAP projection of every tomogram, the ground-truth ribosomes and FAS particles occupy a small region. This region is buried within a vast cloud of embeddings that correspond to background, membranes, other complexes and the volume outside the lamella. Within that small region, the ribosome embeddings are dispersed over several clumps rather than forming a single cluster, and the FAS embeddings lie among them. The two targets are thus not separated in the projection, and no boundary drawn by hand would isolate either of them. The fraction of embeddings that belong to a target is minute (838 ribosome and 16 FAS embeddings out of 55.7 million for TS_026). Any region that contains all the target embeddings therefore also contains a very large number of unwanted ones. Without the ground-truth coloring, which a user does not have, neither target could be identified from these projections.

##### *2.3.3 Whole tomograms with the cytosol mask*

Supplementary Figure 7 shows the projections obtained when the embedding is restricted to the deposited cytosol masks. With the mask, no embedding is computed for the volume outside the lamella and its edges, nor for the regions of the cell that are not of interest, such as the nucleus, the mitochondria and other organelles. This reduces the embedding set by a factor of 3 to 19 depending on the tomogram (6 on average; Supplementary Table 6) and makes the clusters formed by the target embeddings more visible: the ribosome embeddings are more compact, and the FAS embeddings tend to lie together at the edge of the ribosome cloud. The two targets nevertheless remain intertwined, the ribosome embeddings still spread over several clumps, and the target region is still surrounded by a dense cloud of unlabeled embeddings. A mask of the region of interest therefore helps. It is not sufficient, however, to isolate either target from the whole-tomogram embeddings without a considerable cleaning effort. That even the mask does not suffice reflects the difficulty of the dataset: these in situ tomograms of a crowded cytoplasm are considerably more challenging than the tomograms on which TomoTwin was benchmarked (Rice et al., 2023).

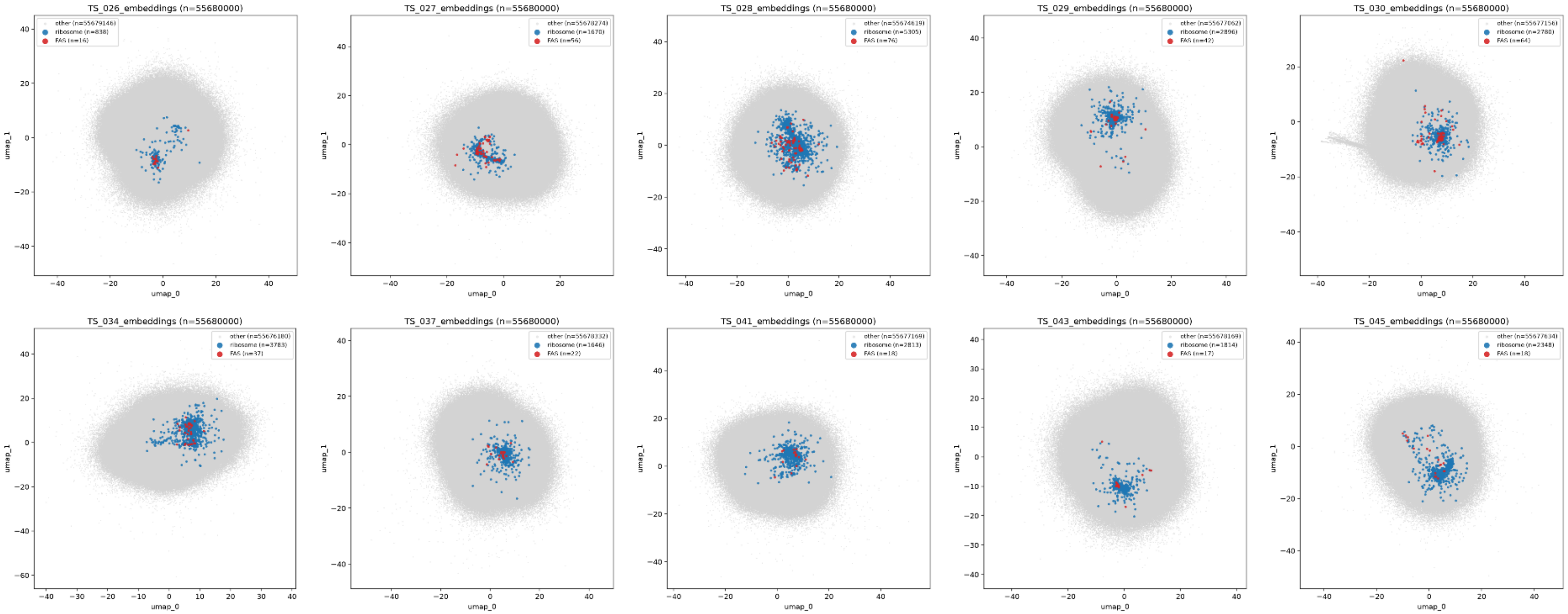

**Supplementary Figure 6.** TomoTwin applied to the whole tomograms of the EMPIAR-10988 DEF dataset without a region-of-interest mask. Each panel shows the UMAP projection of the TomoTwin embeddings of one tomogram (TS_026 to TS_045), computed on a grid with a stride of 2 voxels (about 56 million embeddings per tomogram; n in the panel titles). Gray: all embeddings; blue: embeddings at the positions of the deposited ground-truth ribosomes; red: embeddings at the positions of the deposited ground-truth FAS particles. The ground-truth embeddings are confined to a small region of the projection, spread over several clumps, and the two targets are intertwined; without the ground-truth coloring, neither could be isolated from the projection.

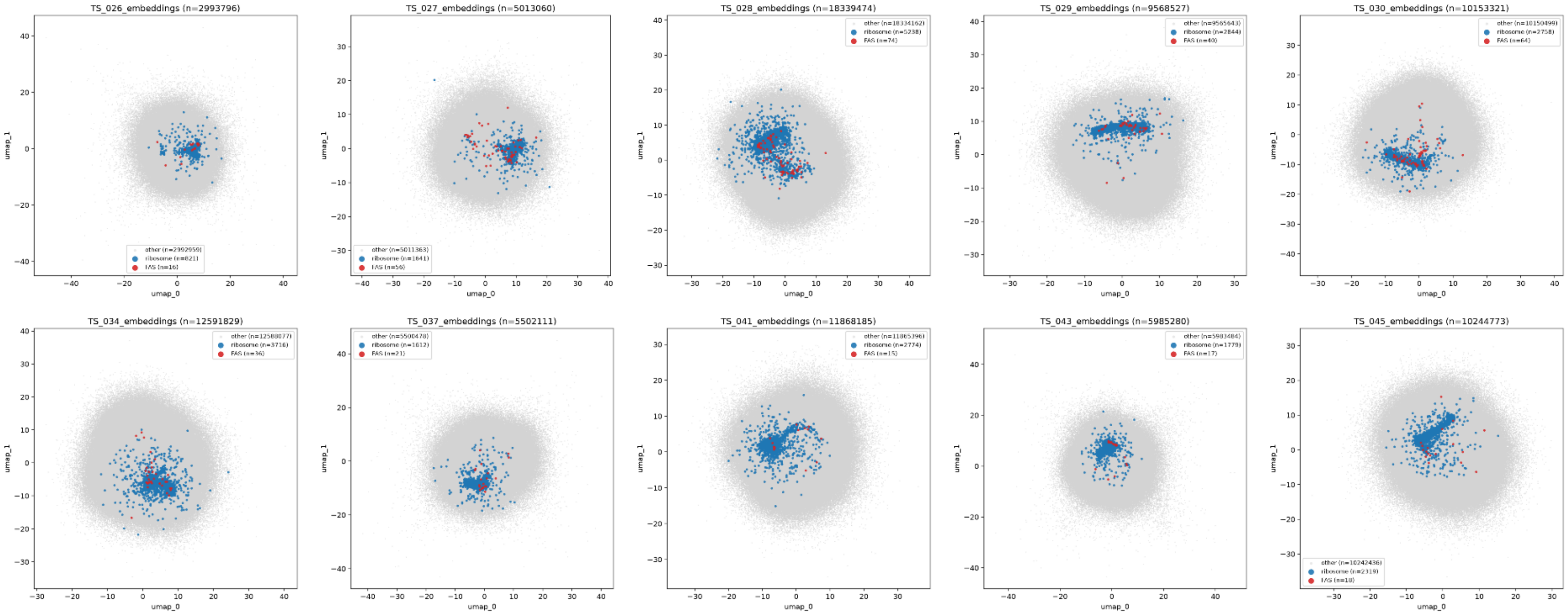

**Supplementary Figure 7.** TomoTwin applied to the whole tomograms of the EMPIAR-10988 DEF dataset restricted to the deposited cytosol masks (--mask argument of tomotwin_embed.py). Same layout and colors as Supplementary Figure 6; the mask reduces the number of embeddings to between 3.0 and 18.3 million per tomogram (n in the panel titles; Supplementary Table 6). The target embeddings form more visible clusters than without the mask, but the ribosome and FAS embeddings remain intertwined and surrounded by unlabeled embeddings.

#### 2.4 Embedding the template-matching candidates

##### *2.4.1 Procedure*

TomoTwin has no option to compute embeddings at a list of given positions rather than on a regular grid. We therefore wrote a script, tomotwin_embed_picks.py, distributed with PickyMate:

```
PickyMate/tools/tomotwin_embed_picks.py
```

The script reuses the embedding code of TomoTwin unchanged but accepts an additional --coords argument. This argument takes a text file of pre-picked coordinates in three columns (X Y Z, in voxels of the tomogram). The script then extracts one subvolume centered at each coordinate instead of scanning the tomogram. The usage instructions are given in the script itself. The model, box size and output format are those of TomoTwin, so that the resulting embeddings can be projected with the umap sub-command of tomotwin_tools.py exactly as the whole-tomogram or masked embeddings are. We applied this script to the 104,650 ribosome candidates and the 100,000 FAS candidates generated with GapStop (see Supplementary Note 1). This yields between 3,081 and 16,737 ribosome embeddings per tomogram, and exactly 10,000 FAS embeddings per tomogram since the FAS candidate list had been truncated to the 10,000 best-scoring candidates of each tomogram (Supplementary Table 6). This is also the mode in which PickyMate uses TomoTwin: the embeddings are computed once, only at the candidate positions, at a small fraction of the cost of embedding the whole tomograms (Section 2.5). Because template matching reduces the number of embeddings by three orders of magnitude, UMAP can then be fitted either per tomogram (Section 2.4.2) or on all the tomograms of the dataset at once (Section 2.4.3).

##### *2.4.2 Projections per tomogram*

Supplementary Figures 8 and 9 show, for each tomogram, the UMAP projection of the embeddings of the ribosome candidates (Supplementary Figure 8) and of the FAS candidates (Supplementary Figure 9). The candidates that match a ground-truth annotation are in blue and the others in gray. The picture differs markedly from that of the whole-tomogram embeddings. For the ribosomes, the ground-truth candidates form a well-defined, dense region of the UMAP projection of every tomogram, generally at one end of the point cloud. The remaining candidates occupy the rest. This region is generally, but not always, a single compact cluster (it is elongated or split in some tomograms, for example TS_026 and TS_037), and a few ground-truth candidates are scattered among the others. Nevertheless, the proximity of the points to one another means that the large majority of the true ribosomes could be isolated with far fewer decisions than the inspection of the full list of template-matching candidates. The reduction of the curation effort obtained with PickyMate is quantified in Supplementary Note 5 (in its simulations, which count the decisions needed to confirm 90% of the true picks of a tomogram, re-ranking saves between a quarter and 40% of the decisions on the first tomogram, depending on the distance and schedule used, and more than 40% from the second tomogram onwards). For FAS, the ground-truth candidates are far fewer (between 10 and 53 of the 10,000 candidates per tomogram) and more dispersed. They are still concentrated along a limited part of the projection, generally at its periphery. In some tomograms (for example TS_043 and TS_027) they even form an evident cluster, which would restrict the search to a small region of the embedding space containing nearly all the valid candidates. In practice, of course, the ground-truth coloring is not available: the user sees only the gray point cloud, and the difficulty is to find where the true particles lie in it. TomoTwin offers two ways of doing so, delineating clusters by hand in the UMAP projection or embedding a few reference particles and selecting the candidates closest to them; both depend on choices made before any candidate has been inspected. This is the motivation for the strategy of PickyMate, which instead ranks the candidates by the distance of their embeddings to the candidates already confirmed and, optionally, away from those already rejected. The region of the true particles is thus found progressively from the curator's own decisions. The template-matching scores help here: the candidates are first presented in score order, so that the first decisions are the easy ones, on the highest-scoring candidates.

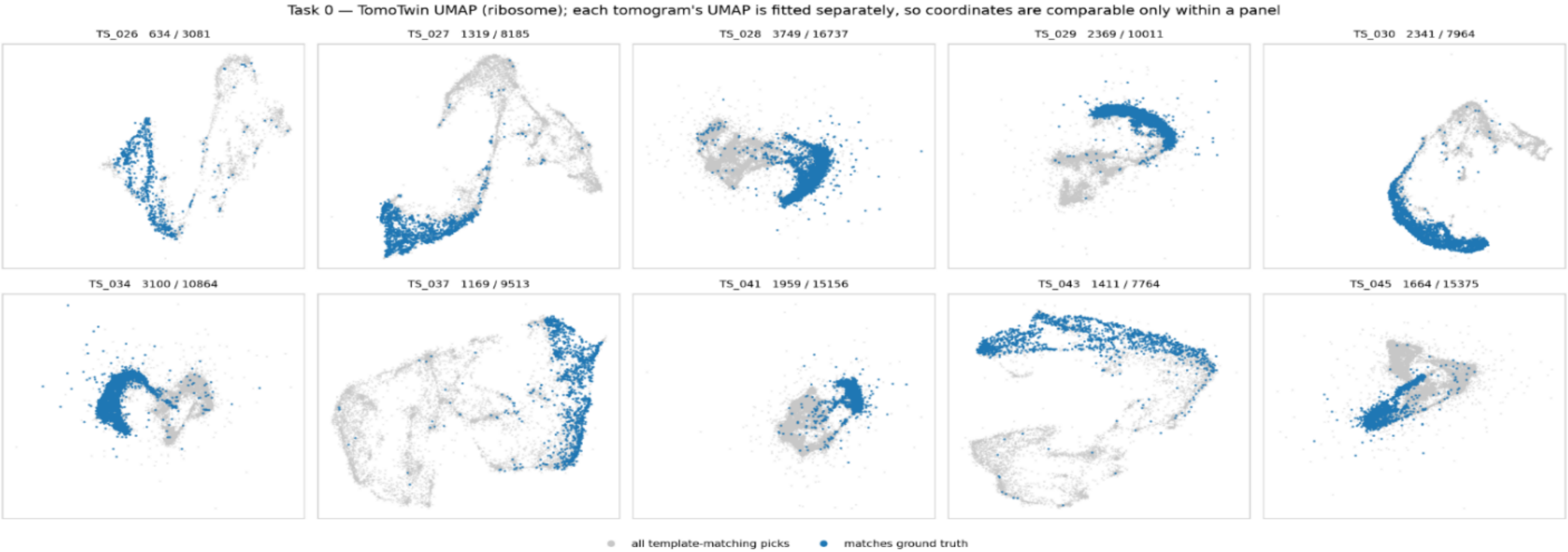

**Supplementary Figure 8.** TomoTwin embeddings of the GapStop template-matching ribosome candidates of the ten tomograms of the EMPIAR-10988 DEF dataset (TS_026 to TS_045), projected per tomogram. Each panel is the UMAP projection, fitted separately for each tomogram, of the embeddings of all the ribosome candidates of that tomogram (gray; the number of candidates is given after the slash in the panel title), with the candidates that match a deposited ground-truth annotation in blue (number before the slash). Because the UMAP is fitted per tomogram, coordinates are comparable only within a panel. The ground-truth candidates form a much better-defined region than in the whole-tomogram embeddings of Supplementary Figures 6 and 7.

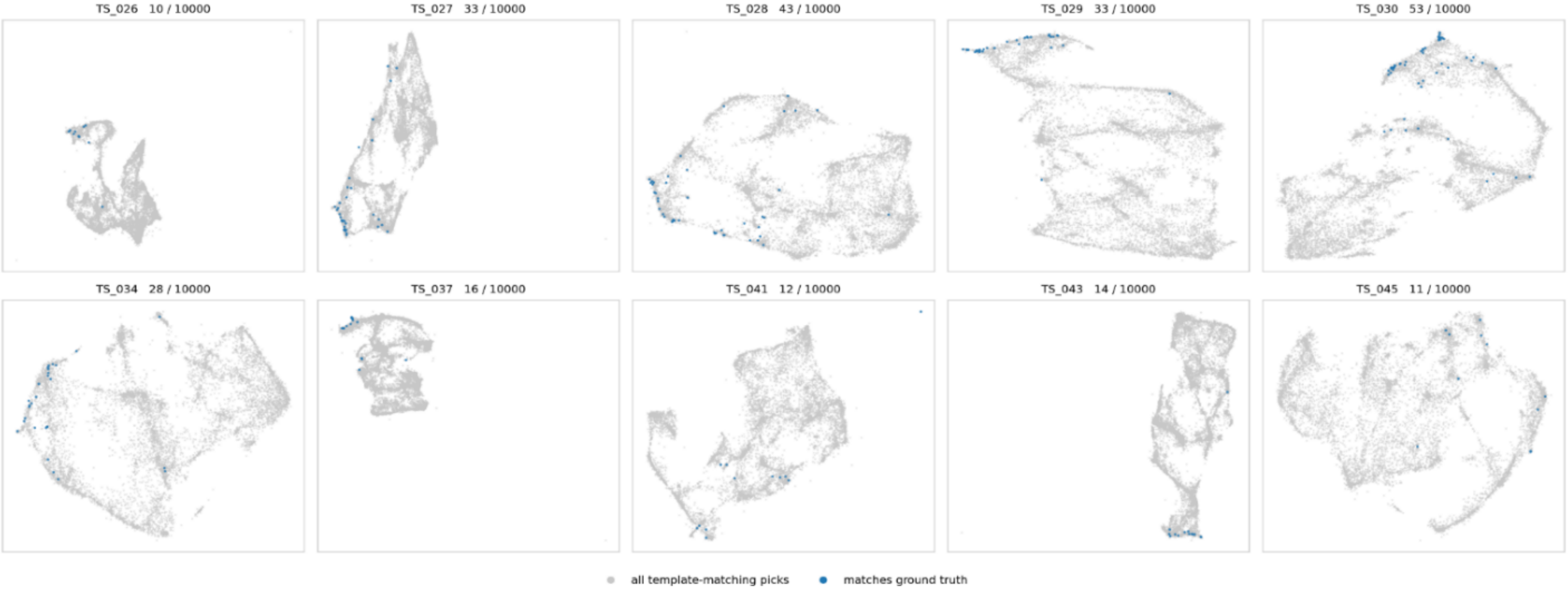

**Supplementary Figure 9.** TomoTwin embeddings of the GapStop template-matching FAS candidates of the ten tomograms of the EMPIAR-10988 DEF dataset (TS_026 to TS_045), projected per tomogram. Each panel is the UMAP projection, fitted separately for each tomogram, of the embeddings of all the FAS candidates of that tomogram (gray; the number of candidates is given after the slash in the panel title), with the candidates that match a deposited ground-truth annotation in blue (number before the slash). Because the UMAP is fitted per tomogram, coordinates are comparable only within a panel. The ground-truth FAS candidates are far fewer and more dispersed than the ribosomes of Supplementary Figure 8, but remain concentrated along a limited part of the projection, generally at its periphery, and in some tomograms (for example TS_027 and TS_043) they form an evident cluster.

##### ***2.4.3 One projection for the whole dataset***

Once template matching is used as candidate generator, the number of candidate embeddings is small: about 10,000 per target and per tomogram, against 55.7 million for a whole tomogram and 3 to 18 million within the cytosol mask. UMAP can therefore also be fitted once on the embeddings of all ten tomograms together. This dataset-wide projection was fitted with the umap-learn package (McInnes et al., 2018), as described in the main text, whereas the per-tomogram projections of Sections 2.3 and 2.4.2 were computed with the umap sub-command of tomotwin_tools.py (Section 2.2). This holds not only for the ten tomograms used here but also for datasets of today's standards, of a few tens to a few hundred tomograms, whose candidates can all be projected together in one UMAP (Section 2.5). Supplementary Figure 10 shows this dataset-wide projection for the ribosome candidates (top) and the FAS candidates (bottom). It is colored in three ways: by whether the candidate was confirmed by the curator in PickyMate (green, left), by whether it matches a ground-truth annotation (blue, center) and by the tomogram it comes from (right). Two observations follow. First, the confirmed candidates and the ground-truth candidates occupy the same region of the projection: for ribosomes a large, continuous band along one side of the point cloud, and for FAS a sparser but equally localized set of regions at its periphery. The curation performed in PickyMate, during which the ground truth was never consulted, thus independently recovered the region of the embedding space in which the ground truth lies. Second, and more important for the design of PickyMate, the candidates of the ten tomograms are spread over the entire projection and intermixed with one another. This dataset-wide projection is not partitioned by tomogram: the fraction of nearest neighbors that come from the same tomogram is only 1.29 times what would be expected by chance for ribosomes (1.15 times among the confirmed candidates) and 1.27 times for FAS (1.26 times among the confirmed candidates). This fraction was computed in the dataset-wide UMAP projection of Supplementary Figure 10. For each candidate, we took the proportion of its $k = 15$ nearest neighbors (k-nearest neighbors as implemented in scikit-learn; Pedregosa et al., 2011) that come from the same tomogram. This proportion was averaged over all candidates and divided by the proportion expected if the tomogram labels were distributed at random. The fraction is lower among the confirmed candidates than among all the candidates (markedly for ribosomes, marginally for FAS). The embeddings of copies of the same object are thus more coherent across tomograms than those of the rest of the candidates, which correspond to arbitrary cellular content. A residual tomogram-specific component nevertheless remains: the embeddings are not fully invariant to the tomogram. This is expected, since each tomogram has its own defocus, thickness and ice quality, and since similar features within one tomogram are genuinely similar. This bias is small, however, compared with the structure imposed by the particles. The clusters are therefore defined mostly by the particle and only marginally by the tomogram, i.e. the TomoTwin embeddings are mostly coherent across the dataset. PickyMate relies on this fact to curate the whole dataset collectively: the decisions taken on one tomogram inform the ranking of the candidates in every other. To our knowledge, this had not been shown before. When whole tomograms are embedded, the number of embeddings per tomogram (55.7 million, Section 2.3.1) already exceeds what UMAP can practically be fitted on. The projection is then necessarily computed per tomogram and from a random sample of 400,000 embeddings, as in the TomoTwin publication.

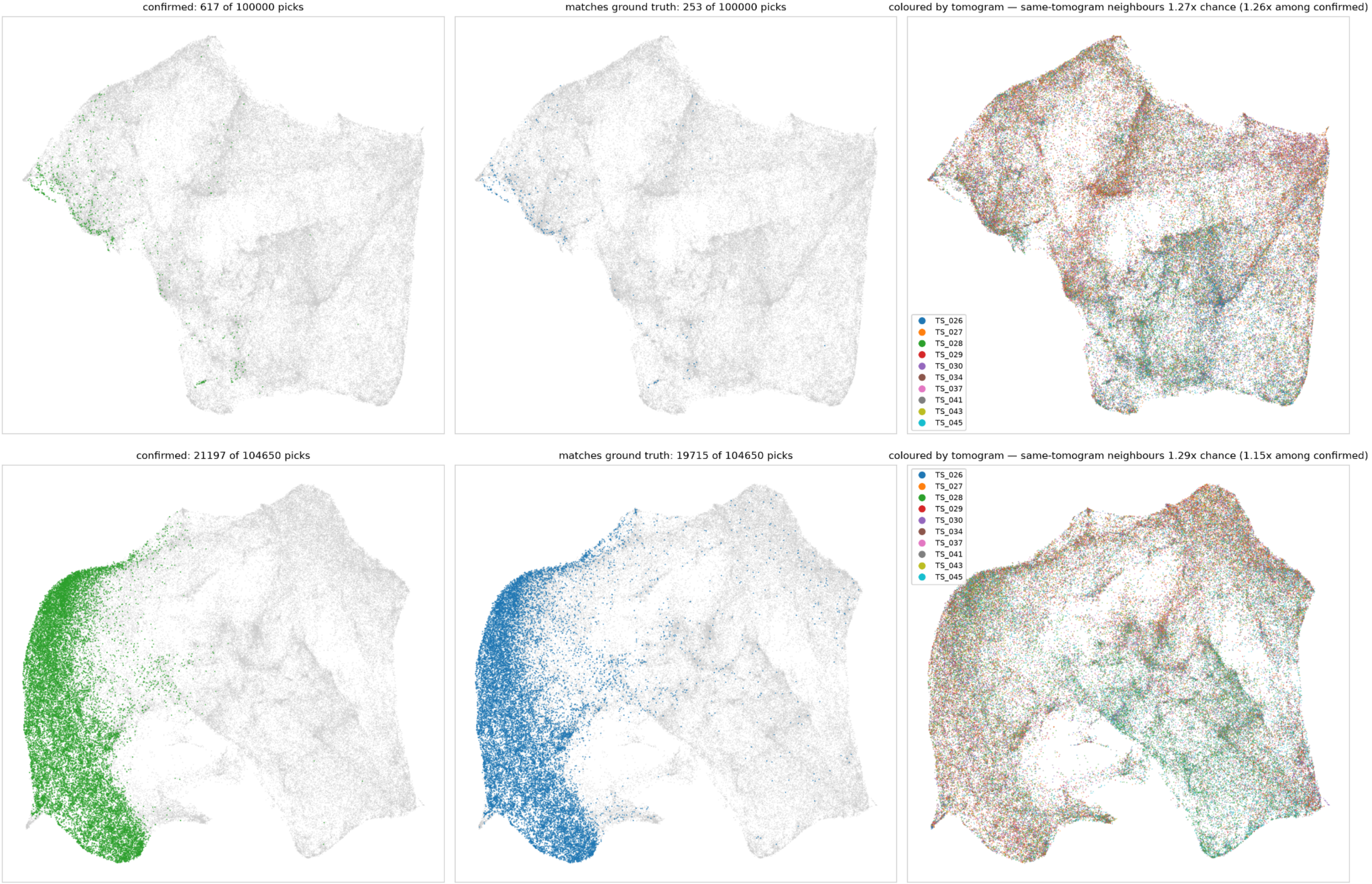

**Supplementary Figure 10.** One UMAP projection fitted on the TomoTwin embeddings of the GapStop template-matching candidates of all ten tomograms of the EMPIAR-10988 DEF dataset together, i.e. a single embedding space for the whole dataset. Top: the 104,650 ribosome candidates; bottom: the 100,000 FAS candidates. Left: candidates confirmed by the curator in PickyMate (green). Center: candidates matching a deposited ground-truth annotation (blue; 19,715 ribosomes and 253 FAS). Right: the same projection colored by tomogram of origin. The candidates of the ten tomograms are intermixed over the whole projection, and the fraction of nearest neighbors that come from the same tomogram is close to chance (1.29 times chance for ribosomes and 1.27 times for FAS; 1.15 and 1.26 times among the confirmed candidates), showing that the embeddings are mostly coherent across the dataset rather than specific to each tomogram.

#### 2.5 Computational cost of the three approaches

Supplementary Table 6 lists, for each tomogram, the number of TomoTwin embeddings computed in the three approaches of this note, and the corresponding embedding times. Embedding a whole tomogram with the default stride of 2 produces 55,680,000 embeddings and took about 3 h per tomogram on two NVIDIA GeForce RTX 4090 GPUs (24 GB each) of our local workstation. The times of the two other approaches are given relative to this measurement, because they vary from tomogram to tomogram with the size of the region of interest retained by the mask and with the number of candidates: the embedding time is taken as proportional to the number of embeddings, plus about 1 min per tomogram for the fixed overhead of TomoTwin (loading the tomogram and the model, and writing the embeddings). Restricting the embedding to the deposited cytosol mask reduces the number of embeddings by a factor of 3 to 19 depending on the tomogram (6 on average), i.e. to about 30 min per tomogram (between about 10 min and 1 h depending on the tomogram). Restricting it to the template-matching candidates, which were embedded separately for each target, reduces the number of embeddings by a factor of 3,300 to 18,000 (3,081 to 16,737 ribosome candidates and 10,000 FAS candidates per tomogram). The embedding itself then takes only a few seconds, and the run time is dominated by the fixed overhead: about 1 min per tomogram and per target. For the ten tomograms of the dataset, this is about 10 min per target, i.e. about 20 min for ribosomes and FAS together, against about 5 h with the cytosol masks and 30 h for the whole tomograms (last row of Supplementary Table 6).

**Supplementary Table 6.** Number of TomoTwin embeddings per tomogram of the EMPIAR-10988 DEF dataset in the three approaches (and for all ten tomograms together), and estimated embedding time per tomogram and for the whole dataset. Whole tomogram: default stride of 2 voxels (Section 2.3.2). Cytosol mask: same stride restricted to the deposited mask (Section 2.3.3); the reduction factor relative to the whole tomogram is given in parentheses. Candidates: GapStop template-matching candidates embedded with tomotwin_embed_picks.py (Section 2.4); ribosome and FAS candidates were embedded separately and are listed separately. Times are for two NVIDIA RTX 4090 GPUs; the whole-tomogram time was measured and the two others are inferred proportionally to the number of embeddings, plus about 1 min per tomogram of fixed overhead (loading the tomogram and the model, writing the embeddings).

| Tomogram | Whole tomogram | Cytosol mask (reduction) | Ribosome candidates | FAS candidates |
| --- | --- | --- | --- | --- |
| TS_026 | 55,680,000 | 2,993,796 (×18.6) | 3,081 | 10,000 |
| TS_027 | 55,680,000 | 5,013,060 (×11.1) | 8,185 | 10,000 |
| TS_028 | 55,680,000 | 18,339,474 (×3.0) | 16,737 | 10,000 |
| TS_029 | 55,680,000 | 9,568,527 (×5.8) | 10,011 | 10,000 |
| TS_030 | 55,680,000 | 10,153,321 (×5.5) | 7,964 | 10,000 |
| TS_034 | 55,680,000 | 12,591,829 (×4.4) | 10,864 | 10,000 |
| TS_037 | 55,680,000 | 5,502,111 (×10.1) | 9,513 | 10,000 |
| TS_041 | 55,680,000 | 11,868,185 (×4.7) | 15,156 | 10,000 |
| TS_043 | 55,680,000 | 5,985,280 (×9.3) | 7,764 | 10,000 |
| TS_045 | 55,680,000 | 10,244,773 (×5.4) | 15,375 | 10,000 |
| **All ten** | **556,800,000** | **92,260,356 (×6.0)** | **104,650** | **100,000** |
| Time / tomogram | ~3 h (measured) | ~30 min (10–60 min) | ~1 min | ~1 min |
| Time / all ten | ~30 h | ~5 h | ~10 min | ~10 min |

Three consequences follow. First, the computational burden moves from the embedding to the template matching. The TomoTwin publication identifies the embedding step as the only step with notable processing time (Rice et al., 2023). Here its cost becomes negligible compared with the template matching that precedes it, so that embeddings can be computed for every candidate of a permissive candidate list at marginal cost. This also holds when the data are processed at a finer binning or a larger scale. The number of template-matching candidates is fixed whatever the binning of the tomogram; only the box size of the subvolumes would increase if needed. Embedding whole tomograms at a finer binning, in contrast, multiplies the number of voxels, and hence of grid positions to embed, by the cube of the binning factor. At bin 2 (6.74 Å per voxel) instead of bin 4, a whole tomogram would require about 445 million embeddings (8 × 55.7 million), i.e. about 24 h instead of 3 h, whereas the number of candidates would still be about 20,000. With the PickyMate strategy, the heavy part of the computation is therefore carried out once, by the template matching, and not by the embedding step as in the original TomoTwin proposition (Rice et al., 2023).

Second, the targets become easier to separate. As Supplementary Figures 6 to 9 show, the reduction is not only quantitative. The whole-tomogram embedding sets are dominated by background, membranes and off-center or duplicated subvolumes, among which the few target embeddings are intertwined. The embedding set of the template-matching candidates, in contrast, contains only subvolumes centered on a plausible particle, so that the separation of the targets in the UMAP projection becomes much easier.

Third, the candidate embeddings of a whole dataset fit in a single UMAP model. The candidates of the ten tomograms represent 204,650 embeddings, fewer than the 400,000 on which UMAP is fitted for one whole tomogram. For a dataset of today's standards, of a few tens to a few hundred tomograms, all the candidates, likely a few million, can therefore be embedded once, after template matching, and projected with a single UMAP (Section 2.4.3).

#### 2.6 Conclusion

TomoTwin embeddings are informative on the in situ tomograms of the benchmark used here, the EMPIAR-10988 DEF dataset: in general, copies of the same complex do fall close together in the embedding space. On such a challenging dataset, however, this is not enough for a user to isolate either ribosomes or FAS when TomoTwin is applied as recommended, to whole tomograms. The target embeddings are a minute fraction of the embeddings of a tomogram (millions with a mask of the region of interest, tens of millions without). They are dispersed over several clumps, and the two targets are intertwined, with or without the mask (Supplementary Figures 6 and 7). Applied only at the positions of the template-matching candidates, the same embeddings form much better-defined regions for both targets (Supplementary Figures 8 and 9). We attribute this to template matching having already reduced the tomogram to a list of relevant positions, each centered on a candidate particle and separated from its neighbors by at least a particle diameter. Most of the background and the off-center and duplicated subvolumes therefore never enter the embedding space. The separation offered by these embeddings is not perfect, but PickyMate already takes this into account: it ranks the candidates for the curator's review, either in the full 32-dimensional embedding space or in the UMAP projection, and it also lets the curator delineate clusters by hand in addition to this ranking. Nor does PickyMate depend on TomoTwin specifically. The embedding model is a replaceable component, and the foundation models for cryo-ET that are now emerging (Stojanovska et al., 2025; Jiang et al., 2025) can be substituted for it and would benefit PickyMate directly. We tested CryoSiam (Stojanovska et al., 2025) in this role and found it to perform worse than TomoTwin on this dataset (Supplementary Note 3). The small size of the embedding set of template-matching candidates (about 10,000 embeddings per tomogram and per target instead of 55.7 million; Supplementary Table 6) also makes it possible to fit a single UMAP projection on the whole dataset. This indicates, for the first time to our knowledge, that the embeddings are mostly coherent across tomograms (Supplementary Figure 10). These two observations, embeddings restricted to permissive template-matching candidates and comparable across the whole dataset, are the basis on which PickyMate is built. What remains is to locate the region of the true particles in this embedding space. PickyMate does so progressively, by ranking the candidates from the curator's own confirmations and rejections and, if desired, from clusters delineated by hand, helped by the template-matching scores, which bring the evident, high-scoring candidates first and make the first confirmations easy.

### Supplementary Note 3: CryoSiam embeddings of template-matching candidates on the EMPIAR-10988 defocus dataset

#### 3.1 Overview

PickyMate does not depend on a particular embedding model. The embeddings of the candidates, whether they come from template matching or from any other engine used for the initial detection, are computed once, by an external pretrained model, and PickyMate ranks the candidates in whatever embedding space it is given. TomoTwin (Rice et al., 2023) is the model used throughout the manuscript, and its embeddings are characterized in Supplementary Note 2. This note repeats the relevant part of that analysis with a second, independently developed model, CryoSiam (Stojanovska et al., 2025), a self-supervised representation model for cryo-ET that is, at the time of writing, a preprint under active development. The purpose is twofold. First, to verify that PickyMate works unchanged with a model whose embeddings are much larger than those of TomoTwin (1,024 dimensions instead of 32), as will likely be the case for the foundation models for cryo-ET that are now emerging (Stojanovska et al., 2025; Jiang et al., 2025). Second, to compare what the two models reveal about the two targets of the EMPIAR-10988 defocus (DEF) dataset (de Teresa-Trueba et al., 2023), ribosomes and fatty acid synthase (FAS), when applied to the same GapStop template-matching candidates (Cruz-León et al., 2024). The question asked is the same as in Supplementary Note 2: how easily could a user isolate the ribosomes and the FAS particles from the embedding space? Section 3.2 lists the data and software, Section 3.3 describes how CryoSiam was applied and presents the projections per tomogram (Section 3.3.2) and for the whole dataset (Section 3.3.3), and Section 3.4 summarizes the comparison with TomoTwin and the behavior of PickyMate with 1,024-dimensional embeddings. In short, CryoSiam embeddings are less informative than TomoTwin embeddings on this dataset, moderately so for ribosomes and markedly so for FAS, whereas PickyMate itself operates in real time regardless of the embedding dimension.

#### 3.2 Data and software

The data are those described in the Overview of the Supplementary Notes and the same as in Supplementary Notes 1 and 2: the ten tomograms of the EMPIAR-10988 DEF dataset, the deposited ground-truth annotations and the GapStop template-matching candidates (104,650 ribosome candidates and 100,000 FAS candidates, i.e. 10,000 per tomogram), of which 19,715 and 253 respectively fall within 10 voxels of a ground-truth annotation, the matching criterion of the DeePiCt study (de Teresa-Trueba et al., 2023) that is applied throughout the manuscript. Unlike TomoTwin, CryoSiam offers a model that embeds coordinates directly, i.e. at the positions picked by another method such as template matching, rather than by scanning the whole tomogram. This is exactly the mode in which PickyMate uses an embedding model (Section 2.4), and it is the only mode considered in this note, so that the two models are compared on identical inputs.

CryoSiam (Stojanovska et al., 2025) was installed from the main branch of its GitHub repository (https://github.com/frosinastojanovska/cryosiam) at the latest commit available at the time of these experiments (commit ece3d22, 28 January 2026), together with the pretrained models released by the developers (version cryosiam_v1.0, https://huggingface.co/frosinastojanovska/cryosiam_v1.0): the denoising model cryosiam_denoising.ckpt and the embedding model simsiam_embeds_denoised_no_masking.ckpt. CryoSiam differs from TomoTwin in two respects that matter here. First, its embeddings are not computed on the raw tomograms: in the workflow of the developers, the tomogram is first denoised with the pretrained CryoSiam denoising model, and the representation model is then applied to the denoised tomogram. We followed this workflow, with the denoising and embedding parameters left at their default values, as recommended in the CryoSiam tutorials at the commit date. Second, each embedding has 1,024 dimensions, against 32 for TomoTwin. The embeddings were reduced to two dimensions with UMAP (McInnes et al., 2018) using the visualization tool of CryoSiam with its default parameters, as described in the CryoSiam tutorial (https://frosinastojanovska.github.io/cryosiam-docs/tutorial/), and the projections were plotted and colored with the same in-house Python scripts as in Supplementary Note 2, so that the figures of the two notes are directly comparable. As in that note, the candidates that match a ground-truth annotation are colored in blue and the others are drawn in gray.

#### 3.3 Embedding the template-matching candidates

##### *3.3.1 Procedure*

In practice, the coordinate-embedding function of CryoSiam (Section 3.2) failed on the candidate lists used here. With about 10,000 candidates per tomogram and per target, the embedding step ran out of memory on our workstation (256 GB of RAM and two NVIDIA GeForce RTX 4090 GPUs with 24 GB each), because the subvolumes of all the coordinates are loaded and embedded at once, without the batching that TomoTwin uses. The function was presumably written for smaller numbers of particles. We therefore made a small modification that embeds the coordinates in batches and otherwise leaves the CryoSiam code unchanged; batching of this kind could easily be added to the function in a future release. The modified script is distributed with PickyMate:

```
PickyMate/tools/cryosiam_embed_picks.py
```

The usage instructions are given in the script itself. One subvolume of $32 \times 32 \times 32$ voxels was extracted at each candidate position of the denoised tomogram and embedded. All other parameters were kept at their default values. The script was applied to the 104,650 ribosome candidates and the 100,000 FAS candidates.

##### *3.3.2 Projections per tomogram*

Supplementary Figures 11 and 12 show, for each tomogram, the UMAP projection of the CryoSiam embeddings of the ribosome candidates (Supplementary Figure 11) and of the FAS candidates (Supplementary Figure 12), fitted separately for each tomogram; the two figures are to be compared with Supplementary Figures 8 and 9, which show the same candidates embedded with TomoTwin. For the ribosomes, the ground-truth candidates are concentrated in one part of the projection of every tomogram, generally one side or one lobe of the point cloud, and the remaining candidates occupy the rest. The region they occupy is, however, larger and less sharply delimited than with TomoTwin: it covers a substantial fraction of the projection, its boundary with the other candidates is diffuse, and in several tomograms (for example TS_026, TS_034 and TS_045) the ground-truth candidates are spread over loosely connected patches with many gray points among them. A user drawing a boundary by hand would thus have to accept many more false positives, or lose more true particles, than with TomoTwin, where the ground-truth ribosomes form a dense, well-defined region at one end of the cloud (Supplementary Figure 8). For FAS, the difference is more marked. The few ground-truth candidates (10 to 53 per tomogram) are scattered over the whole projection, with at most small groups of two or three points in some tomograms (for example TS_029 and TS_030) and no region in which they are concentrated. With TomoTwin, the FAS ground-truth candidates were concentrated along a limited part of the projection and in some tomograms formed an evident cluster. On this dataset, CryoSiam embeddings thus carry little information about FAS. We recall that FAS is the more difficult of the two targets by any measure: it is a scarce (a few dozen particles per tomogram), hollow, low-contrast particle, on which template matching failed in the original study, so that FAS had to be picked manually; the template matching used here recovers a fair share of the ground-truth FAS particles, but FAS remains the harder target (Supplementary Note 1).

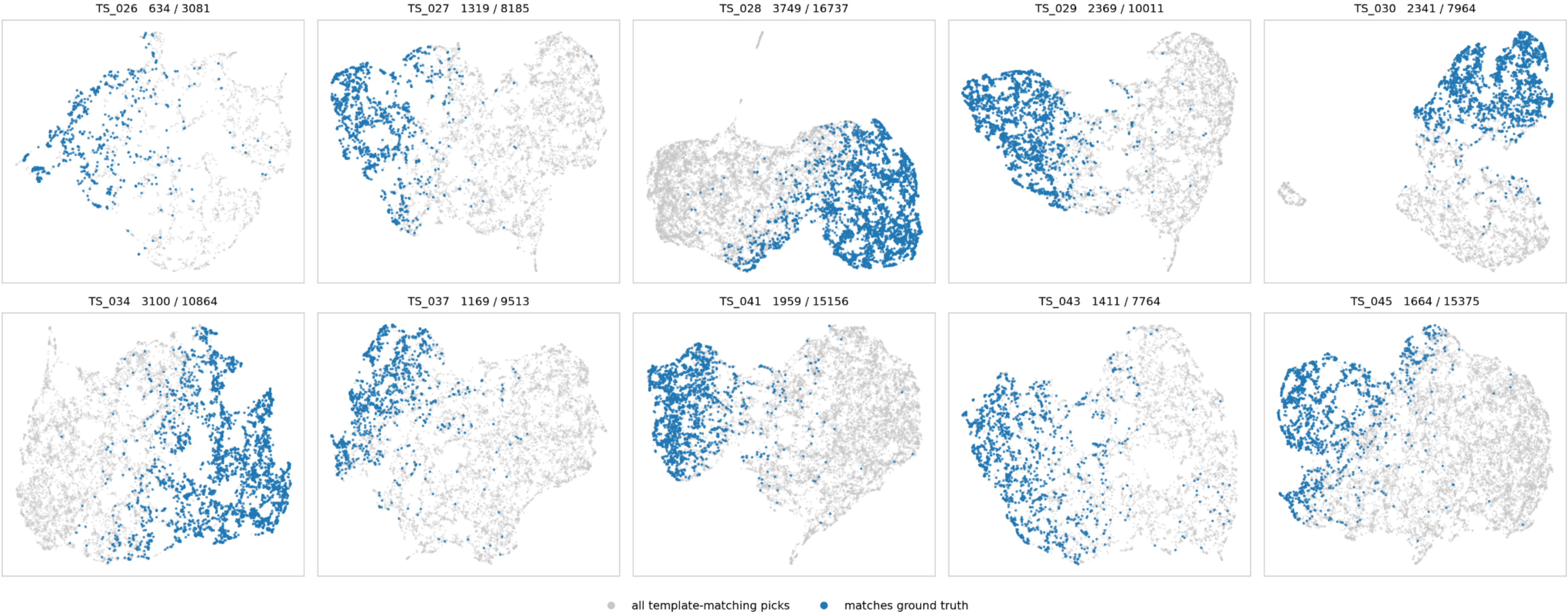

**Supplementary Figure 11.** CryoSiam embeddings of the GapStop template-matching ribosome candidates of the ten tomograms of the EMPIAR-10988 DEF dataset (TS_026 to TS_045), projected per tomogram. Each panel is the UMAP projection, fitted separately for each tomogram, of the 1,024-dimensional embeddings of all the ribosome candidates of that tomogram (gray; the number of candidates is given after the slash in the panel title), with the candidates that match a deposited ground-truth annotation in blue (number before the slash). Because the UMAP is fitted per tomogram, coordinates are comparable only within a panel. Compared with the TomoTwin embeddings of the same candidates (Supplementary Figure 8), the ground-truth ribosomes occupy a larger and more diffuse region.

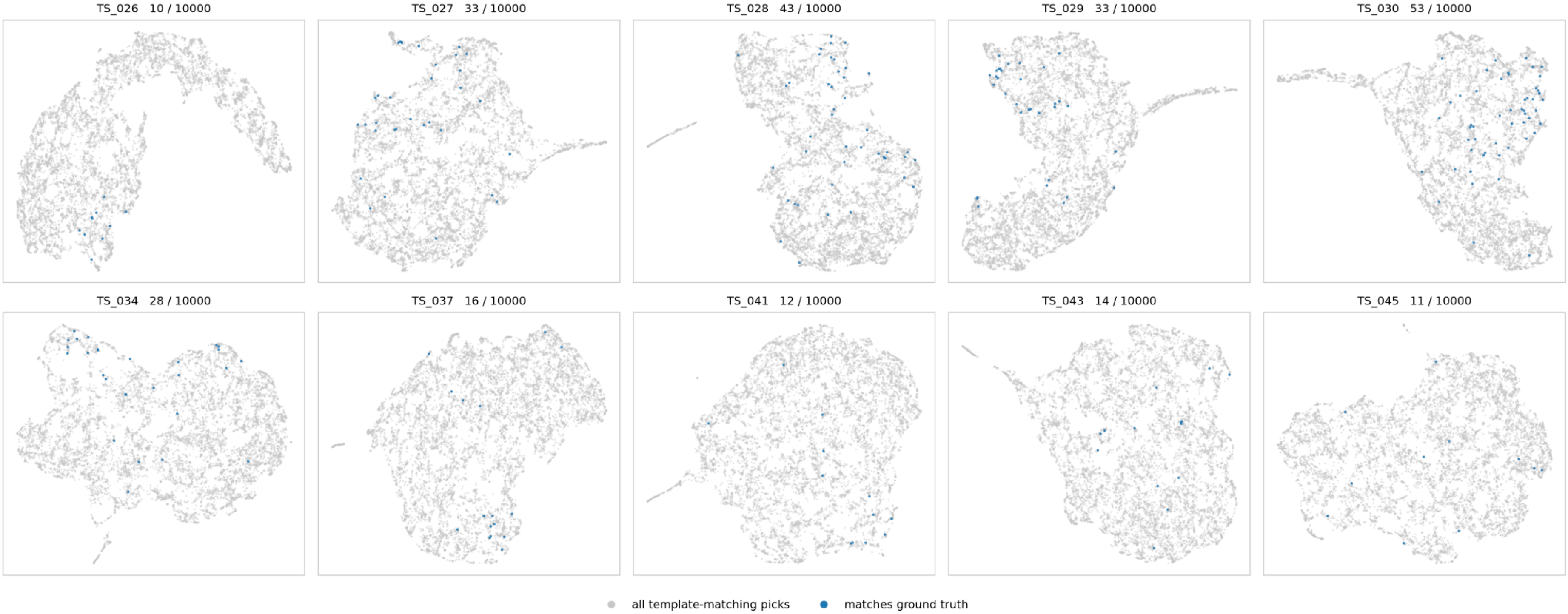

**Supplementary Figure 12.** CryoSiam embeddings of the GapStop template-matching FAS candidates of the ten tomograms of the EMPIAR-10988 DEF dataset (TS_026 to TS_045), projected per tomogram. Each panel is the UMAP projection, fitted separately for each tomogram, of the 1,024-dimensional embeddings of all the FAS candidates of that tomogram (gray; the number of candidates is given after the slash in the panel title), with the candidates that match a deposited ground-truth annotation in blue (number before the slash). Because the UMAP is fitted per tomogram, coordinates are comparable only within a panel. Compared with the TomoTwin embeddings of the same candidates (Supplementary Figure 9), the ground-truth FAS particles are scattered over the whole projection.

##### ***3.3.3 One projection for the whole dataset***

As with TomoTwin, the small number of candidate embeddings (104,650 for ribosomes and 100,000 for FAS, each target being projected separately) allows UMAP to be fitted once on the candidates of all ten tomograms together, with the umap-learn package (McInnes et al., 2018) as in Section 2.4.3. Supplementary Figure 13 shows this dataset-wide projection for the ribosome candidates (top) and the FAS candidates (bottom), colored in three ways: by whether the candidate was confirmed by the curator in PickyMate (green, left), by whether it matches a ground-truth annotation (blue, center) and by the tomogram it comes from (right); Supplementary Figure 10 shows the same three colorings for the TomoTwin embeddings of the same candidates and is the direct point of comparison. The confirmed candidates are those of the curation reported in the main text, which was performed with the TomoTwin embeddings (21,197 confirmed ribosome picks at the time the figure was made; more picks were accepted later in the curation, which does not change the observations below); they are overlaid here on the CryoSiam projection to ask whether the two models agree on where the true particles lie. For the ribosomes, they do: the confirmed and the ground-truth candidates occupy the same region, the lower half of the point cloud. This region is, however, a single broad area rather than the band along one side of the cloud seen with TomoTwin, and its boundary is gradual, the ground-truth candidates thinning out toward the top of the cloud rather than stopping at a clear edge. For FAS, the confirmed and the ground-truth candidates are dispersed over the whole projection and no region stands out, so that the dataset-wide projection is as uninformative for FAS as the per-tomogram projections of Supplementary Figure 12.

The coloring by tomogram (right) gives the second observation. The candidates of the ten tomograms are intermixed over most of the projection, but less thoroughly than with TomoTwin, and some tomogram-specific structure is visible, in particular for FAS, where the protrusions at the upper left of the cloud are dominated by the candidates of one or two tomograms. The fraction of nearest neighbors that come from the same tomogram, computed as in Supplementary Note 2 (proportion of the $k = 15$ nearest neighbors of each candidate in the dataset-wide projection that come from the same tomogram, averaged over all candidates and divided by the proportion expected at random; Pedregosa et al., 2011), is 1.67 times chance for ribosomes and 1.97 times chance for FAS with CryoSiam, against 1.29 and 1.27 times chance with TomoTwin. Among the confirmed candidates alone, it is 1.50 times chance for ribosomes and 1.69 times chance for FAS with CryoSiam, against 1.15 and 1.26 times chance with TomoTwin. The CryoSiam embeddings therefore carry a stronger tomogram-specific component than those of TomoTwin. As with TomoTwin, this component is weaker among the confirmed candidates than among the candidates as a whole, i.e. copies of the same object are more coherent across tomograms than arbitrary tomogram content. For ribosomes, the embeddings thus remain comparable across the dataset and could be used for the collective curation on which PickyMate relies, although with a less favorable ratio of particle-defined to tomogram-defined structure than with TomoTwin; in the benchmarks of Supplementary Note 5, ranking the candidates in the CryoSiam space improved the 3D-TM order less than ranking in the TomoTwin space did. For FAS, the embeddings are not usable for this purpose.

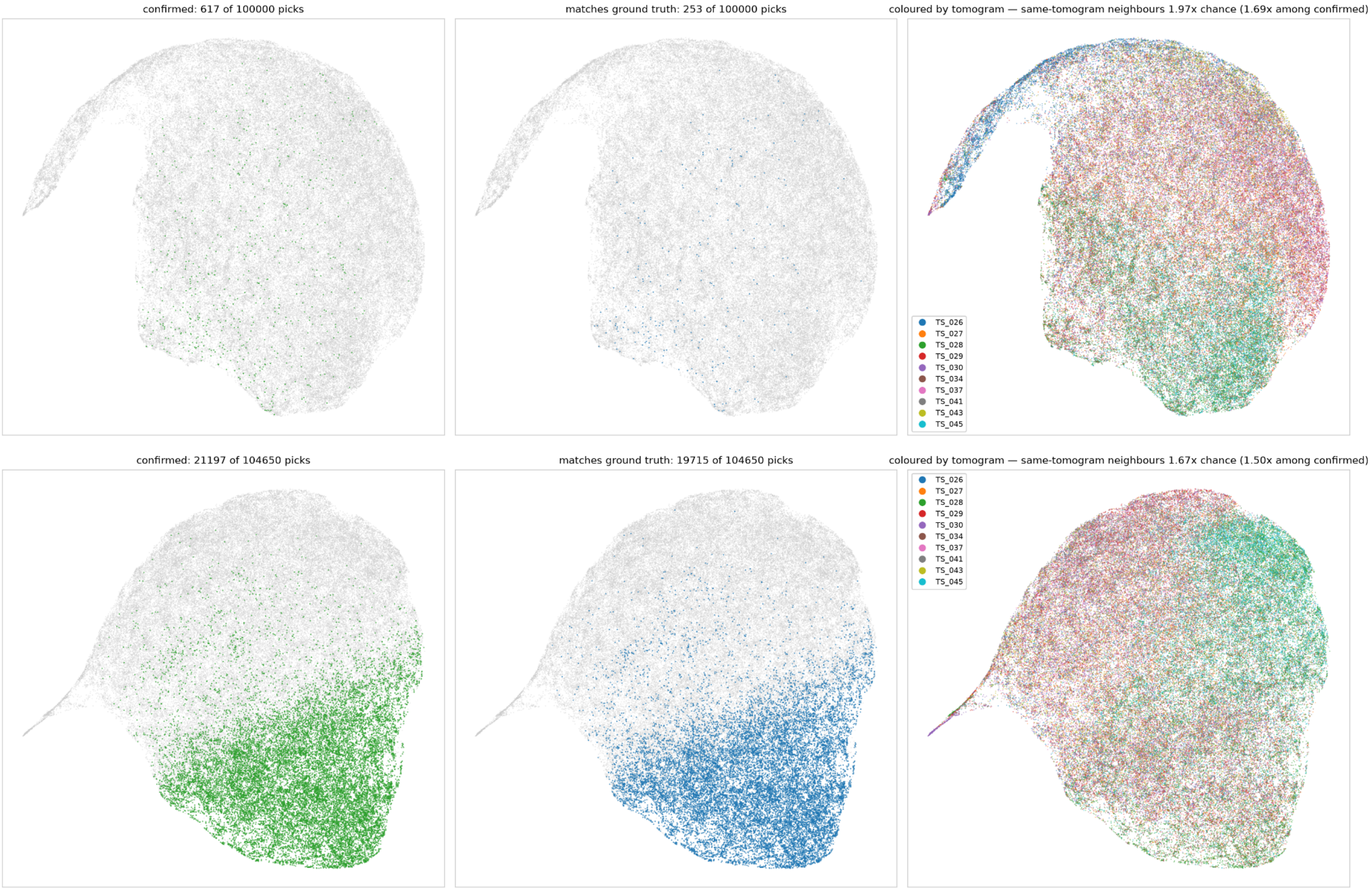

**Supplementary Figure 13.** One UMAP projection fitted on the CryoSiam embeddings of the GapStop template-matching candidates of all ten tomograms of the EMPIAR-10988 DEF dataset together. Top: the 104,650 ribosome candidates; bottom: the 100,000 FAS candidates. Left: candidates confirmed by the curator in PickyMate (green; curation performed with the TomoTwin embeddings, see text). Center: candidates matching a deposited ground-truth annotation (blue; 19,715 ribosomes and 253 FAS). Right: the same projection colored by tomogram of origin. The fraction of nearest neighbors that come from the same tomogram is 1.67 times chance for ribosomes and 1.97 times for FAS (1.50 and 1.69 times among the confirmed candidates), against 1.29 and 1.27 times (1.15 and 1.26) for the TomoTwin embeddings of the same candidates (Supplementary Figure 10).

#### 3.4 Conclusion

On the EMPIAR-10988 DEF dataset, CryoSiam embeddings of the template-matching candidates are somewhat informative for ribosomes, whose ground-truth candidates occupy a consistent region of the embedding space in every tomogram and across the dataset, but this region is broader and less sharply delimited than with TomoTwin (Supplementary Figures 11 to 13). For FAS, the ground-truth candidates are scattered and CryoSiam embeddings are not informative, whereas TomoTwin embeddings concentrate them in a limited part of the projection. The CryoSiam embeddings also carry a stronger tomogram-specific component (1.67 and 1.97 times chance against 1.29 and 1.27 for TomoTwin), although copies of the same object remain more coherent across tomograms than the rest of the candidates. TomoTwin therefore remains the recommended embedding model of PickyMate as of today. This comparison is not a verdict on CryoSiam, a preprint under active development whose models can be expected to improve, as can the foundation models for cryo-ET that are now emerging. The test nevertheless establishes the point for which it was made: the embedding model is a replaceable component of PickyMate. The CryoSiam embeddings, with 1,024 dimensions against 32 for TomoTwin, were loaded into PickyMate. Computing them took about a minute per tomogram, as with TomoTwin, to which CryoSiam adds the denoising of each tomogram, a step that TomoTwin does not require and that took 3 min per tomogram on the same workstation; both steps are performed once, before the interactive session. The on-demand ranking of more than 100,000 candidates by their Mahalanobis distance to the confirmed candidates, which PickyMate computes in the full embedding space (see the main text), was not slowed down by the larger embeddings in our tests and remained in real time. The curator can even switch between the TomoTwin and the CryoSiam embeddings of the same candidate list during a session, the ranking being recomputed in one space or the other. When a model with better embeddings becomes available, whether a new release of CryoSiam or one of the emerging foundation models, PickyMate will be able to use it directly, with the same concept and the same interface.

### Supplementary Note 4: Subtomogram averaging of ribosomes and FAS from EMPIAR-10988

#### 4.1 Overview

This note describes the subtomogram averaging (STA) performed to evaluate the particle picks produced with PickyMate against the deposited ground-truth annotations of the EMPIAR-10988 dataset (de Teresa-Trueba et al., 2023). The procedure consists of two steps. In Step 1 (Supplementary Figure 14), we reproduced the deposited ribosome and fatty acid synthase (FAS) averages from the deposited annotations (here referred to as ground truth, despite some inaccuracies discussed later in this note) and used the resulting ribosome average to refine the tilt-series alignments. In Step 2 (Supplementary Figure 15), we averaged several subsets of the PickyMate picks and of the ground-truth annotations using the refined alignments, so that all subsets are compared under the same conditions. All resolutions reported in this note are gold-standard FSC values (0.143 criterion) computed without masking.

#### 4.2 Data and software

The tilt series, tilt-series alignment matrices, tomograms and the ground-truth annotations of ribosomes and FAS were fetched from the EMPIAR-10988 deposition (de Teresa-Trueba et al., 2023), using all ten tomograms of the DEF dataset (TS_026 to TS_045; see the Overview of the Supplementary Notes). The reconstructed tomograms were used only for particle picking and not for averaging. Of the 366 deposited ground-truth FAS particles, one was removed because it was too close to the edge of the tomogram, so that 365 were used throughout this note. Overall, we followed an approach similar to that of the DeePiCt study (de Teresa-Trueba et al., 2023), which generated this dataset.

All averaging was performed within Scipion (de la Rosa-Trevín et al., 2016) and its tomography extension ScipionTomo (Jiménez de la Morena et al., 2022), through their wrappers for RELION-5.0 (Burt et al., 2024; Kimanius et al., 2024). Unless stated otherwise, all RELION steps were run with the default parameters of RELION-5.0, installed in June 2026 from the latest binaries; since RELION-5.1 has since been released and RELION-5.0 is now stable, we expect any RELION-5.0 installation to behave identically. CTF estimation was performed on the tilt series with CTFFIND4 (Rohou & Grigorieff, 2015). The annotation subsets used in Step 2 (particles in common with the ground truth, new particles and missed particles) were computed with simple in-house scripts adapted from the evaluation scripts of the CryoET Object Identification Kaggle competition (Peck et al., 2026) and from the TomoViz package of ScipionTomo (Jiménez de la Morena et al., 2022).

#### 4.3 Step 1: Reproducing the deposited averages and refining the tilt-series alignments

Step 1 is summarized in Supplementary Figure 14.

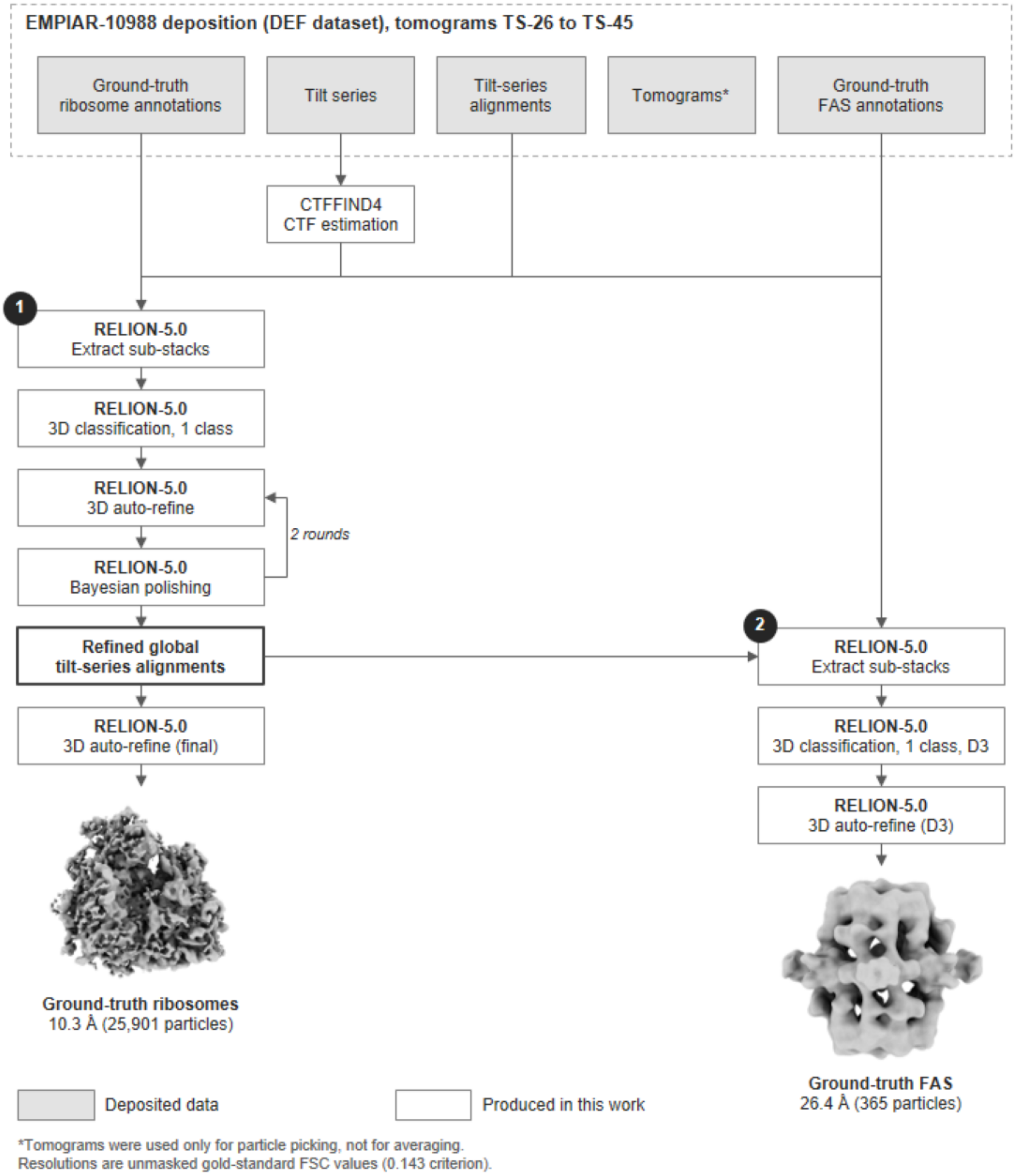

**Supplementary Figure 14.** Step 1: reproducing the deposited ground-truth averages and refining the tilt-series alignments. Tilt series, tilt-series alignments and ground-truth annotations of ribosomes and FAS were taken from the EMPIAR-10988 deposition (gray boxes: deposited data; white boxes: produced in this work). (1) The ground-truth ribosomes were averaged in RELION-5.0 (CTF estimation with CTFFIND4, sub-stack extraction, single-class 3D classification and 3D auto-refinement), and the resulting average was used for two rounds of Bayesian polishing to refine the global tilt-series alignments. (2) The refined alignments were then used to average the ground-truth FAS particles. The resulting ground-truth averages (ribosomes 10.3 Å from 25,901 particles; FAS 26.4 Å from 365 particles; unmasked gold-standard FSC at 0.143) are shown at the end of each branch. Tomograms were used only for particle picking, not for averaging.

##### ***4.3.1 Ribosomes***

The ribosomes were averaged first and the resulting average was used to refine the global tilt-series alignments. The same step was performed in the DeePiCt study before FAS was averaged (de Teresa-Trueba et al., 2023), there using RELION-3 (Zivanov et al., 2018; Bharat & Scheres, 2016) and Warp/M (Tegunov & Cramer, 2019; Tegunov et al., 2021), which also refines local motion fields; here we refined only the global tilt-series alignments, using RELION-5.0, and reached the same (in fact slightly better) resolution despite the simpler approach. Consequently, the FAS average and the averages of every later subset of ribosomes (PickyMate annotations, new particles, missed particles and random subsets used for comparison) all benefit from the refined tilt-series alignments.

The ground-truth ribosome annotations were imported and sub-stacks were extracted from the tilt series with a maximum dose of 50 $e^-/Å^2$ (the current RELION-5 default), without binning (pixel size 3.37 Å), using a box size of 256 pixels for the initial extraction and CTF correction and a cropped box size of 140 pixels. The same cropped box size was used in the DeePiCt study (de Teresa-Trueba et al., 2023).

As a starting reference we used the EMDB entry EMD-43976 (https://www.ebi.ac.uk/emdb/EMD-43976), low-pass filtered to a featureless map at 60 Å resolution, as in the DeePiCt study. A mask was created in RELION by low-pass filtering the map to 50 Å, binarizing it at a gray-level threshold of 0.02, extending (dilating) the binary mask by 3 voxels and adding a soft edge of a further 3 voxels. This produces a mask wide enough not to bias the structure during averaging while still attenuating the contribution of the background. We then ran a single-class 3D classification in RELION for 25 iterations with default parameters and a circular particle mask of 350 Å diameter (wide enough not to crop off-center particles, and consistent with the DeePiCt study). The resulting class average was used as the reference for the subsequent auto-refinement; a global angular search was retained, so the angular and positional assignments were not locked.

Next, we ran a 3D auto-refinement in RELION with the class average low-pass filtered to 30 Å as reference, the same mask as above, and all other parameters at their defaults. The resulting average reached 11 Å (gold-standard FSC, unmasked; 9.5 Å with masking). The DeePiCt study reported this resolution after three rounds of Warp/M refinements (de Teresa-Trueba et al., 2023), so our first-round 11 Å average already matched it. We nevertheless performed two further rounds to refine the global tilt-series alignments. In each round, the auto-refined average and particle set were used to reconstruct the average from the tilt series, the FSC was computed with the RELION post-processing tool, and a round of Bayesian polishing was run, all with the default parameters of RELION-5.0. After the second Bayesian polishing round, and in order to give the FAS averaging and the averaging of all subsets in Step 2 the same starting point, we exported the refined global tilt-series alignments from the RELION star files and ran a final round of auto-refinement. The final ground-truth ribosome average reached 10.3 Å without masking (EMD-100263; Supplementary Figure 14; the FSC curves of all averages reported in this note are shown in Supplementary Figure 16).

##### ***4.3.2 Fatty acid synthase (FAS)***

Using the globally refined tilt-series alignments obtained from the ribosome averaging, sub-stacks of the ground-truth FAS annotations were extracted with a box size of 256 pixels for CTF correction and a cropped box size of 160 pixels (as in the DeePiCt study), and a maximum dose of 100 $e^-/Å^2$. The higher dose limit was chosen because the number of FAS particles is far smaller than that of ribosomes, so the high-tilt images, despite their lower resolution, are useful for recovering the FAS structure, which is in any case expected at low resolution compared with the ribosomes (the FAS average reported in the DeePiCt study reached 27 Å, compared with 11 Å for the ribosomes).

As for the ribosomes, a single-class 3D classification was used to obtain a starting reference, here from the EMDB entry EMD-1623 (https://www.ebi.ac.uk/emdb/EMD-1623), the same starting structure used in the DeePiCt study so that the results are comparable, low-pass filtered to 60 Å, and with D3 symmetry imposed. The mask could not be generated with the same parameters as for the ribosomes because the FAS average is hollow; instead, the template was first binned four times, the mask was generated as before (low-pass filter to 50 Å, binarization at an appropriate threshold of 0.2, 3-voxel extension and 3-voxel soft edge) and then resized to the original pixel size in Xmipp (de la Rosa-Trevín et al., 2013; Strelak et al., 2021). A circular particle mask of 400 Å diameter was used during classification and all subsequent refinements (consistent with the DeePiCt study). The resulting class average was low-pass filtered to 40 Å and used as reference for a 3D auto-refinement at bin 1 with a full angular search and default parameters. The ground-truth FAS average reached 26.4 Å unmasked (FSC = 0.143; EMD-100273), comparable to the 27 Å reported in the DeePiCt study (Supplementary Figure 14; FSC curves in Supplementary Figure 16).

#### 4.4 Step 2: Subtomogram averaging the PickyMate picks against the ground truth

Once the ribosome and FAS picks generated with PickyMate were available, we compared them with the ground truth by STA. The PickyMate picks are manually curated picks obtained from template matching with GapStop (Cruz-León et al., 2024), assisted by TomoTwin embeddings (Rice et al., 2023), inside PickyMate (this work). A PickyMate pick was considered to be in common with the ground truth when it fell within a radius of 10 voxels of a ground-truth annotation, measured at bin 4 (13.48 Å per voxel, the sampling of the deposited tomograms), following the criterion used in the DeePiCt study. Each ground-truth annotation can be matched only once: if several picks fall within the radius of the same annotation, only one of them is counted as in common with the ground truth. Because the tomograms are crowded, ribosomes and FAS are not spherical and the picks are not always centered on the particle, a pick can also fall within the radius of more than one annotation. As a consequence, the counts of common, new and missed particles are not exactly additive (Supplementary Table 7); these marginal discrepancies do not affect the comparisons reported below. From this comparison we defined, for each particle type, the following subsets: (i) all PickyMate picks; (ii) the new particles, i.e. PickyMate picks absent from the ground truth (PickyMate − ground truth); (iii) the missed particles, i.e. ground-truth annotations absent from PickyMate (ground truth − PickyMate); and (iv) random subsets of the ground-truth annotations of the same size as (ii) and (iii), which serve as references for the resolution expected from a given number of particles. The sizes of all subsets are summarized in Supplementary Table 7.

**Supplementary Table 7.** Particle counts and resolutions of all subsets averaged in this note. Resolutions are unmasked gold-standard FSC values (0.143 criterion). Counts of common, new and missed particles are not exactly additive because of the matching procedure described in the text. The EMDB accession codes of the deposited averages are given below the resolutions. No random subset of the same size as the new FAS particles could be drawn, since 390 exceeds the number of ground-truth FAS particles (365).

| Subset | Ribosomes | | FAS | |
|---|---|---|---|---|
| | **Particles** | **Resolution (Å)** | **Particles** | **Resolution (Å)** |
| Ground truth (all deposited annotations) | 25,901 | 10.3<br>EMD-100263 | 365 | 26.4<br>EMD-100273 |
| Template-matching candidates used in PickyMate | 104,650 | – | 100,000 | – |
| PickyMate picks (all accepted) | 21,843 | 10.1<br>EMD-100262 | 617 | 23.2<br>EMD-100272 |
| In common with the ground truth | 17,148 | – | 227 | – |
| New particles (PickyMate − ground truth) | 4,695 | 17.6<br>EMD-100261 | 390 | 26.5<br>EMD-100271 |
| Random ground-truth subset (same size as new particles) | 4,695 | 15.5<br>EMD-100260 | n/a | n/a |
| Missed particles (ground truth − PickyMate) | 7,867 | 18.3<br>EMD-100259 | 139 | 35.7<br>EMD-100270 |
| Random ground-truth subset (same size as missed particles) | 7,867 | 14.0<br>EMD-100258 | 139 | 29.1<br>EMD-100269 |

Each subset was extracted from the tilt series using the refined tilt-series alignments and the CTF estimates from Step 1, with the same box sizes, dose limits, masks and symmetry as the corresponding ground-truth averaging in Step 1, and refined with a single 3D auto-refinement with default parameters and a full angular search, using as reference the same Step 1 class average, low-pass filtered to 30 Å (ribosomes) or 40 Å (FAS) as in Step 1. Because the tilt-series alignments were refined using the ground-truth ribosomes only, every subset is processed under the same, fair conditions, and the ground-truth averages themselves are not favored by the final refinement. Step 2 is summarized in Supplementary Figure 15.

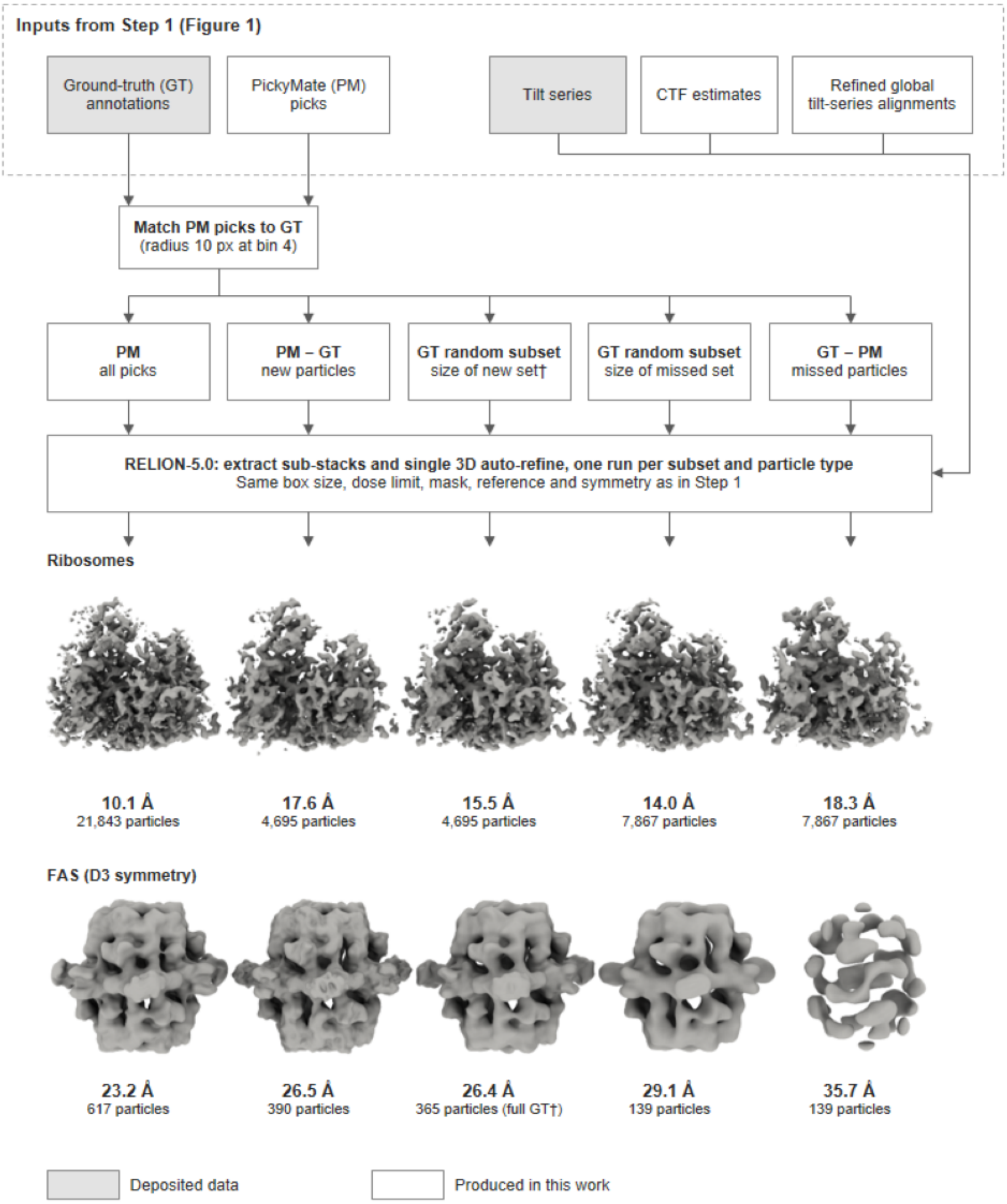

**Supplementary Figure 15.** Step 2: averaging the PickyMate picks against the ground truth. Using the refined tilt-series alignments and CTF estimates from Step 1 (gray boxes: deposited data; white boxes: produced in this work), the PickyMate picks were matched against the ground-truth annotations, and the resulting subsets (full set of PickyMate picks, new particles, missed particles, and random ground-truth subsets of the same size as the new and missed particles) were extracted and refined with a single 3D auto-refinement in RELION-5.0, for both ribosomes and FAS. The resulting averages are shown below the workflow with their particle counts and resolutions (unmasked gold-standard FSC, 0.143 criterion; all values are listed in Supplementary Table 7). For FAS, no random subset of the same size as the new particles could be drawn ($390 > 365$), so the full ground-truth average is shown in its place. The ground-truth averages are shown in Supplementary Figure 14.

##### ***4.4.1 Ribosomes***

For ribosomes, the curator accepted 21,843 particles in PickyMate out of the 104,650 candidates originally found by GapStop template matching (the template-matching step is described in Supplementary Note 1), compared with 25,901 in the ground truth. Of these, 17,148 are in common with the ground truth. The pipeline (GapStop template matching, TomoTwin embeddings and curation in PickyMate) therefore contributed 4,695 new particles, while 7,867 ground-truth particles were missed (Supplementary Table 7; see Section 4.4 for why these counts are not exactly additive). Of the missed particles, 2,556 were among the template-matching candidates but were not accepted by the curator in PickyMate, and 5,311 were not retrieved by template matching at all. The 2,556 candidates were either left unvisited (about 97% of the template-matching candidates were visited; the remaining 2–3% were the most ambiguous to accept or reject) or were rejected by the curator, most likely because their TomoTwin embeddings differed markedly from those of the bulk of the ribosomes and they had received a low template-matching score (the curator had access to both pieces of information in PickyMate and could rank the candidates by either). We averaged the full set of PickyMate picks (21,843), the new particles (4,695) and the missed particles (7,867), together with two random subsets of the ground truth of 4,695 and 7,867 particles, drawn to match the sizes of the new and missed subsets so that each of these can be compared with a ground-truth average obtained from the same number of particles.

The full set of PickyMate picks reached a resolution of 10.1 Å (EMD-100262), slightly better than the 10.3 Å obtained from the full ground truth, despite containing about 16% fewer particles (Supplementary Figure 15; FSC curves in Supplementary Figure 16). The new particles reached 17.6 Å (EMD-100261), compared with 15.5 Å for the random ground-truth subset of the same size (EMD-100260; Supplementary Figure 15). A random subset thus gives a somewhat better average, but the new particles still reach a comparable resolution and a clear ribosome density, indicating that they are predominantly genuine ribosomes (examples of ribosomes absent from the ground truth are shown in Supplementary Figure 17). Some of these are likely challenging particles, including ribosomes with conformational or compositional variability that were missed in the original annotation, and we do not exclude that some false positives were accepted by the curator using the PickyMate pipeline. The missed particles reached 18.3 Å (EMD-100259), compared with 14.0 Å for the random ground-truth subset of the same size (EMD-100258; Supplementary Figure 15). The missed particles still produce a global ribosome shape, but their resolution is substantially worse than that of a random subset, suggesting that they contain a sizeable fraction of false positives and damaged particles. False positives in the ground truth are plausible: the depositors aimed at exhaustive annotations, and when the ground-truth annotations of FAS and ribosomes are overlaid, a few particles are found to be annotated as both FAS and ribosomes (an example is shown in Supplementary Figure 17). Any set of annotations considered as ground truth therefore carries a margin of error. The damaged particles are ribosomes located close to the edges of the lamella, affected by FIB-milling damage or overlapping with ice contamination; an exhaustive curation picks them because they are genuine ribosomes, but they are typically avoided when the aim is STA. The curator using PickyMate avoided many of these damaged particles that are present in the ground truth.

##### ***4.4.2 Fatty acid synthase (FAS)***

For FAS, the curator accepted 617 particles in PickyMate (out of the 100,000 candidates found by template matching), compared with 365 in the ground truth. Of these, 227 are in common with the ground truth, 390 are new particles and 139 ground-truth particles were missed (Supplementary Table 7). We averaged the full set of PickyMate picks (617), the new particles (390) and the missed particles (139), together with a random ground-truth subset of 139 particles. No random subset of the same size as the new particles could be drawn, since 390 exceeds the total number of ground-truth FAS particles.

The full set of PickyMate picks reached 23.2 Å (EMD-100272), better than the 26.4 Å obtained from the ground truth, and the resulting average is visibly better defined (Supplementary Figure 15; FSC curves in Supplementary Figure 16). The 390 new particles alone reached 26.5 Å (EMD-100271), i.e. the same resolution as the complete ground truth with a comparable number of particles, indicating that the new picks are mostly as good as the ground-truth particles. These are challenging particles, often in difficult views, since the easier particles had largely been taken already in the ground truth; despite this, they average to similar resolution. As for the ribosomes, we cannot guarantee that no false positives were accepted among them, since the curation remains a human decision, guided by the template-matching scores and TomoTwin embeddings. The 139 missed particles reached only 35.7 Å (EMD-100270), compared with 29.1 Å for a random ground-truth subset of the same size (EMD-100269; Supplementary Figure 15); their average is poorly defined, if at all, indicating that the missed particles are dominated by false positives in the ground truth and by damaged particles.

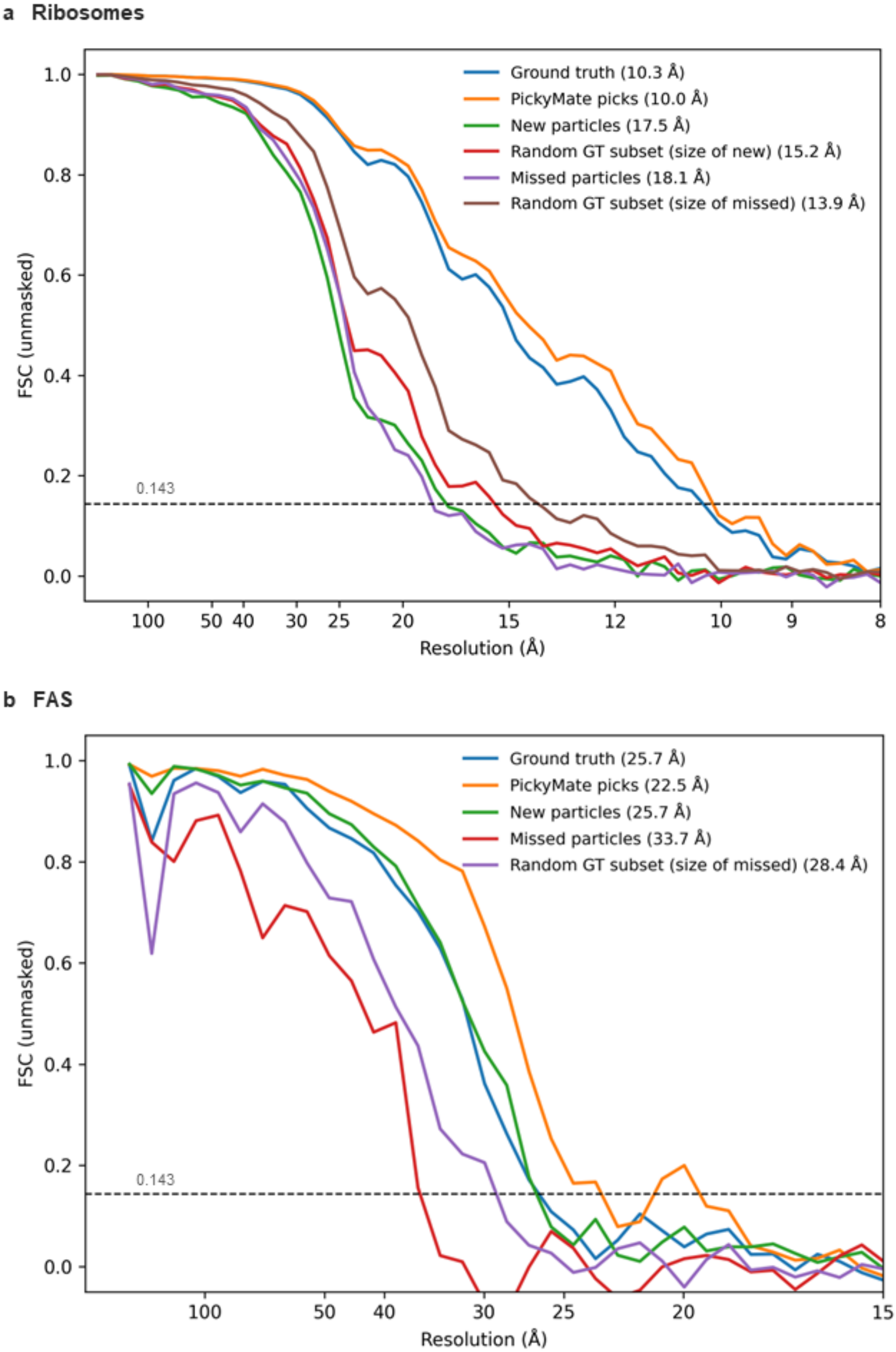

**Supplementary Figure 16.** Gold-standard FSC curves (unmasked) of all averages reported in this note. (a) Ribosomes: full ground truth (10.3 Å), full set of PickyMate picks (10.1 Å), new particles (17.6 Å), random ground-truth subset of 4,695 particles (15.5 Å), missed particles (18.3 Å) and random ground-truth subset of 7,867 particles (14.0 Å). (b) FAS: full ground truth (26.4 Å), full set of PickyMate picks (23.2 Å), new particles (26.5 Å), missed particles (35.7 Å) and random ground-truth subset of 139 particles (29.1 Å). The dashed line marks the 0.143 threshold.

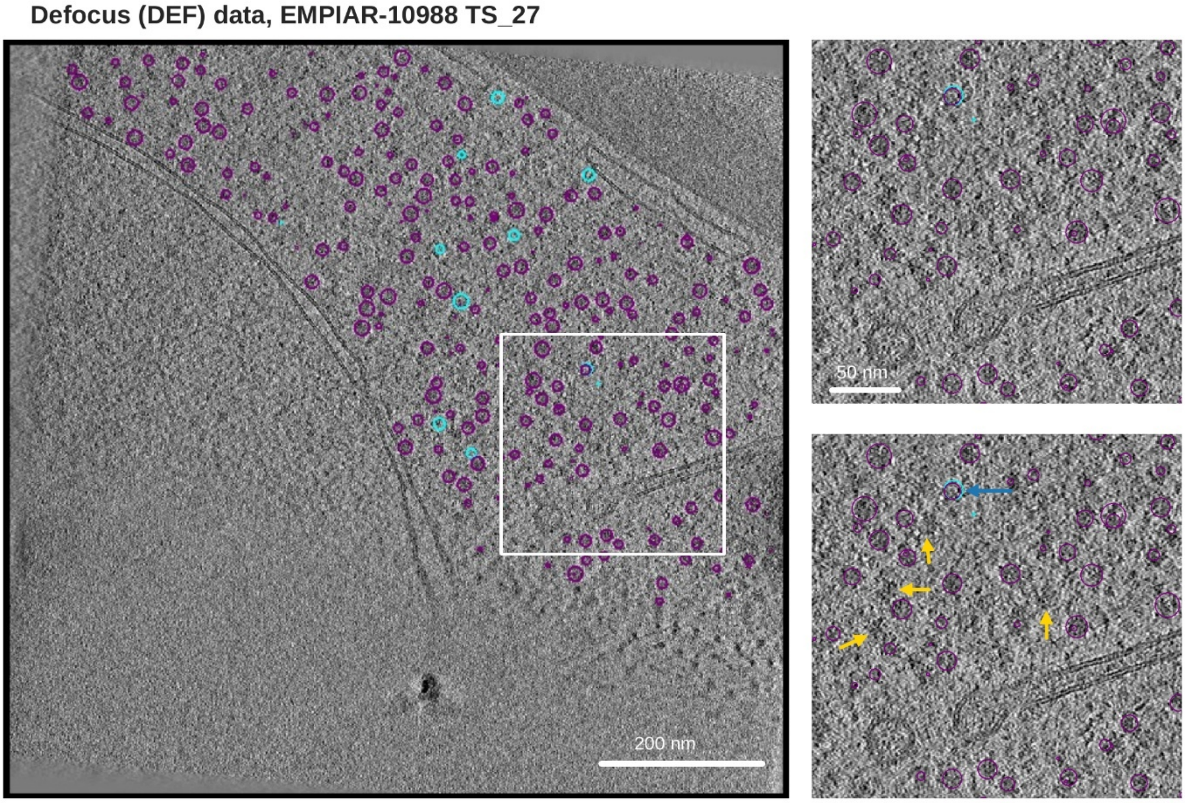

**Supplementary Figure 17.** Examples of ribosomes absent from the ground truth and of a particle annotated as both ribosome and FAS (tomogram TS_027 of the DEF dataset, EMPIAR-10988). Left: tomogram slice with the deposited ground-truth annotations (magenta: ribosomes; cyan: FAS); the white box marks the region enlarged on the right. Right: enlarged region without (top) and with (bottom) markers. Yellow arrows: ribosomes absent from the ground truth. Blue arrow: one particle annotated as both ribosome and FAS.

#### 4.5 Summary

Starting from the deposited data and following the DeePiCt processing scheme with current tools, we reproduced the deposited ground-truth averages (ribosomes 10.3 Å, FAS 26.4 Å, unmasked). Under the same processing conditions, the PickyMate picks reached 10.1 Å for ribosomes with ~16% fewer particles and 23.2 Å for FAS with ~70% more particles. For both particle types, the particles newly picked with PickyMate average to resolutions comparable to those of ground-truth particles, whereas the ground-truth particles missed by PickyMate average markedly worse than random ground-truth subsets of the same size, consistent with them being enriched in challenging and questionable particles. The most striking result is the number of new particles retrieved: 4,695 ribosomes that are absent from the ground truth (18% of the deposited annotations) and 390 FAS particles, i.e. more than the entire deposited FAS ground truth (365), which STA shows to be of comparable quality to the ground-truth annotations.

### Supplementary Note 5: Benchmark of the embedding-guided ranking in PickyMate and of the curation effort it saves on the EMPIAR-10988 defocus dataset

#### 5.1 Overview

Three-dimensional template matching (3D-TM) returns, for every tomogram, a score-ranked candidate list in which the true particles are interspersed with a much larger number of false positives (Supplementary Note 1). PickyMate assists the curation of this list. The curator confirms and rejects candidates in a gallery, which divides the list into three: the confirmed picks, the rejected picks and the unvisited candidates. On request, PickyMate re-ranks the lists by the point-to-set Mahalanobis distance, in the embedding space of a pretrained model, from each candidate to the confirmed picks (the single distance), optionally minus its distance to the rejected picks (the relative distance; see Methods in the main text). When the re-ranking succeeds, the true particles that 3D-TM had buried deep in the list rise to the head of the unvisited list, where the curator confirms them in bulk, and the curation is completed with fewer decisions. The main embeddings used here are those of TomoTwin (Supplementary Note 2). Every experiment is repeated with the embeddings of CryoSiam, a second model that is still under development, so that the trends can be compared between the two models: TomoTwin, with relatively small 32-dimensional embeddings, and CryoSiam, with 1,024-dimensional embeddings (Supplementary Note 3).

This note measures that benefit in three experiments. All three are run on the ribosome candidate lists (Section 5.2). Experiments 1 and 2 concern the curation of one tomogram at a time, where the only picks available are those confirmed and rejected in the tomogram being curated. Experiment 1 (Section 5.3) asks how many confirmed picks a single re-ranking needs before it improves the order of the unvisited candidates, and by how much; it also compares ranking in the full embeddings with ranking in their two-dimensional UMAP projection (Sections 5.3.2 and 5.3.3). Experiment 2 (Section 5.4) asks how many decisions the curator saves when the list is re-ranked repeatedly during the curation, and how often the re-ranking should be requested. Experiment 3 (Section 5.5) concerns the curation of a whole dataset: it asks how well the picks of the tomograms already curated rank the candidates of a tomogram that has not been curated yet.

In all three experiments the curation is simulated rather than performed by a person. A candidate is a true pick when a ground-truth annotation lies within 10 voxels of it (Section 1.2) and a false candidate otherwise. The simulated curator always decides correctly: it confirms every true pick and rejects every false candidate, in the order in which the list presents them. The results therefore describe an ideal curator working on this dataset, within the accuracy of the ground truth: a particle that the ground truth misses counts as a false candidate, and a ground-truth annotation that does not correspond to a particle counts as a true pick (see Supplementary Note 4 on the discussion on the accuracy of the ground truth).

Section 5.2 describes the data, the software and the measures common to the three experiments, Sections 5.3 to 5.5 describe each experiment and its results, and Section 5.6 summarizes the findings (Supplementary Figures 18–24, Supplementary Tables 8–11).

#### 5.2 Data and software

The tomograms, the ground-truth annotations and the cytosol masks of the ten DEF tomograms of EMPIAR-10988 are described in the Overview of the Supplementary Notes. The candidates are the ribosome lists produced with GapStop in Supplementary Note 1: 3,081 to 16,737 candidates per tomogram, of which about one in five is a true pick (Section 1.3.4). The candidates are ranked in the TomoTwin embeddings (32 dimensions, Supplementary Note 2) and in the CryoSiam embeddings (1,024 dimensions, Supplementary Note 3), with the single and with the relative distance.

The cytosol masks serve, as in Supplementary Note 1, to separate the candidates inside the cytoplasm from those outside it. The experiments use them in three ways, which are named as follows throughout this note (Supplementary Figure 18). (i) Complete list: the mask is not used; the whole list is curated, and the candidates outside the cytoplasm count as false candidates like any other (labeled all candidates in the figures and tables). (ii) Cytosol region: the candidates outside the mask are removed before the curation starts, so the list is shorter and holds fewer false candidates (labeled cytosol-masked in the figures). Every experiment is run on the complete list and in the cytosol region. (iii) Region rejected: the candidates outside the mask stay in the list but are rejected in one action before the curation starts, the way a curator clears an area with the Eraser or Select tools of PickyMate; they then serve as rejected picks for the relative distance. This third way is used in Experiments 1 and 2 only. What each way changes for an experiment is explained with the design of that experiment.

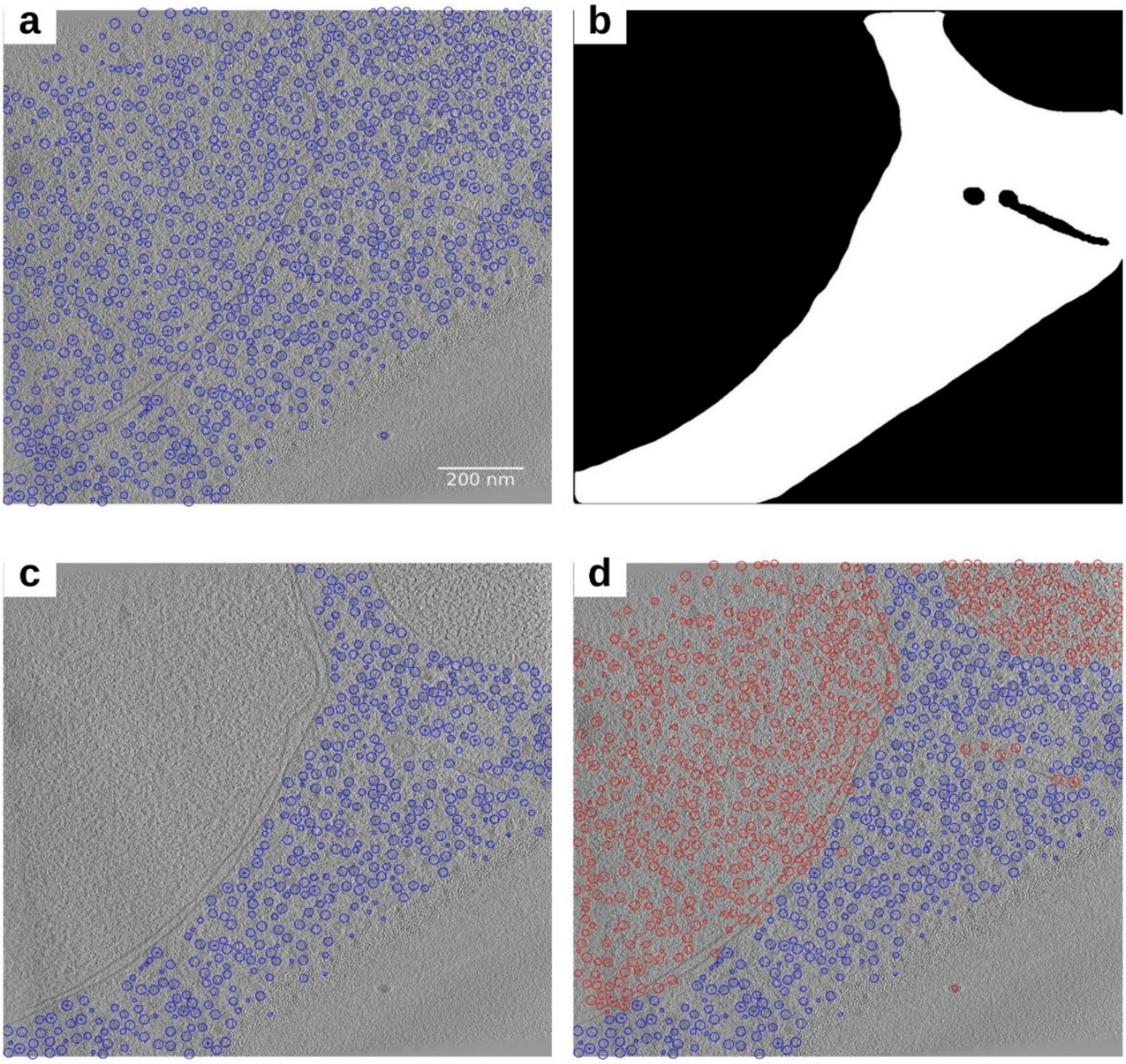

**Supplementary Figure 18.** The three ways in which the cytosol mask enters the experiments. (a) Complete list: a slice of tomogram TS_027 of EMPIAR-10988 with all its candidates (blue circles), inside and outside the cytoplasm; every candidate stays in the list. (b) The deposited cytosol mask of the same tomogram, white inside the cytoplasm. (c) Cytosol-masked list: the candidates outside the mask are removed before the curation starts, so the list is shorter and holds fewer false candidates. (d) Region rejected: the candidates outside the mask stay in the list but are rejected in one action before the curation starts (red circles), the way a curator clears an area with the Eraser or Select tools of PickyMate; they become rejected picks that the relative distance can use from the first request on.

A ranked list is scored by its average precision (AP; see Methods in the main text). The 3D-TM score order of the same list is the reference against which every ranking is measured, and the improvement of a ranking is the percentage change of its AP relative to that reference. Because the question here is how well a list is ordered, the recall is computed against the true picks present in the list being ranked, not against all the ground-truth annotations of the tomogram as in Section 1.5. The AP of the 3D-TM order quoted in this note, about 0.55 for the complete ribosome lists and 0.73 in the cytosol region, is therefore higher than in Section 1.5.

The three experiments are run with the benchmark tools distributed with PickyMate, which call the same ranking functions as the interactive application, so that the experiments can be repeated as they stand and any new embedding model can be benchmarked in the same way.

#### 5.3 Experiment 1: how many confirmed picks one re-ranking needs to improve the list

##### *5.3.1 Design*

Experiment 1 considers one tomogram at a time and a single re-ranking of its candidate list. To measure whether the re-ranking improves the order of the list, the picks from which it is computed must be kept apart from the candidates on which it is evaluated. The candidate list of the tomogram is therefore kept in its 3D-TM score order, best candidate first (highest scoring), and dealt alternately into two halves: the candidates at even positions form the labeling half, in which picks are confirmed and rejected, and the candidates at odd positions form the evaluation half, which is re-ranked from those picks and on which the AP is measured (Extended Data Figure 2a of the main text). Splitting by position rather than at random keeps the 3D-TM score order in both halves, so that they cover the same range of scores.

The labeling half is curated by the simulated curator discussed in Section 5.1: it is examined from the top, each candidate being confirmed if it is a true pick and rejected otherwise, and the examination stops as soon as $N$ picks have been confirmed, with $N$ = 2, 5, 10, 25, 50, 100, 200 and 300. The $N$ confirmed picks form the confirmed list, and every other candidate examined on the way joins the rejected list. Three hundred is the largest value that every tomogram can supply: TS_026 holds about 600 true picks, so its labeling half contains only 324 of them. It is also a number of picks that a curator can realistically confirm in a tomogram holding thousands of candidates. The number of candidates examined to reach $N$ confirmed picks is recorded as the cost of the confirmations, because it differs between tomograms: the cleaner the top of the list, the fewer candidates need to be examined.

The evaluation half is then re-ranked once from these two lists, with the single or with the relative distance, in the TomoTwin or in the CryoSiam embeddings. Each distance needs at least two picks in every list it uses, so the relative distance cannot be formed until two candidates have been rejected. The re-ranked evaluation half is read from the top, its precision is plotted against the fraction of the half that has been read, and its AP is compared with the AP of the same half in 3D-TM score order; the improvement is the percentage change between the two. Unless stated otherwise, every AP and improvement quoted below is a mean over the ten tomograms.

The cytosol mask enters the experiment in the three ways defined in Section 5.2 (Supplementary Figure 18). On the complete list, the mask is not used: the list is split and curated as described, and the candidates outside the cytoplasm stay in both halves, where they count as false candidates like any other. In the cytosol region, the candidates outside the mask are removed before the list is split, which makes both halves shorter and cleaner (the mask removes about half of the candidates in advance: 49% over the ten tomograms, between 25% and 70% depending on the tomogram; Supplementary Table 1). With the region rejected, the complete list is split as before, but before the curation starts every candidate of the labeling half that lies outside the mask is rejected in one action. These candidates become rejected picks (in the labeling half only), so the relative distance has between 668 and 4,908 of them available from the first confirmed pick on, instead of the few that the examination of the top of the list provides; and because they are drawn from the whole region outside the cytoplasm, they are a larger and more representative sample of the false candidates of the tomogram, so the distance to the rejected picks is better estimated from the first re-ranking on. The evaluation half keeps its candidates outside the mask, so the AP is measured on the same candidates as on the complete list. Sections 5.3.2 and 5.3.3 report the results in the TomoTwin and in the CryoSiam embeddings, and compare, for each model, ranking in the full embeddings (from here on, the embeddings for short) with ranking in their UMAP projection.

##### ***5.3.2 Ribosomes, TomoTwin embeddings***

With the single distance on the complete list, a single re-ranking improves the order of the evaluation half once a few tens of picks have been confirmed (Supplementary Table 8; Supplementary Figure 19a). With 2 or 5 confirmed picks the re-ranked order is still below the 3D-TM order (mean AP of 0.144 and 0.512 against 0.556). From 10 confirmed picks the mean AP reaches 0.691, an improvement of 24%, and 9 of the 10 tomograms improve. From 25 confirmed picks on, every tomogram improves over its 3D-TM order: the mean AP is 0.755 at 25 and 0.781 at 50, and from 100 on the curve is flat at about 0.79, with small fluctuations that reflect the limited accuracy of the template matching and of the embeddings. The confirmations are cheap: reaching 10 confirmed picks takes 19 examined candidates in the median tomogram (11 to 58, depending on how clean the top of its list is) for an improvement of 24%; 50 confirmed picks take 70 examined candidates for an improvement of 41%, and 300 take 423 for the same 41%.

### a Complete list (all candidates)

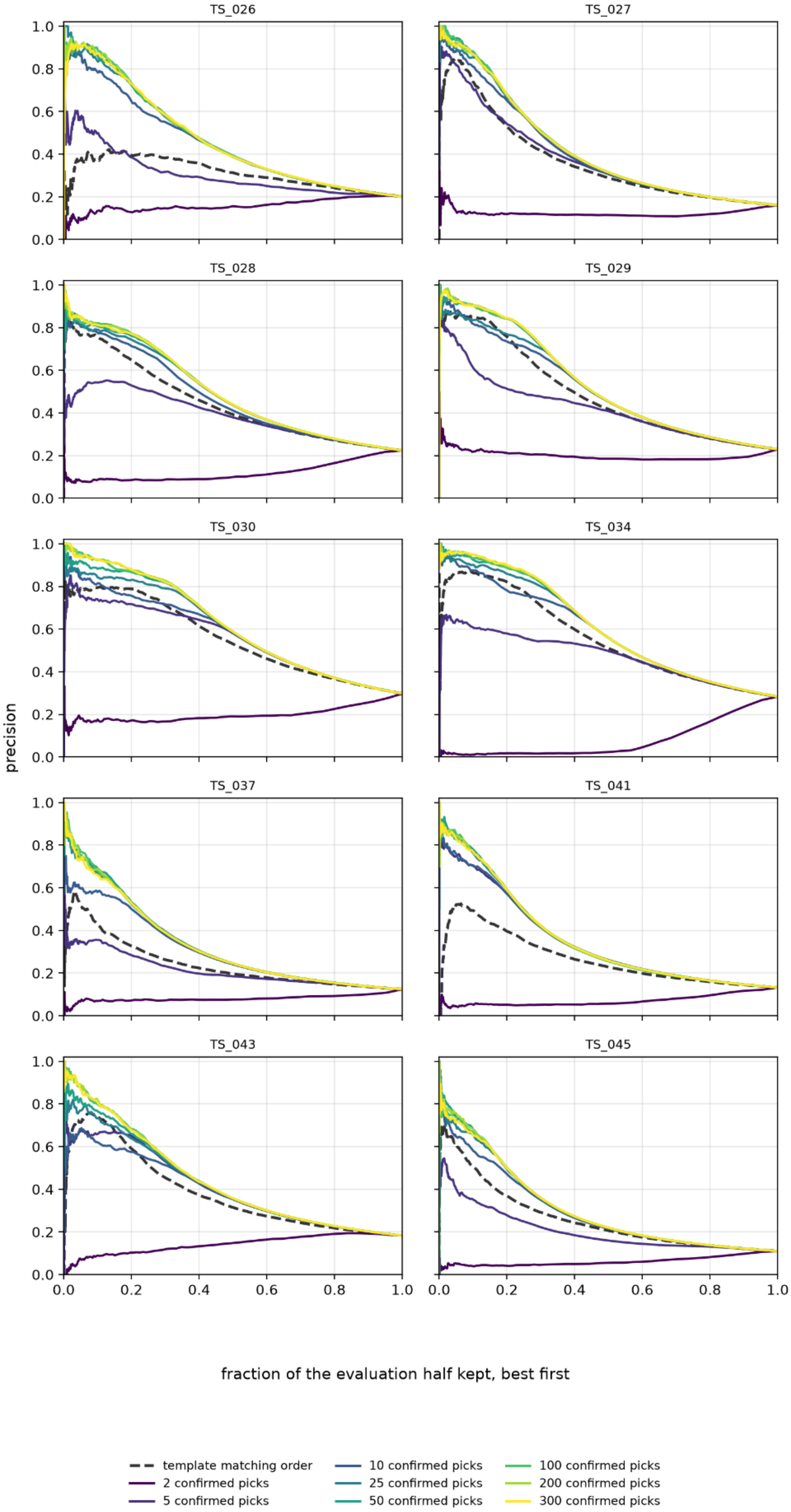

### b Cytosol region

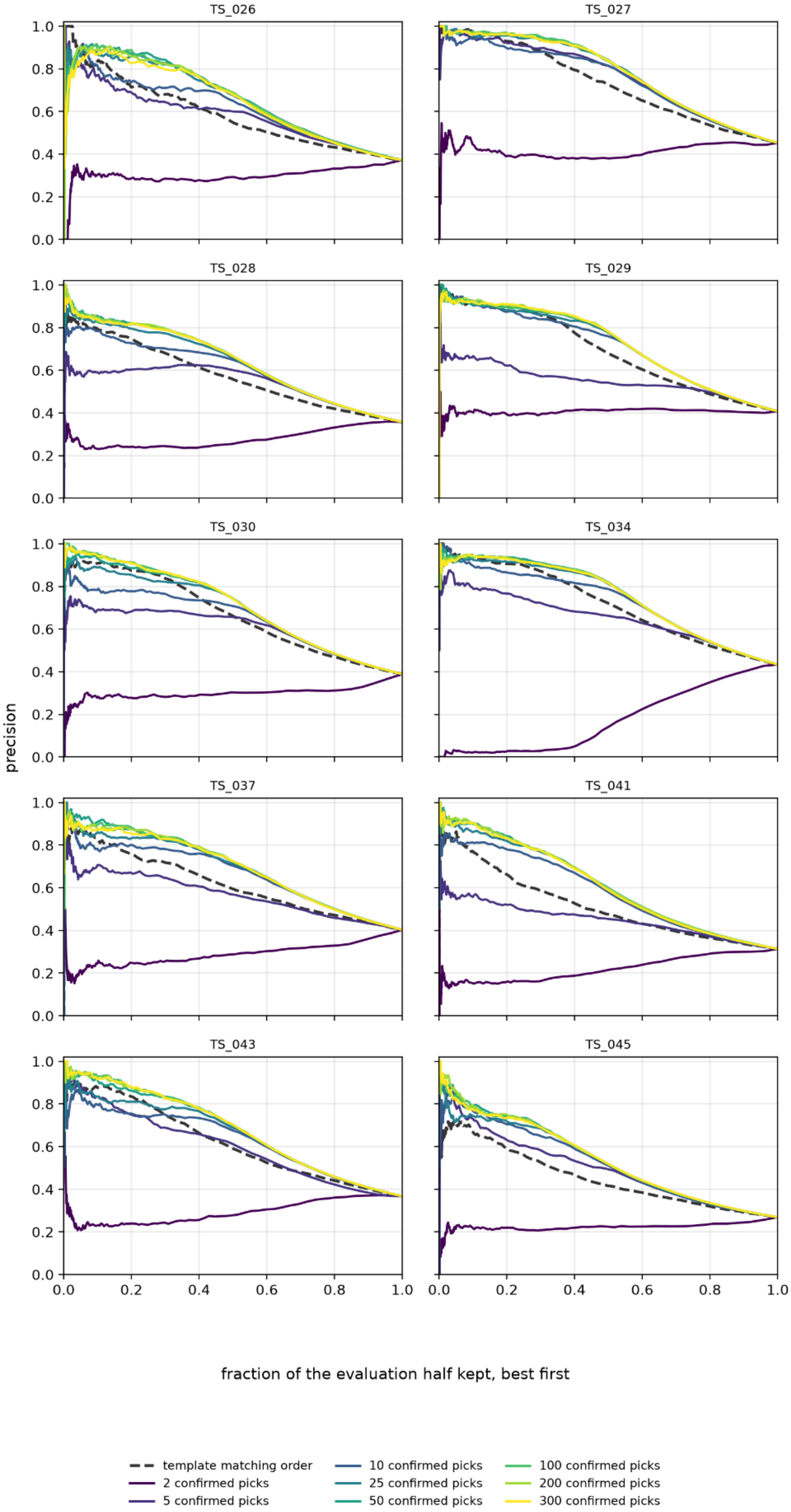

### c Region rejected

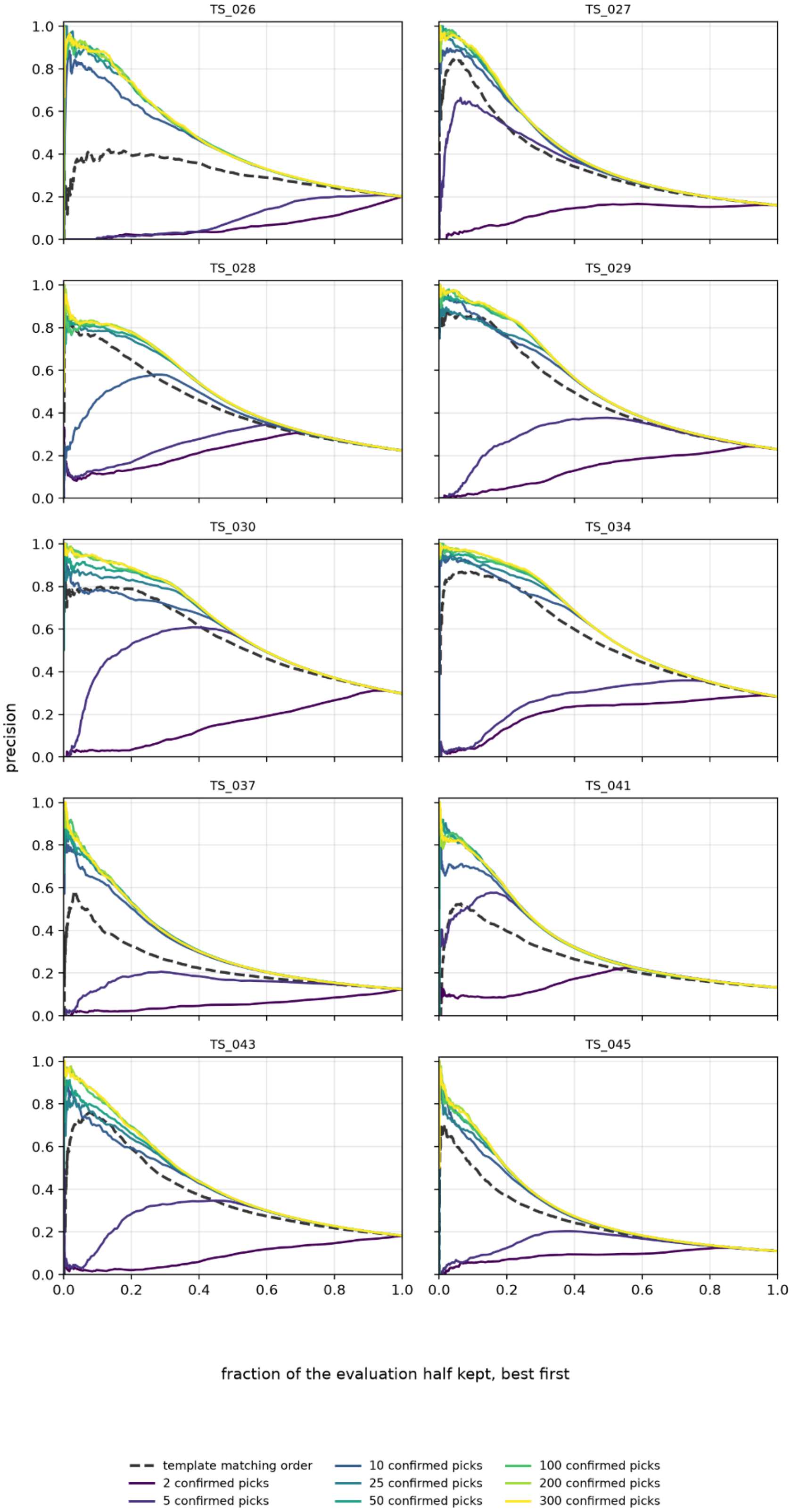

**Supplementary Figure 19.** Precision of the re-ranked evaluation half under the three uses of the cytosol mask (Experiment 1, ribosomes, TomoTwin embeddings). Precision against the fraction of the half read, best candidates first, with one panel per tomogram. (a) Complete list (all candidates): the half is ranked by the single distance to 2, 5, 10, 25, 50, 100, 200 and 300 confirmed picks in the 32-

dimensional TomoTwin embeddings. (b) Cytosol region: as (a), with the candidates outside the cytosol mask removed before the list is split. (c) Region rejected: the complete list is kept, but the candidates of the labeling half outside the cytosol mask are rejected in one action before the curation starts, so that between 668 and 4,908 rejected picks are available from the first request on, and the half is ranked by the relative distance from the same numbers of confirmed picks. In every panel the dashed curve is the 3D-TM order of the same half, labeled 'template matching order' in the legend.

In the cytosol region, the AP is higher both before and after the re-ranking (Supplementary Table 8; Supplementary Figure 19b). The 3D-TM order is already more precise there, with a mean AP of 0.730, and the single distance lifts it to 0.847 at 50 confirmed picks, where it stays. The improvement is therefore smaller, 16% at 50 picks against 41% on the complete list, although the absolute AP is higher. The confirmations cost less and nearly the same in every tomogram, because the region contains few false candidates.

The relative distance, which also uses the rejected picks, is weaker than the single distance in this experiment and declines beyond 50 confirmed picks (Supplementary Table 8; Supplementary Figure 20). On the complete list it is well below the single distance up to 10 confirmed picks, approaches it at 25 and 50 confirmed picks (0.710 at 50), then falls back to about 0.6 from 100 confirmed picks on, where only 5 to 7 tomograms still improve. In the cytosol region the same pattern is stronger. There, the first candidates examined are almost all true picks, so the rejected list stays empty for a while and the relative distance cannot be formed at all in most tomograms before 25 confirmed picks. Where it exists it performs well at first, 0.848 at 50 picks, then declines to 0.601 at 300, below the 3D-TM order. This decline is a property of the curation of a single tomogram from scratch, in which the few rejected picks come from the top of one list only; rejecting all the region outside of the mask or pooling the picks of several tomograms removes it, as Experiment 3 shows (Section 5.5).

With the region rejected, the relative distance becomes the stronger of the two distances (Supplementary Table 8; Supplementary Figure 19c). Once the candidates outside the cytosol region have been rejected in one action, the relative distance follows the single distance closely up to 50 confirmed picks and overtakes it afterwards, reaching 0.804 at 200 and 300 confirmed picks, an improvement of 45% over the 3D-TM order with all 10 tomograms improved. This is the largest improvement of the experiment, and it is obtained from a single clearing action that uses information that can be made available before the curation begins.

PickyMate can also rank the candidates in the two-dimensional UMAP projection of the embeddings fitted on each tomogram (Sections 2.4.2 and 3.3.2), which is also the view in which a curator can delineate candidates by eyethere, the distances are computed on the two coordinates. The question of which space to rank in matters most while the picks are few, where the covariance of a 32- or 1,024-dimensional embedding is still rank deficient: with 2 confirmed picks it has rank one, with 10 it has rank nine. The two spaces are therefore compared under the same protocol, only the space in which the distance is computed being changed (Supplementary Table 8; Supplementary Figure 20). The UMAP projection is the better space while the confirmed picks are very few, and only then. With the single distance on the complete list, the UMAP projection of the TomoTwin embeddings gives a mean AP of 0.294 at 2 confirmed picks and 0.568 at 5, against 0.144 and 0.512 in the embeddings themselves; at 5 confirmed picks the UMAP projection is already above the 3D-TM order while the embeddings are still below it. From 10 confirmed picks the order reverses and never reverses back: 0.691 against 0.595, and 0.785 against 0.602 at 300. In the cytosol region the same reversal occurs at the same place, 0.443 against 0.311 at 2 confirmed picks and 0.776 against 0.721 at 10.

Rejecting the region raises both spaces. With the region rejected, the UMAP projection of the TomoTwin embeddings reaches 0.535 at 2 confirmed picks, where the embeddings give 0.155, and the embeddings take the lead at 10, 0.685 against 0.661, rising to 0.804 at 300. The rejected picks supplied by the clearing action are what allow the relative distance to be formed from the first request on, in both spaces.

Supplementary Figure 20 shows the spread over the tomograms behind the means of Supplementary Table 8, for every condition and against the number of confirmed picks, with the 3D-TM order of the same lists as reference; the number of confirmed picks at which each condition rises above the 3D-TM order can be read directly from it. The CryoSiam results of the next section and the UMAP projections of both models are included for comparison.

**Supplementary Table 8.** How many confirmed picks one re-ranking needs, and in which space (Experiment 1, ribosomes). Mean AP of the re-ranked evaluation half against the number of confirmed picks, in the embeddings of each model and in their two-dimensional UMAP projection fitted per tomogram, under the five conditions of Supplementary Figure 20. Each cell gives the mean AP over the ten tomograms and, in parentheses, the mean improvement over the 3D-TM order of the same halves (0.556 on the complete list, labeled all candidates, and 0.730 in the cytosol region), followed by the number of tomograms that improve out of those in which the distance can be formed. The relative distance needs at least two rejected picks, which the smallest numbers of confirmed picks do not always provide (—, not formed in any tomogram). Reaching 2, 5, 10, 25, 50, 100, 200 and 300 confirmed picks costs 5, 11, 19, 38, 70, 135, 266 and 423 examined candidates in the median tomogram on the complete list (ranges 3–39, 6–50, 11–58, 29–93, 57–141, 114–241, 227–534 and 336–1,111), and 2, 5, 11, 28, 56, 113, 237 and 356 in the cytosol region, where the cost is nearly the same in every tomogram.

| Confirmed picks | Single, all candidates | Single, cytosol region | Relative, all candidates | Relative, cytosol region | Relative, region rejected |
| --- | --- | --- | --- | --- | --- |
| **TomoTwin embeddings** | | | | | |
| 2 | 0.144 (−74%; 0/10) | 0.311 (−57%; 0/10) | 0.236 (−57%; 0/8) | — | 0.155 (−72%; 0/10) |
| 5 | 0.512 (−8%; 4/10) | 0.658 (−10%; 2/10) | 0.327 (−41%; 0/9) | — | 0.314 (−43%; 1/10) |
| 10 | 0.691 (+24%; 9/10) | 0.776 (+6%; 9/10) | 0.365 (−34%; 1/9) | 0.793 (+9%; 2/2) | 0.685 (+23%; 9/10) |
| 25 | 0.755 (+36%; 10/10) | 0.822 (+13%; 10/10) | 0.706 (+27%; 10/10) | 0.816 (+12%; 9/9) | 0.756 (+36%; 10/10) |
| 50 | 0.781 (+41%; 10/10) | 0.847 (+16%; 10/10) | 0.710 (+28%; 9/10) | 0.848 (+16%; 10/10) | 0.785 (+41%; 10/10) |
| 100 | 0.791 (+42%; 10/10) | 0.847 (+16%; 10/10) | 0.558 (+0%; 5/10) | 0.713 (−2%; 7/10) | 0.799 (+44%; 10/10) |
| 200 | 0.791 (+42%; 10/10) | 0.847 (+16%; 10/10) | 0.610 (+10%; 6/10) | 0.681 (−7%; 5/10) | 0.804 (+45%; 10/10) |
| 300 | 0.785 (+41%; 10/10) | 0.841 (+15%; 10/10) | 0.625 (+12%; 7/10) | 0.601 (−18%; 4/10) | 0.804 (+45%; 10/10) |
| **TomoTwin UMAP** | | | | | |
| 2 | 0.294 (−47%; 1/10) | 0.443 (−39%; 1/10) | 0.148 (−73%; 0/8) | — | 0.535 (−4%; 4/10) |
| 5 | 0.568 (+2%; 5/10) | 0.686 (−6%; 6/10) | 0.227 (−59%; 1/9) | — | 0.639 (+15%; 8/10) |
| 10 | 0.595 (+7%; 5/10) | 0.721 (−1%; 5/10) | 0.314 (−44%; 3/9) | 0.424 (−42%; 0/2) | 0.661 (+19%; 8/10) |
| 25 | 0.605 (+9%; 5/10) | 0.737 (+1%; 6/10) | 0.320 (−42%; 4/10) | 0.445 (−39%; 2/9) | 0.662 (+19%; 8/10) |
| 50 | 0.616 (+11%; 5/10) | 0.735 (+1%; 6/10) | 0.424 (−24%; 4/10) | 0.568 (−22%; 4/10) | 0.672 (+21%; 9/10) |

| | | | | | |
|---|---|---|---|---|---|
| 100 | 0.619 (+11%; 5/10) | 0.736 (+1%; 6/10) | 0.536 (−4%; 4/10) | 0.606 (−17%; 6/10) | 0.675 (+21%; 9/10) |
| 200 | 0.615 (+11%; 6/10) | 0.739 (+1%; 6/10) | 0.640 (+15%; 6/10) | 0.788 (+8%; 10/10) | 0.681 (+22%; 9/10) |
| 300 | 0.602 (+8%; 5/10) | 0.734 (+1%; 6/10) | 0.650 (+17%; 7/10) | 0.777 (+7%; 8/10) | 0.669 (+20%; 9/10) |
| **CryoSiam embeddings** | | | | | |
| 2 | 0.203 (−63%; 1/10) | 0.395 (−46%; 0/10) | 0.119 (−79%; 0/8) | — | 0.547 (−2%; 5/10) |
| 5 | 0.525 (−6%; 5/10) | 0.656 (−10%; 2/10) | 0.262 (−53%; 1/9) | — | 0.560 (+1%; 5/10) |
| 10 | 0.480 (−14%; 5/10) | 0.631 (−14%; 3/10) | 0.344 (−38%; 1/9) | 0.475 (−35%; 0/2) | 0.590 (+6%; 7/10) |
| 25 | 0.588 (+6%; 6/10) | 0.683 (−6%; 3/10) | 0.442 (−21%; 2/10) | 0.640 (−12%; 2/9) | 0.616 (+11%; 9/10) |
| 50 | 0.614 (+10%; 7/10) | 0.706 (−3%; 2/10) | 0.576 (+4%; 5/10) | 0.725 (−1%; 4/10) | 0.658 (+18%; 9/10) |
| 100 | 0.611 (+10%; 5/10) | 0.707 (−3%; 3/10) | 0.618 (+11%; 7/10) | 0.740 (+1%; 4/10) | 0.680 (+22%; 9/10) |
| 200 | 0.618 (+11%; 6/10) | 0.721 (−1%; 3/10) | 0.653 (+17%; 7/10) | 0.758 (+4%; 5/10) | 0.713 (+28%; 10/10) |
| 300 | 0.620 (+12%; 6/10) | 0.718 (−2%; 3/10) | 0.675 (+21%; 8/10) | 0.791 (+8%; 8/10) | 0.731 (+32%; 10/10) |
| **CryoSiam UMAP** | | | | | |
| 2 | 0.382 (−31%; 3/10) | 0.533 (−27%; 1/10) | 0.153 (−72%; 0/8) | — | 0.660 (+19%; 8/10) |
| 5 | 0.604 (+9%; 8/10) | 0.740 (+1%; 8/10) | 0.408 (−27%; 5/9) | — | 0.681 (+23%; 9/10) |
| 10 | 0.600 (+8%; 7/10) | 0.729 (−0%; 6/10) | 0.367 (−34%; 3/9) | 0.869 (+19%; 2/2) | 0.706 (+27%; 10/10) |
| 25 | 0.606 (+9%; 7/10) | 0.728 (−0%; 5/10) | 0.444 (−20%; 6/10) | 0.629 (−14%; 4/9) | 0.723 (+30%; 10/10) |
| 50 | 0.622 (+12%; 8/10) | 0.739 (+1%; 5/10) | 0.551 (−1%; 8/10) | 0.707 (−3%; 7/10) | 0.729 (+31%; 10/10) |
| 100 | 0.626 (+13%; 8/10) | 0.740 (+1%; 6/10) | 0.635 (+14%; 9/10) | 0.723 (−1%; 7/10) | 0.729 (+31%; 10/10) |
| 200 | 0.624 (+12%; 8/10) | 0.743 (+2%; 6/10) | 0.671 (+21%; 9/10) | 0.831 (+14%; 9/10) | 0.731 (+32%; 10/10) |
| 300 | 0.619 (+11%; 8/10) | 0.736 (+1%; 6/10) | 0.713 (+28%; 10/10) | 0.832 (+14%; 10/10) | 0.730 (+31%; 10/10) |

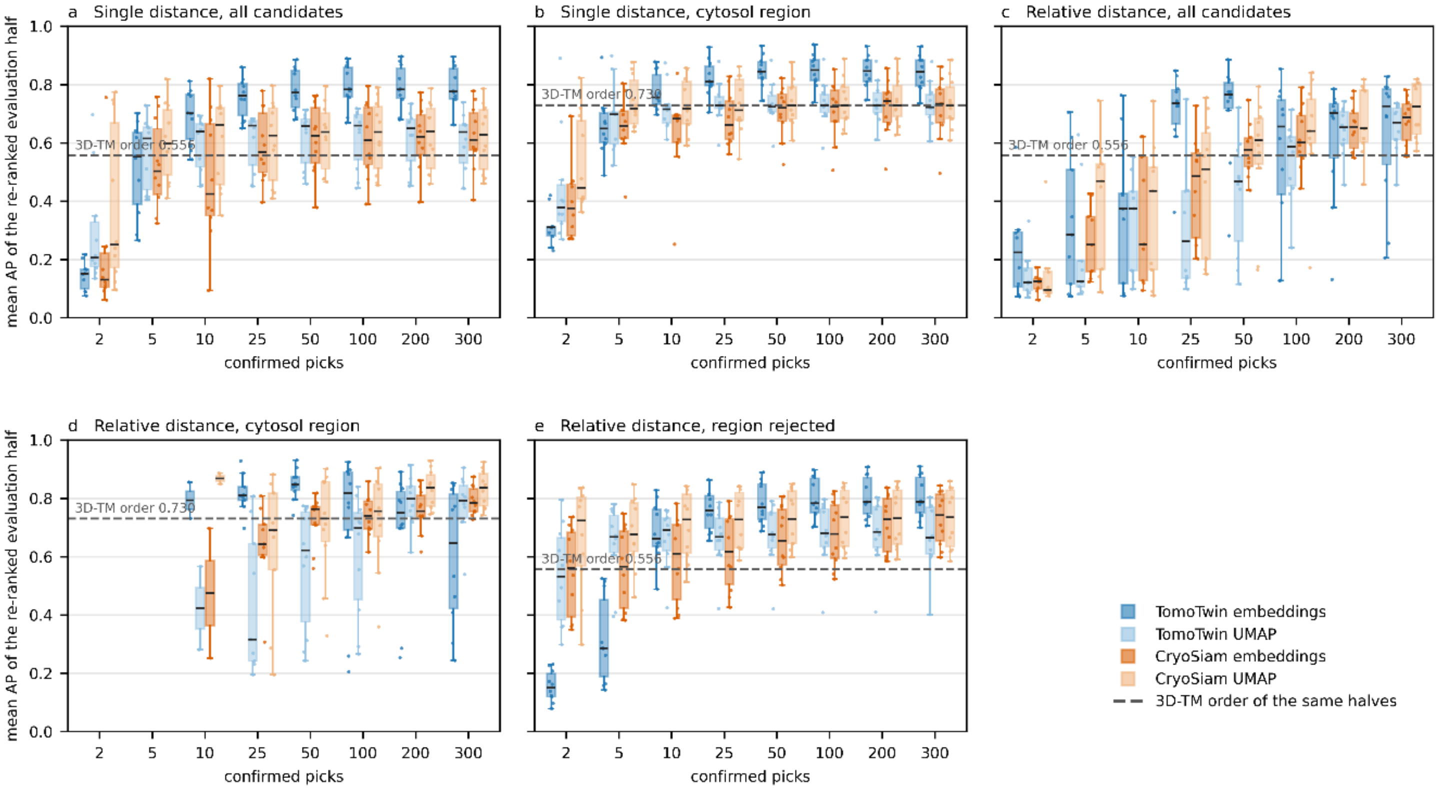

**Supplementary Figure 20.** How many confirmed picks one re-ranking needs, and in which space (Experiment 1, ribosomes). Mean AP of the re-ranked evaluation half against the number of confirmed picks, under the five conditions of Experiment 1: the single distance on the complete list (a) and in the cytosol region (b), the relative distance on the complete list (c) and in the cytosol region (d), and the relative distance with the region rejected (e). That last condition keeps the complete list, so it has no cytosol-region panel. Dark blue, the 32-dimensional TomoTwin embeddings; light blue, their two-dimensional UMAP projection fitted per tomogram; dark orange, the 1,024-dimensional CryoSiam embeddings; light orange, their UMAP projection. Each box covers the tomograms in which the distance can be formed, with the median as the horizontal line and the individual values drawn beside it; the dashed line is the 3D-TM order of the same halves, 0.556 on the complete list and 0.730 in the cytosol region. A box is drawn only where the distance can be formed: on the complete list the relative distance rests on 8, 9 and 9 tomograms at 2, 5 and 10 confirmed picks and on all 10 from 25 on; in the cytosol region it rests on 2 and 9 tomograms at 10 and 25 confirmed picks and on all 10 from 50 on. The means drawn are those of Supplementary Table 8.

##### ***5.3.3 Ribosomes, CryoSiam embeddings***

The 1,024-dimensional CryoSiam embeddings rank the candidates less well than the TomoTwin embeddings from 10 confirmed picks on (Supplementary Table 8; Supplementary Figure 20). With the single distance on the complete list, the mean AP rises only to 0.620 at 300 confirmed picks, against 0.556 for the 3D-TM order, with 6 of the 10 tomograms improving. The same ranking in the TomoTwin embeddings reaches 0.691 at 10 confirmed picks and improves 9 tomograms, so the difference is not a matter of how many picks the curator supplies, at least within the range explored here (2 to 300 confirmed picks). In the cytosol region, the single distance does not reach the 3D-TM order at all (0.718 at 300 confirmed picks against 0.730).

The relative distance is again weaker than the single distance while the rejected picks are few, but, unlike in the TomoTwin embeddings, it does not decline afterwards (Supplementary Table 8). On the complete list it passes the 3D-TM order at 50 confirmed picks and reaches 0.675 at 300, above the single distance, with 8 of the 10 tomograms improving. In the cytosol region it passes the 3D-TM order at 100 confirmed picks and reaches 0.791 at 300, again above the single distance.

Rejecting the region instead of removing it helps these embeddings most (Supplementary Table 8; Supplementary Figure 20). With the region rejected, the relative distance is close to the 3D-TM order from 2 confirmed picks on, where every other CryoSiam condition is far below it, and reaches 0.731 at 300, an improvement of 32% with all 10 tomograms improved. This is the only CryoSiam condition that improves every tomogram, and it remains below the 0.804 that the TomoTwin embeddings reach under the same condition.

#### 5.4 Experiment 2: how often the list should be re-ranked during the curation

##### ***5.4.1 Design***

Experiment 2 again considers one tomogram at a time, but now follows the curation of its complete candidate list from beginning to end (Extended Data Figure 2b of the main text). As confirmations and rejections accumulate, the unvisited candidates can be re-ranked repeatedly from the decisions already taken. Each re-ranking costs the curator one decision, and a proposed order that is discarded because its first run contains fewer than two true picks (the acceptance rule is given below) costs a second decision to undo it. The experiment measures how many decisions the re-ranking saves over the whole curation, and which re-ranking schedule saves the most.

The curation is simulated as a walk down the list that decides in blocks, as in the Methods of the main text. Starting from the top of the 3D-TM order, every maximal run of consecutive candidates sharing the same label, true picks or false candidates, costs one decision, since a curator confirms or rejects such a run in a single action. A request for a new order costs one further decision. The proposed order is kept when its first run contains at least two true picks; otherwise it is discarded at the cost of one more decision, and the remaining candidates return to the 3D-TM order. An accepted order holds until the next request. Each request is answered only from the picks decided earlier in the same walk, never from labels the curator has not seen yet, with the single or the relative distance in the TomoTwin or in the CryoSiam embeddings. The walk is run on the complete list and in the cytosol region; the third use of the mask, rejecting the candidates outside it in one action before the walk starts, is reported in Section 5.4.4.

Seven re-ranking schedules are compared. The first never re-ranks and provides the baseline. The second re-ranks once, as soon as 10 picks have been confirmed. The remaining five re-rank repeatedly, after every 10, 25, 50, 100 or 250 confirmed picks. Let $D_{t,s}$ denote the number of decisions accumulated at the first completed run that reaches 90% of the true picks of tomogram $t$ under schedule $s$, requests and undoings included; a run that crosses the threshold may overshoot it, so the fraction attained differs slightly between schedules. The percentage saving $\Delta_{t,s}$ of the schedule is

$$\Delta_{t,s} = 100 \left(1 - \frac{D_{t,s}}{D_{t,0}}\right)$$

against the walk $D_{t,0}$ that never re-ranks. Supplementary Figures 21 and 22 show the savings of every tomogram; the savings quoted in the text are their means over the ten tomograms, which Supplementary Table 9 lists beside the mean numbers of decisions (a saving computed from the latter would weight each tomogram by the length of its curation).

##### *5.4.2 Ribosomes, TomoTwin embeddings*

With the single distance, one early re-ranking saves the most (Supplementary Table 9; Supplementary Figure 21, top). On the complete list, a single re-ranking after 10 confirmed picks gives the largest mean saving of the schedules tested, 26.4%, the mean number of decisions falling from 1,729.1 to 1,253.9. The benefit varies between tomograms (from −0.2% to 39.2%), and 9 of the 10 tomograms improve. Frequent re-ranking does not pay: re-ranking after every 10 confirmed picks costs more decisions than it saves (−3.6%), whereas longer intervals, of 25 to 250 confirmed picks, save between 13.7% and 22.1%. A new order must repay the decision spent on requesting it and, when discarded, the decision spent on undoing it, so neither more frequent nor rarer re-ranking is uniformly better.

In the cytosol region, the lists are shorter and need fewer decisions to curate, 1,328 on average. A single re-ranking brings this down to 899, a mean saving of 32.5%, and every tomogram improves. Re-ranking after every 10 confirmed picks is again counterproductive (−3.8%), whereas intervals of 25 to 250 confirmed picks save between 9.7% and 28.9% and improve every tomogram (Supplementary Table 9). Because the mask changes which candidates enter the list and which picks are confirmed along the way, each condition compares the schedules within its own list.

With the relative distance, repeated re-ranking becomes the better schedule (Supplementary Table 9; Supplementary Figure 21, bottom). On the complete list, one re-ranking saves only 6.4%, whereas re-ranking after every 10 confirmed picks, counterproductive with the single distance, saves 31.5%, and the saving peaks at 39.1% at an interval of 50. In the cytosol region the picture is similar: 33.1% for one re-ranking and up to 40.4% for repeated re-ranking (at an interval of 100), with every tomogram improving under every periodic schedule. The two distances thus favor opposite schedules. Most candidates are rejected, so the rejected picks accumulate quickly: the relative distance acquires a large reference set early in the walk and keeps exploiting it as the walk proceeds, whereas the single distance has its reference set after the first 10 confirmed picks and gains little from later requests. One further schedule, re-ranking before every run, was run with the relative distance and is reported in Supplementary Table 9. It is strongly counterproductive, −55.5% on the complete list and −67.1% in the cytosol region, and it bounds the cost of re-ranking too often.

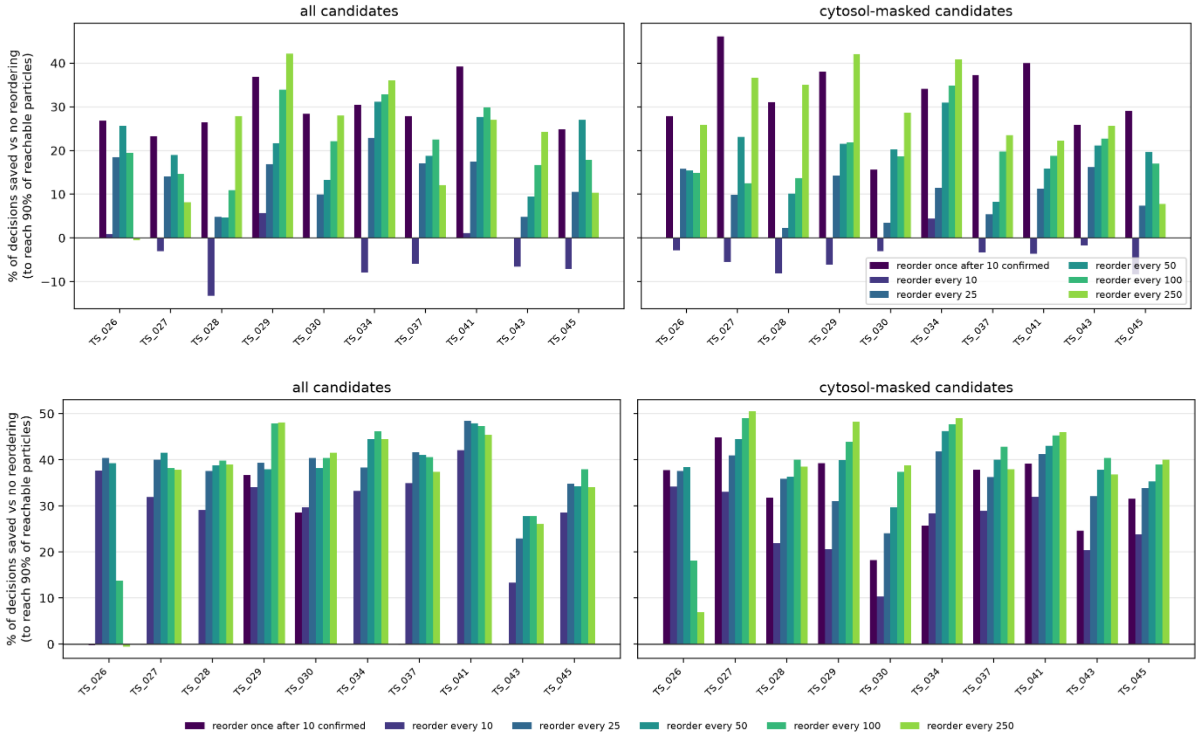

**Supplementary Figure 21.** Decisions saved by re-ranking during the curation (Experiment 2, ribosomes, TomoTwin embeddings). Decisions saved against the walk that never re-ranks, on the complete list (all candidates, left panels) and in the cytosol region (right panels), with one group of bars per tomogram, for the single distance (top) and for the relative distance (bottom). The six colored bars are a single re-ranking after 10 confirmed picks and re-ranking after every 10, 25, 50, 100 or 250 confirmed picks, labeled 'reorder' in the legends. Each bar is the percentage of decisions saved at the first completed run that reaches 90% of the true picks of that list, so the zero line is the walk without re-ranking and a negative bar means more decisions than without it. Block decisions, requests and undoings are all charged.

##### *5.4.3 Ribosomes, CryoSiam embeddings*

With the CryoSiam embeddings the saving is smaller and depends on the tomogram. With the single distance on the complete list (Supplementary Table 9; Supplementary Figure 22, top), one re-ranking gives a mean saving of only 2.0%, and only 4 of the 10 tomograms improve, with values from −49.1% to 30.4%. Re-ranking after every 10 confirmed picks costs more decisions than it saves in every tomogram (−7.9%); the longer intervals of 25 to 250 confirmed picks save between 1.2% and 12.1%. In the cytosol region, the single re-ranking also fails to pay (−2.7%). Re-ranking after every 10 confirmed picks again costs more than it saves (−7.5%), and the best schedule, an interval of 100 confirmed picks, saves 15.7%.

The relative distance narrows the gap: with the rejected picks added, the CryoSiam walks improve at every interval (Supplementary Table 9; Supplementary Figure 22, bottom). On the complete list, the single re-ranking still fails (−3.1%), and so does re-ranking after every 10 confirmed picks (−7.4%), whereas the intervals of 25 to 250 confirmed picks save between 4.1% and 19.4%. In the cytosol region, the same intervals save between 12.2% and 23.0%, every tomogram improving from an interval of 50 on. The relative distance thus raises the best saving of these embeddings in the cytosol region from 15.7% to 23.0%, still below the TomoTwin results.

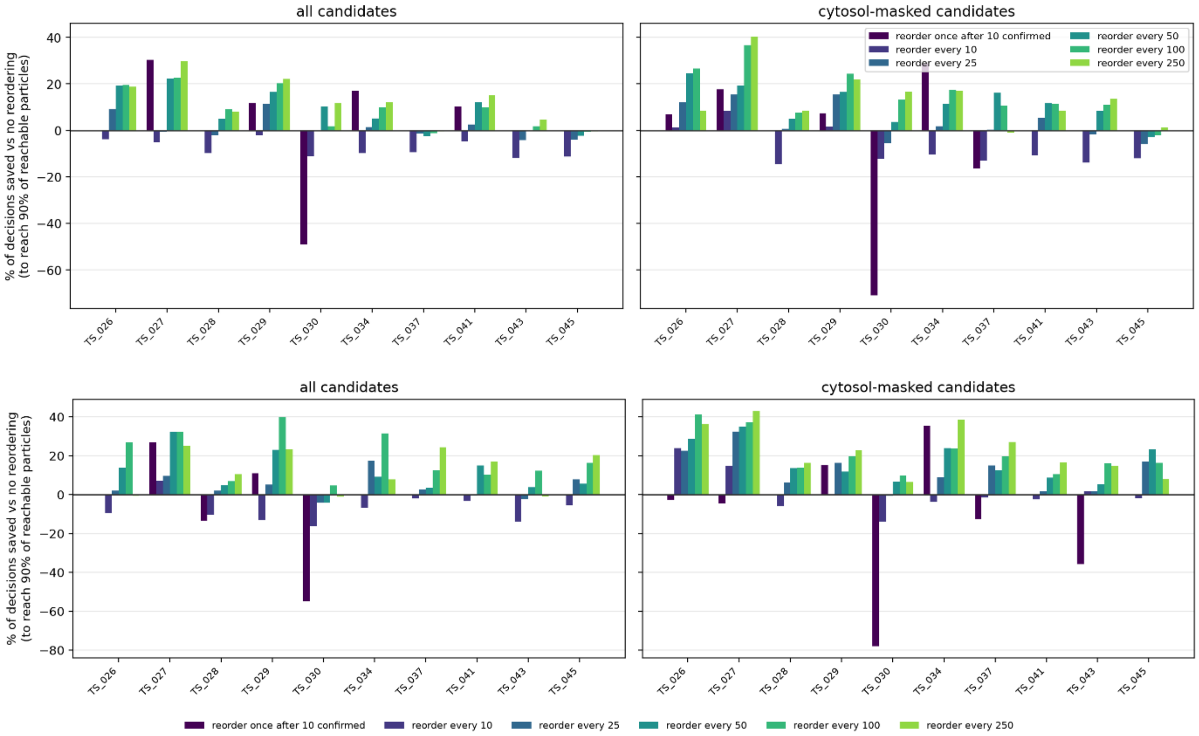

**Supplementary Figure 22.** Decisions saved by re-ranking during the curation (Experiment 2, ribosomes, CryoSiam embeddings). As Supplementary Figure 21, with the 1,024-dimensional CryoSiam embeddings, for the single distance (top) and for the relative distance (bottom).

**Supplementary Table 9.** Experiment 2, ribosomes: mean number of decisions at 90% of the true picks and mean of the per-tomogram savings, over the ten tomograms, for every schedule, distance and embedding model, on the complete list (all candidates) and in the cytosol region. Negative savings mean more decisions than without re-ranking; the intervals count confirmed picks. The last block rejects the region first: every candidate outside the cytosol mask is rejected in one action, charged as one decision, and the rest of the complete list is walked with the relative distance in the TomoTwin embeddings; its savings are measured against the walk over the complete list that never re-ranks, and every tomogram improves under every schedule of that block. Rejecting the region keeps the complete list; in the cytosol region those candidates have already been removed, so the condition coincides with the relative distance above and the cytosol-region columns do not apply (—).

| Re-ranking schedule | All candidates: decisions | Savings (%) | Cytosol region: decisions | Savings (%) |
| --- | --- | --- | --- | --- |
| **TomoTwin embeddings, single distance** | | | | |
| No re-ranking | 1,729.1 | 0.0 | 1,328.4 | 0.0 |
| Once, after ten confirmed | 1,253.9 | 26.4 | 899.8 | 32.5 |
| Every 10 confirmed | 1,809.6 | −3.6 | 1,386.2 | −3.8 |
| Every 25 confirmed | 1,504.6 | 13.7 | 1,216.5 | 9.7 |
| Every 50 confirmed | 1,401.3 | 19.8 | 1,090.3 | 18.6 |
| Every 100 confirmed | 1,352.1 | 22.1 | 1,071.0 | 19.5 |
| Every 250 confirmed | 1,320.6 | 21.5 | 944.1 | 28.9 |
| **TomoTwin embeddings, relative distance** | | | | |
| No re-ranking | 1,729.1 | 0.0 | 1,328.4 | 0.0 |
| Once, after ten confirmed | 1,628.9 | 6.4 | 899.7 | 33.1 |
| Every 10 confirmed | 1,181.7 | 31.5 | 1,003.9 | 25.3 |
| Every 25 confirmed | 1,057.7 | 38.4 | 855.4 | 35.5 |
| Every 50 confirmed | 1,044.7 | 39.1 | 813.3 | 39.1 |
| Every 100 confirmed | 1,037.1 | 38.0 | 777.8 | 40.4 |
| Every 250 confirmed | 1,071.1 | 35.3 | 782.8 | 39.3 |
| Before every run | 2,666.5 | −55.5 | 2,272.8 | −67.1 |

| | | | | |
|---|---|---|---|---|
| **CryoSiam embeddings, single distance** | | | | |
| No re-ranking | 1,729.1 | 0.0 | 1,328.4 | 0.0 |
| Once, after ten confirmed | 1,696.7 | 2.0 | 1,364.8 | −2.7 |
| Every 10 confirmed | 1,871.7 | −7.9 | 1,456.6 | −7.5 |
| Every 25 confirmed | 1,719.5 | 1.2 | 1,297.0 | 3.8 |
| Every 50 confirmed | 1,600.7 | 8.6 | 1,209.7 | 11.4 |
| Every 100 confirmed | 1,582.2 | 9.4 | 1,159.9 | 15.7 |
| Every 250 confirmed | 1,538.2 | 12.1 | 1,169.4 | 13.6 |
| **CryoSiam embeddings, relative distance** | | | | |
| No re-ranking | 1,729.1 | 0.0 | 1,328.4 | 0.0 |
| Once, after ten confirmed | 1,809.7 | −3.1 | 1,405.0 | −8.3 |
| Every 10 confirmed | 1,859.3 | −7.4 | 1,352.7 | 1.2 |
| Every 25 confirmed | 1,659.5 | 4.1 | 1,199.2 | 12.2 |
| Every 50 confirmed | 1,560.7 | 10.7 | 1,122.1 | 17.0 |
| Every 100 confirmed | 1,429.0 | 19.4 | 1,092.9 | 20.9 |
| Every 250 confirmed | 1,499.6 | 12.6 | 1,059.9 | 23.0 |
| **TomoTwin embeddings, relative distance, cytosol region rejected first** | | | | |
| No re-ranking | 1,350.0 | 24.6 | — | — |
| Once, after ten confirmed | 1,024.6 | 41.1 | — | — |
| Every 10 confirmed | 1,346.1 | 24.9 | — | — |
| Every 25 confirmed | 1,178.7 | 34.7 | — | — |
| Every 50 confirmed | 1,045.6 | 42.1 | — | — |
| Every 100 confirmed | 953.4 | 46.7 | — | — |
| Every 250 confirmed | 968.5 | 45.8 | — | — |

##### *5.4.4 Rejecting the region outside the cytosol mask first*

The third use of the cytosol mask reproduces what a PickyMate user does first in practice: clearing the candidates outside the region of interest with the Eraser or Select tools, before examining any candidate one by one. Delineating and clearing the region is of course a significant effort in itself; the simulation charges it as a single action taken before the walk starts, and the candidates rejected in this way serve, from the first request on, as the rejected list that the relative distance needs. Between 1,366 and 9,468 candidates per tomogram are cleared in this way. The clearing alone, with no re-ranking at all, already saves 24.6% of the decisions of the walk over the complete list, since the candidates outside the cytoplasm no longer have to be rejected run by run (Supplementary Table 9). Adding a single re-ranking with the relative distance in the TomoTwin embeddings brings the saving to 41.1%, and repeated re-ranking brings it to 46.7% at an interval of 100 confirmed picks, with every tomogram improving under every schedule. This is the largest saving measured in this experiment, and it is obtained from information that is available before the curation begins.

##### *5.4.5 What the experiment shows*

Re-ranking saves decisions, and how many depends jointly on the distance used (single or relative), on the starting point (whether or not the candidates outside the region of interest have already been rejected), on the re-ranking schedule and on the efficacy of the embedding model. With the TomoTwin embeddings and the single distance, the saving is largest from one early re-ranking, 26.4% on the complete list and 32.5% in the cytosol region; with the relative distance it is largest from repeated re-ranking, 39.1% and 40.4%. With the CryoSiam embeddings, the best schedules save 12.1% and 15.7% with the single distance and 19.4% and 23.0% with the relative distance, and several schedules cost more decisions than they save. Rejecting the region before the walk and re-ranking after every 100 confirmed picks with the relative distance saves more than any other condition tested, 46.7%. Every schedule and every tomogram, including the unfavorable ones, is reported in Supplementary Table 9 and Supplementary Figures 21 and 22.

#### 5.5 Experiment 3: ranking a tomogram from the picks of the tomograms already curated

##### *5.5.1 Design*

A dataset is curated one tomogram after another, and each curated tomogram leaves behind a confirmed list and a rejected list. Because the embeddings are comparable across tomograms (Supplementary Notes 2 and 3), PickyMate can use these lists to rank the candidates of a tomogram that has not been curated yet, before any decision has been taken in it. Experiment 3 measures what the lists are worth for that purpose: the complete candidate list of a target tomogram is ranked from the picks of the other tomograms alone, with nothing taken from the target itself (Extended Data Figure 2c of the main text). Since no reference comes from the target, its list need not be split as in Experiment 1 above; the whole list is ranked and scored, once on the complete list and once in the cytosol region.

The curated tomograms are accumulated one at a time, from 1 to 9, and their picks are pooled: the pooled confirmed picks form the confirmed list used by the single distance, and the pooled rejected picks form the rejected list that the relative distance subtracts in addition. Pooling is by pick, so a tomogram with more picks contributes more, and the pooled lists hold between 612 and 21,230 picks. The order in which the tomograms are added is arbitrary, so the accumulation is repeated over five random orders (folds) in both embedding models, and the results are averaged in two steps: the five values of each target tomogram, one per order, are averaged into one value per target, and the reported figures are the means of these ten per-target values.

Two measures are reported: (1) the AP of the ranked list, as in Experiment 1, and (2) the number of decisions of the walk defined in Experiment 2, in which every maximal run of candidates sharing the same label costs one decision and which stops at the first completed run that reaches 90% of the true picks of the list. The ranking happens once, before the walk begins. The saving is the percentage reduction of the decisions against the walk over the 3D-TM order of the same tomogram, averaged over the ten targets.

##### *5.5.2 Ribosomes, TomoTwin embeddings*

One curated tomogram is enough to improve the AP of the next (Supplementary Table 11; Supplementary Figure 23, top). With the single distance, a single curated tomogram raises the mean AP from 0.553 to 0.755 on the complete list, an improvement of 37%, and from 0.728 to 0.828 in the cytosol region, 14%, with every target improving under both conditions. The relative distance does better from the first tomogram on, 0.777 and 0.842, improvements of 41% and 16%. Accumulating further tomograms separates the two distances: the single distance slowly loses ground (0.731 and 0.810 at 9 curated tomograms), whereas the relative distance keeps improving (0.790 and 0.849 at 9), with every target improving at every number of curated tomograms.

The decisions follow the same pattern (Supplementary Figure 23, bottom). The walk over the 3D-TM order costs 1,729 decisions on the complete list and 1,328 in the cytosol region. Ranking from one curated tomogram saves 38.7% and 39.9% of these decisions with the single distance and 41.8% and 42.2% with the relative distance, which holds its advantage as the pool grows (42.4% from nine curated tomograms).

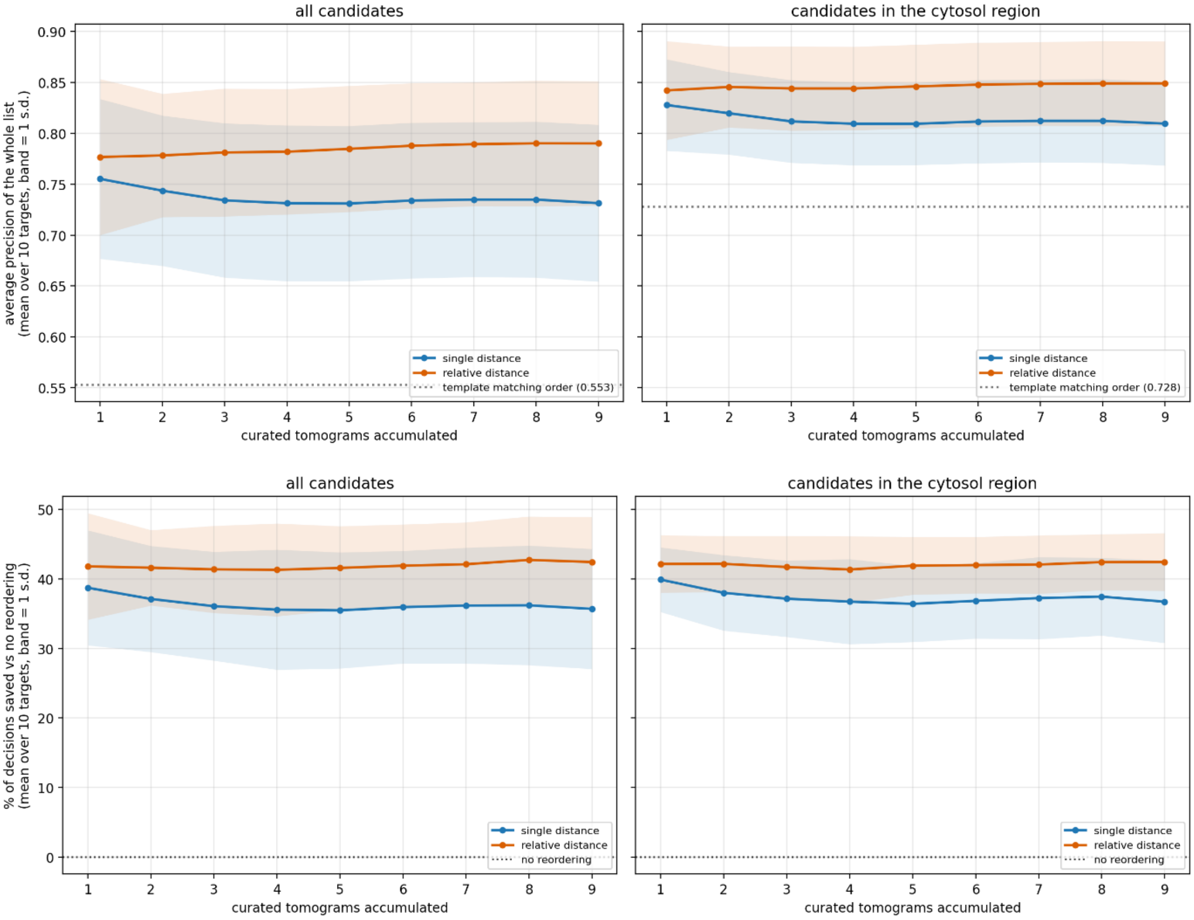

**Supplementary Figure 23.** The picks of one curated tomogram already rank the next one (Experiment 3, ribosomes, TomoTwin embeddings). Top, AP of the complete candidate list of a target tomogram, ranked from the picks of the other tomograms, against the number of curated tomograms pooled, on the complete list (all candidates, left) and in the cytosol region (right); the dotted line is the 3D-TM order of the same lists, labeled 'template matching order' in the legend. Bottom, decisions saved against the walk over the 3D-TM order for the same lists; the walk stops at the first completed run that reaches 90% of the true picks of the list, and the dotted line marks no saving. Blue, the single Mahalanobis distance to the pooled confirmed picks; orange, the relative distance, which also uses the pooled rejected picks. Points are means over the ten targets after averaging the five accumulation orders, and bands are one standard deviation between targets.

The saving also depends on where the walk stops. Supplementary Table 10 gives it for walks that stop once 10 to 100% of the true picks are confirmed (90% above). On the complete list, the relative distance saves most when the walk stops early (64.7% at the 10% level from 9 curated tomograms) and still 36.3% when the whole list is traversed, so the 42.4% reported above is a conservative figure. The single distance can instead cost more decisions than the 3D-TM order when the walk stops early in the cytosol region. A curator who stops before the list is exhausted therefore gains from the relative distance rather than from the single one.

**Supplementary Table 10.** Experiment 3, ribosomes, TomoTwin embeddings: decisions saved when the walk stops once 10 to 100% of the true picks are confirmed. Mean of the per-target percentage savings in decisions against the walk over the 3D-TM order of the same list, over the ten targets and the five accumulation orders, when the walk stops at the first completed run after which 10, 25, 50, 75, 90 or 100% of the true picks of the list are confirmed. The walk over the 3D-TM order costs, at each level, the number of decisions given in the first row of each block. A negative value means that the re-ranked order costs more decisions than the 3D-TM order. The 90% level is the one reported in Supplementary Table 11 and in Supplementary Figure 23.

| Curated tomograms, distance | 10% | 25% | 50% | 75% | 90% | 100% |
| --- | --- | --- | --- | --- | --- | --- |
| **All candidates** | | | | | | |
| 3D-TM order (no re-ranking), decisions | 103 | 254 | 618 | 1,228 | 1,729 | 2,098 |
| 1, single distance | 43.6% | 32.7% | 33.7% | 40.4% | 38.7% | 33.3% |
| 2, single distance | 37.9% | 25.2% | 27.7% | 37.4% | 37.1% | 32.1% |
| 3, single distance | 31.0% | 19.8% | 23.6% | 35.7% | 36.1% | 31.4% |
| 9, single distance | 29.9% | 15.8% | 24.2% | 35.3% | 35.7% | 30.8% |
| 1, relative distance | 56.1% | 46.0% | 42.6% | 45.1% | 41.8% | 35.7% |
| 2, relative distance | 57.6% | 45.1% | 39.6% | 44.2% | 41.6% | 35.7% |
| 3, relative distance | 61.9% | 49.9% | 38.8% | 43.9% | 41.4% | 35.5% |
| 9, relative distance | 64.7% | 55.5% | 43.6% | 45.4% | 42.4% | 36.3% |
| **Cytosol region** | | | | | | |
| 3D-TM order (no re-ranking), decisions | 50 | 150 | 417 | 889 | 1,328 | 1,668 |
| 1, single distance | 2.2% | 5.7% | 21.1% | 37.0% | 39.9% | 33.7% |
| 2, single distance | −6.0% | −6.6% | 13.8% | 33.4% | 38.0% | 32.5% |
| 3, single distance | −19.9% | −14.5% | 8.8% | 31.6% | 37.2% | 31.8% |
| 9, single distance | −18.1% | −19.5% | 8.7% | 31.0% | 36.7% | 31.3% |
| 1, relative distance | 21.0% | 24.7% | 32.1% | 41.6% | 42.2% | 35.1% |
| 2, relative distance | 27.9% | 23.8% | 29.3% | 41.0% | 42.2% | 35.4% |
| 3, relative distance | 27.6% | 27.9% | 27.1% | 40.2% | 41.7% | 35.0% |
| 9, relative distance | 34.0% | 33.1% | 31.3% | 41.5% | 42.4% | 35.6% |

##### *5.5.3 Ribosomes, CryoSiam embeddings*

With the CryoSiam embeddings, only the relative distance transfers between tomograms (Supplementary Table 11; Supplementary Figure 24). The single distance does not: one curated tomogram gives a mean AP of 0.451 on the complete list against a baseline of 0.553, and 0.587 against 0.728 in the cytosol region, improving 3 of the 10 targets in each case, and the walk costs 23.4% and 26.0% more decisions than the 3D-TM order. Accumulating tomograms recovers part of the loss (0.548 and 0.673 at 9 curated tomograms) without reaching the baseline. The relative distance behaves quite differently. From a single curated tomogram it already gives 0.636 and 0.776, above the baseline in most targets, and from 3 curated tomograms on it improves every target, settling at 0.715 and 0.855 at 9. The decisions saved rise accordingly, from 16.9% and 21.0% at one curated tomogram to 37.1% and 44.5% at 9.

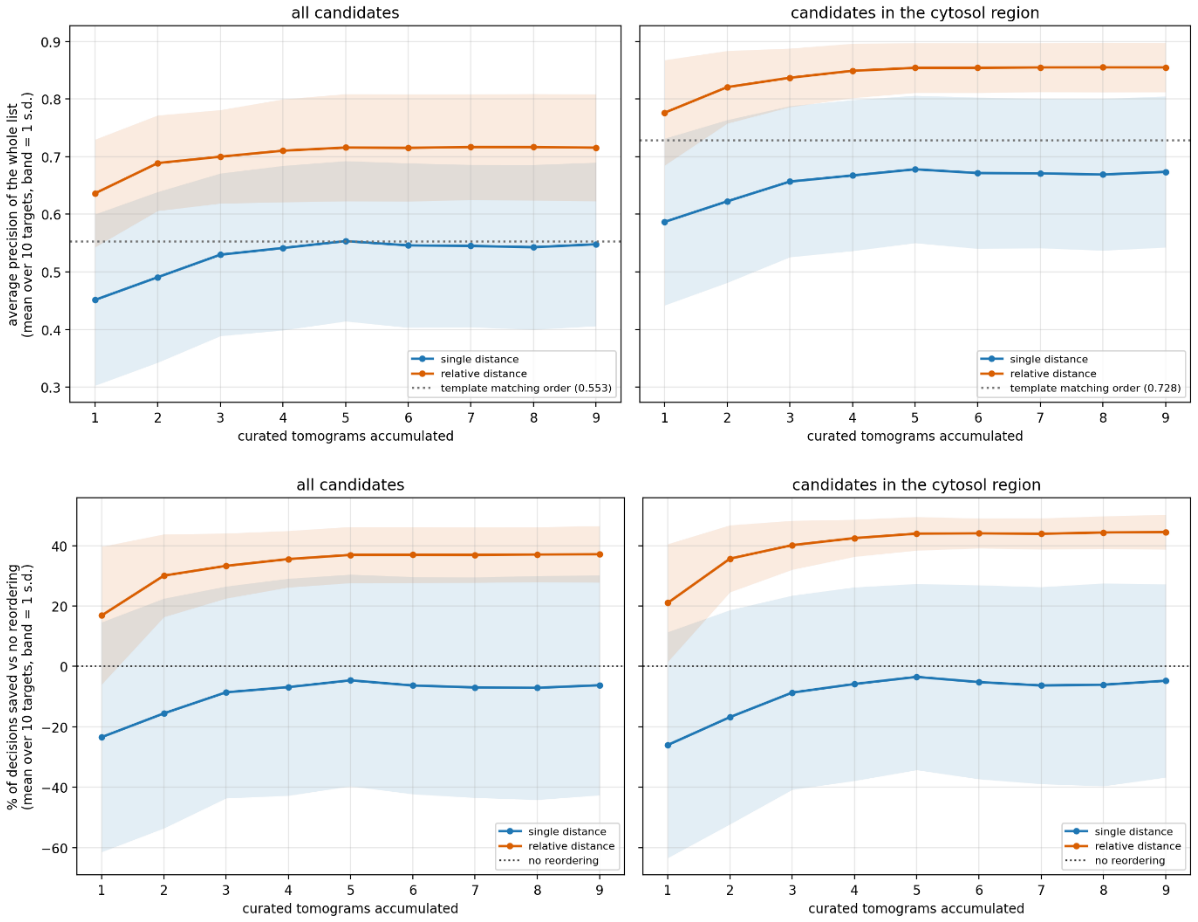

**Supplementary Figure 24.** With the CryoSiam embeddings only the relative distance transfers (Experiment 3, ribosomes). As Supplementary Figure 23, with the CryoSiam embeddings and the same five accumulation orders: AP of the ranked list (top) and decisions saved (bottom). The single distance (blue) stays below the 3D-TM order in the cytosol region at every number of curated tomograms and costs more decisions than it saves, most of all with the smallest pools.

**Supplementary Table 11.** Experiment 3, reuse of curated picks, ribosomes. Mean AP of the ranked list and mean of the per-target percentage reductions in decisions, over the ten targets, after averaging the five accumulation orders in both embedding models. The 3D-TM order gives an AP of 0.553 and 1,729 decisions on the complete list (all candidates), and 0.728 and 1,328 in the cytosol region.

| Curated tomograms, distance | All candidates: AP | Improvement | Decisions saved | Cytosol region: AP | Improvement | Decisions saved |
| --- | --- | --- | --- | --- | --- | --- |
| **TomoTwin embeddings** | | | | | | |
| 1, single distance | 0.755 | +37% | 38.7% | 0.828 | +14% | 39.9% |
| 2, single distance | 0.744 | +35% | 37.1% | 0.820 | +13% | 38.0% |
| 3, single distance | 0.734 | +33% | 36.1% | 0.812 | +12% | 37.2% |
| 9, single distance | 0.731 | +32% | 35.7% | 0.810 | +11% | 36.7% |
| 1, relative distance | 0.777 | +41% | 41.8% | 0.842 | +16% | 42.2% |
| 2, relative distance | 0.778 | +41% | 41.6% | 0.846 | +16% | 42.2% |
| 3, relative distance | 0.781 | +41% | 41.4% | 0.844 | +16% | 41.7% |
| 9, relative distance | 0.790 | +43% | 42.4% | 0.849 | +17% | 42.4% |
| **CryoSiam embeddings** | | | | | | |
| 1, single distance | 0.451 | −18% | −23.4% | 0.587 | −19% | −26.0% |
| 2, single distance | 0.491 | −11% | −15.6% | 0.622 | −15% | −16.8% |
| 3, single distance | 0.530 | −4% | −8.6% | 0.657 | −10% | −8.7% |
| 9, single distance | 0.548 | −1% | −6.2% | 0.673 | −7% | −4.8% |
| 1, relative distance | 0.636 | +15% | 16.9% | 0.776 | +7% | 21.0% |

| | | | | | | |
|---|---|---|---|---|---|---|
| 2, relative distance | 0.689 | +25% | 30.1% | 0.821 | +13% | 35.7% |
| 3, relative distance | 0.700 | +27% | 33.3% | 0.837 | +15% | 40.2% |
| 9, relative distance | 0.715 | +29% | 37.1% | 0.855 | +17% | 44.5% |

##### *5.5.4 What the experiment shows*

Curated picks transfer between tomograms. With the TomoTwin embeddings, one curated tomogram is enough to rank the next one well, which removes the cold start of every tomogram after the first, and the saving in decisions, around 40%, is close to what a tomogram achieves in Experiment 2 when the re-ranking is driven by its own picks. The rejected picks matter more here than within a single tomogram: the relative distance is the better of the two in both embedding models, and it is the only one that transfers at all in the CryoSiam embeddings. Because the references are pooled by pick and the targets differ in size, the accumulation curves describe this dataset rather than a general rule for how many curated tomograms are required.

#### 5.6 Summary

Across the three experiments, the embedding-guided ranking of PickyMate improves the 3D-TM order of the ribosome candidate lists and reduces the number of decisions needed to curate them. Within a single tomogram (Experiment 1), one re-ranking from 10 confirmed picks improves the order of the unvisited candidates in most tomograms, and from about 25 confirmed picks in every tomogram; 50 confirmed picks raise the mean AP from 0.556 to about 0.78 on the complete list, and rejecting the candidates outside the cytosol region in one action before the curation starts gives the best order of all, 0.804, with every tomogram improved. Computing the ranking in the two-dimensional UMAP projection instead of the full embeddings is the more reliable choice while fewer than about 10 picks are confirmed, but caps the gain with the TomoTwin embeddings, 0.602 against 0.785 at 300 confirmed picks, and makes no difference with the CryoSiam embeddings. Over the course of a curation (Experiment 2), re-ranking saves between a quarter and almost half of the decisions; the best schedule depends on the distance, one early re-ranking for the single distance and repeated re-ranking for the relative distance, and rejecting the region first with the relative distance saves 46.7%. Across tomograms (Experiment 3), the picks of one curated tomogram rank the next one about as well as its own picks would, saving around 40% of the decisions, and the relative distance keeps improving as curated tomograms accumulate. The TomoTwin embeddings give the better order in every experiment; the CryoSiam embeddings benefit from the same mechanisms, most clearly from the relative distance and from rejecting the region, but transfer between tomograms only with the relative distance.

### References

Bharat, T.A.M. & Scheres, S.H.W. (2016). Resolving macromolecular structures from electron cryo-tomography data using subtomogram averaging in RELION. Nature Protocols 11, 2054–2065. https://doi.org/10.1038/nprot.2016.124

Burt, A. et al. (2024). An image processing pipeline for electron cryo-tomography in RELION-5. FEBS Open Bio 14, 1788–1804. https://doi.org/10.1002/2211-5463.13873

Chaillet, M.L. et al. (2025). pytom-match-pick: a tophat-transform constraint for automated classification in template matching. Journal of Structural Biology: X 11, 100125. https://doi.org/10.1016/j.yjsbx.2025.100125

Cruz-León, S. et al. (2024). High-confidence 3D template matching for cryo-electron tomography. Nature Communications 15, 3992. https://doi.org/10.1038/s41467-024-47839-8

CryoSiam source code repository. https://github.com/frosinastojanovska/cryosiam (commit ece3d22, 28 January 2026). Documentation and tutorial: https://frosinastojanovska.github.io/cryosiam-docs/tutorial/

de la Rosa-Trevín, J.M. et al. (2013). Xmipp 3.0: an improved software suite for image processing in electron microscopy. Journal of Structural Biology 184, 321–328. https://doi.org/10.1016/j.jsb.2013.09.015

de la Rosa-Trevín, J.M. et al. (2016). Scipion: a software framework toward integration, reproducibility and validation in 3D electron microscopy. Journal of Structural Biology 195, 93–99. https://doi.org/10.1016/j.jsb.2016.04.010

de Teresa-Trueba, I. et al. (2023). Convolutional networks for supervised mining of molecular patterns within cellular context. Nature Methods 20, 284–294. https://doi.org/10.1038/s41592-022-01746-2

EMDB entry EMD-1623. Electron Microscopy Data Bank, https://www.ebi.ac.uk/emdb/EMD-1623 (accessed 2026).

EMDB entry EMD-3228. Electron Microscopy Data Bank, https://www.ebi.ac.uk/emdb/EMD-3228 (accessed 2026).

EMDB entry EMD-43976. Electron Microscopy Data Bank, https://www.ebi.ac.uk/emdb/EMD-43976 (accessed 2026).

Gipson, P. et al. (2010). Direct structural insight into the substrate-shuttling mechanism of yeast fatty acid synthase by electron cryomicroscopy. Proceedings of the National Academy of Sciences USA 107, 9164–9169. https://doi.org/10.1073/pnas.0913547107

Gluc, M., Gemin, O., Purdy, M., Mattei, S. & Jomaa, A. (2024). Ribosomes hibernate on mitochondria during cellular stress. Nature Communications 15, 8751. https://doi.org/10.1038/s41467-024-52911-4

Harastani, M., Patra, G., Kervrann, C. & Eltsov, M. (2025). Template Learning: deep learning with domain randomization for particle picking in cryo-electron tomography. Nature Communications 16, 8833. https://doi.org/10.1038/s41467-025-63895-0

Hrabe, T. et al. (2012). PyTom: a python-based toolbox for localization of macromolecules in cryo-electron tomograms and subtomogram analysis. Journal of Structural Biology 178, 177–188. https://doi.org/10.1016/j.jsb.2011.12.003

Jiang, R. et al. (2025). Towards foundation models for cryo-ET subtomogram analysis. Preprint at arXiv. https://doi.org/10.48550/arXiv.2509.24311

Jiménez de la Morena, J. et al. (2022). ScipionTomo: towards cryo-electron tomography software integration, reproducibility, and validation. Journal of Structural Biology 214, 107872. https://doi.org/10.1016/j.jsb.2022.107872

Kimanius, D. et al. (2024). Data-driven regularization lowers the size barrier of cryo-EM structure determination. Nature Methods 21, 1216–1221. https://doi.org/10.1038/s41592-024-02304-8

McInnes, L., Healy, J. & Melville, J. (2018). UMAP: Uniform Manifold Approximation and Projection for dimension reduction. Preprint at arXiv. https://doi.org/10.48550/arXiv.1802.03426

Peck, A. et al. (2026). Lessons learned from a Kaggle challenge for particle picking in cryo-electron tomography. Nature Methods 23, 1908–1916. https://doi.org/10.1038/s41592-026-03198-4

Pedregosa, F. et al. (2011). Scikit-learn: machine learning in Python. Journal of Machine Learning Research 12, 2825–2830.

Rice, G. et al. (2023). TomoTwin: generalized 3D localization of macromolecules in cryo-electron tomograms with structural data mining. Nature Methods 20, 871–880. https://doi.org/10.1038/s41592-023-01878-z

Rohou, A. & Grigorieff, N. (2015). CTFFIND4: fast and accurate defocus estimation from electron micrographs. Journal of Structural Biology 192, 216–221. https://doi.org/10.1016/j.jsb.2015.08.008

Stojanovska, F. et al. (2025). CryoSiam: self-supervised representation learning for automated analysis of cryo-electron tomograms. Preprint at bioRxiv. https://doi.org/10.1101/2025.11.11.687379

Strelak, D. et al. (2021). Advances in Xmipp for cryo-electron microscopy: from Xmipp to Scipion. Molecules 26, 6224. https://doi.org/10.3390/molecules26206224

Tegunov, D. & Cramer, P. (2019). Real-time cryo-electron microscopy data preprocessing with Warp. Nature Methods 16, 1146–1152. https://doi.org/10.1038/s41592-019-0580-y

Tegunov, D. et al. (2021). Multi-particle cryo-EM refinement with M visualizes ribosome–antibiotic complex at 3.5 Å in cells. Nature Methods 18, 186–193. https://doi.org/10.1038/s41592-020-01054-7

TomoTwin source code repository. https://github.com/MPI-Dortmund/tomotwin-cryoet (commit fda41cf, 26 August 2025).

Zivanov, J. et al. (2018). New tools for automated high-resolution cryo-EM structure determination in RELION-3. eLife 7, e42166. https://doi.org/10.7554/eLife.42166
